# Shark vision reveals how conserved neurons build divergent circuits

**DOI:** 10.64898/2026.12.16.774491

**Authors:** G Kafetzis, M Seifert, D Tommasini, PK Seth, L Moukam, T Yoshimatsu, CAM Yovanovich, L Steel, M Forsthofer, S Knecht, K Shekhar, D Berson, T Baden

## Abstract

How new neural computations arise from deeply conserved cellular building blocks remains a fundamental question in neuroscience. Combining comparative physiology, pharmacology, transcriptomics and connectomics, we examine this question in the retina of catsharks. Despite broadly similar retinal output in dim-light-adapted sharks and mammals, their ON and OFF pathways divide visual information differently. Rather than encoding similar features of opposite polarity, shark OFF pathways encode diverse temporal patterns, whereas ON pathways transmit fast, sensitive but kinetically stereotyped signals across a broad range of spatial scales. These computations are performed by a set of neurons largely shared with mammals, including conventional bipolar cells that receive direct rod input in the absence of cones. However, these neurons are arranged and connected differently in sharks and mammals. An ancient rod bipolar pathway occupies a distinct layer between the ON and OFF territories, reorganising the retinal architecture. This pathway dominates signalling in both channels while apparently suppressing the contributions of parallel pathways. Thus, new neural computations can arise by rearranging, reconnecting and reweighting a deeply conserved repertoire of neurons.

## Introduction

Neural circuits have diversified enormously over evolutionary time (*1*), yet many of the neuronal cell types from which they are built are remarkably conserved (*2--8*). But does knowing what a neuron is also tell us what it does?

The vertebrate retina is particularly well suited to this question (*9--12*). Visual input can be controlled precisely, retinal output measured directly, and the underlying circuitry is exceptionally well understood, particularly in mammals (*4, 13--18*). Its fundamental architecture and many of its neuronal populations date back more than half a billion years (*4, 7, 19, 20*). Even rods (PR0) and cones (PR1-n) (*21, 22*), and plausibly also key elements of their immediate downstream circuitry (*19, 23, 24*), may predate the emergence of paired vertebrate eyes (*19, 25*). Yet across vertebrates, this shared neuronal repertoire supports markedly different ways of processing visual information (*9, 10, 26--28*).

A useful approach is to compare animals that face similar sensory demands but are only distantly related. Sharks belong to the cartilaginous fishes, which diverged from the lineage leading to bony vertebrates more than 400 million years ago (*29, 30*). Many sharks, including catsharks (*31, 32*), are adapted to visual environments with limited light availability (*33, 34*), much like predominantly nocturnal mammals such as mice (*35*). However, catsharks appear to have lost the cones present in their ancestors (*36*), eliminating the principal sensory input to much of the cone-driven circuitry familiar from mammalian retinas.

Here, we combine large-scale retinal output recordings from two catshark species with comparative physiology across vertebrates, pharmacology, single-cell transcriptomics and synaptic-resolution connectomics. We find that shark retinal output broadly resembles that of nocturnal mammals, yet the division of visual information between its ON and OFF pathways differs markedly from that in mammals. Despite these functional differences and the apparent loss of cones, catsharks retain much of the neuronal hardware familiar from mammals. However, the neurons differ considerably in where their processes terminate, how they connect and how much they contribute to retinal output. These differences are particularly striking within an otherwise deeply conserved rod bipolar pathway, which dominates shark retinal signalling. Together, our findings demonstrate that evolutionary processes can fundamentally change what a neural circuit computes without fundamentally changing the identities of the neurons that build it.

## Results

We recorded retinal output in the small-spotted catshark (*Scyliorhinus canicula*) using high-density multielectrode arrays (MEAs; 64 × 64 electrodes; 42 µm pitch; Fig. 1A--E, Methods). In an example recording, responses to full-field light flashes immediately revealed three striking features of shark retinal signalling (Fig. 1D,E, Supplementary Movie M1). First, spiking was sparse during visual stimulation and virtually absent between stimulus blocks. Second, responses segregated unusually strongly into ON and OFF populations signalling light increments and decrements, respectively. Third, the two populations exhibited a pronounced asymmetry: ON responses were brief and stereotyped, whereas OFF responses were generally slower and markedly more diverse in their kinetics.

**Figure 1.**
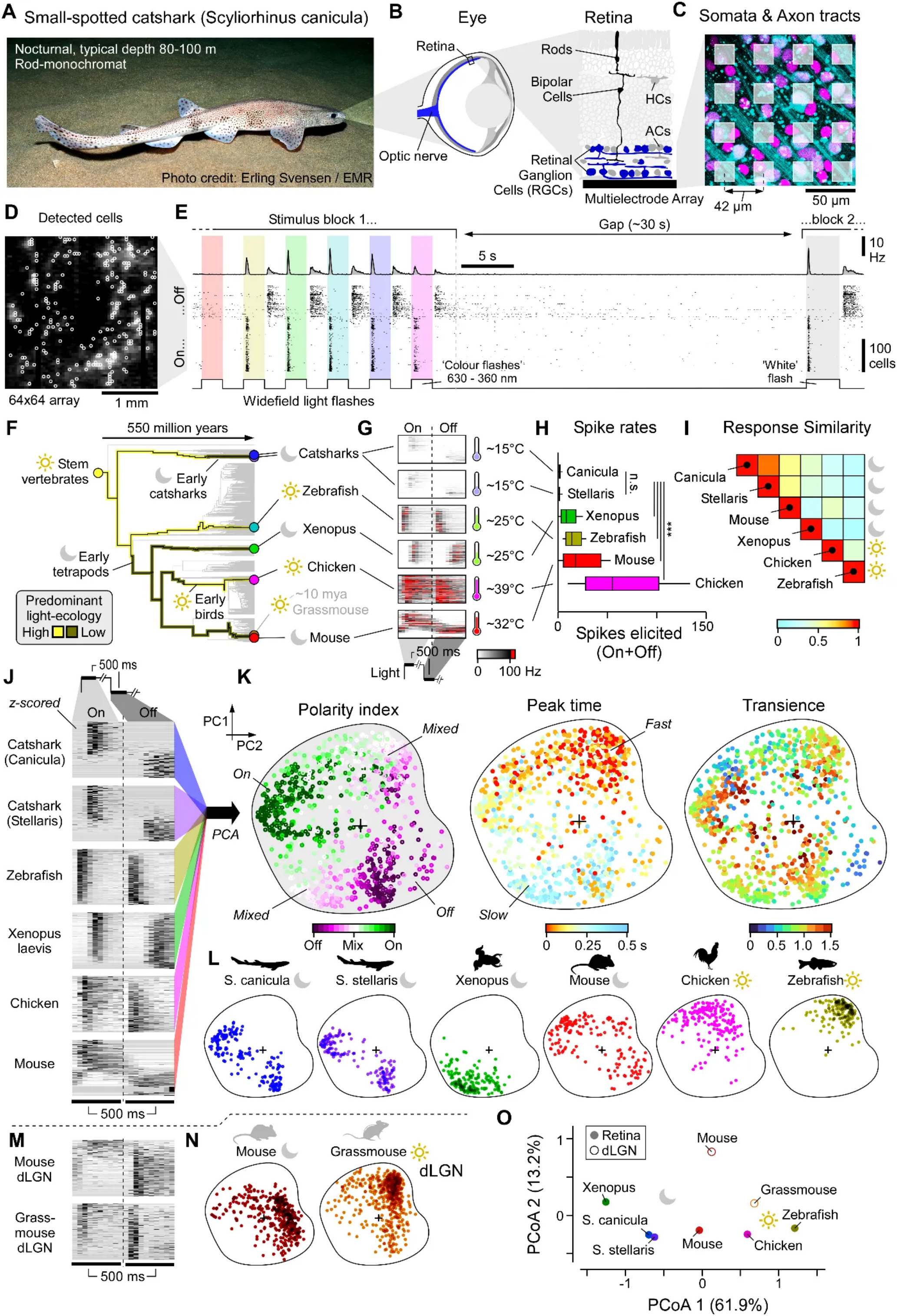
Shark retinal response organisation resembles that of nocturnal mammals. **A**, Small-spotted catshark (*Scyliorhinus canicula*; photograph: Erling Svensen / EMR). **B**, Eye, retinal circuitry and multielectrode array (MEA) recording configuration. HCs, horizontal cells; ACs, amacrine cells. **C**, Confocal image of the ganglion-cell layer labelled for DAPI (magenta) and calretinin (cyan), overlaid with a schematic electrode grid. **D**, Mean activity and detected units in an example recording. **E**, Responses to full-field wavelength steps, a ∼30 s unstimulated interval and white-light flash; population firing rate (top) and polarity-sorted cells (bottom; Supplementary Movie M1). **F**, Phylogeny and predominant light ecologies. **G**, Polarity-sorted luminance-step responses (absolute firing rates); recording temperatures indicated. Mouse data from Ref. (*16*). **H**, Combined spike counts in the first 500 ms after light onset and offset. **I**, Response similarity from energy distances between normalised response profiles (Methods). **J**, Z-normalised responses from (G). **K**, Common principal component analysis (PCA; PC1: 24.39%, PC2: 20.05%); cells coloured by polarity, peak time or transience. **L**, Species-specific distributions in the same PCA space. G--L: 174 cells/species; mouse balanced across 47 functional RGC types. **M**, Nocturnal laboratory mouse (*Mus*; n = 416) and diurnal grass mouse (*Rhabdomys*; n = 611) dorsal lateral geniculate nucleus (dLGN) responses from Ref. (*26*), processed as in (J). **N**, dLGN responses projected into the retinal PCA without refitting. **O**, Principal coordinate analysis (PCoA) of energy distances among six retinal (filled circles) and two dLGN populations (open circles); variance explained: 61.9% and 13.2%. Statistics, Table T1; recording/stimulus conditions, Table T2. Animal silhouettes: PhyloPic (https://www.phylopic.org), Creative Commons licences.

To place these features in an evolutionary context, we extended our recordings to a second catshark species, the nursehound (*Scyliorhinus stellaris*, Fig. S1A), and established a comparative dataset across jawed vertebrate evolution. This comprised MEA recordings from both catsharks, zebrafish, *Xenopus* and chicken, complemented by published recordings from mouse (*16*). These six species represent major vertebrate lineages and a broad range of adaptations to different light environments (*37*) (Fig. 1F, Supplementary Table T2). Importantly, given the necessarily limited taxonomic sampling and differences in experimental conditions, these comparisons are intended to place shark retinal function in a broader evolutionary context rather than to establish the relative contributions of ecology and phylogeny to its evolution.

Retinal responses differed across species in spike counts and temporal structure (Fig. 1G), with exceptionally low activity in both catsharks (Fig. 1H). These differences broadly followed recording temperature (Methods), suggesting a substantial contribution from temperature-dependent physiology. Beyond absolute firing rates, pairwise comparisons of response profiles (Methods) revealed that the two catsharks were most similar to one another. Among the remaining species, catshark responses most closely resembled those of mouse, followed by *Xenopus*, chicken and zebrafish (Fig. 1I, Methods).

To identify the response features underlying these relationships, we performed a common principal component analysis (PCA) on the z-normalised responses of individual cells during the first 500 ms following light onset and offset (Fig. 1J). In the resulting two-dimensional projection (44.4% of total response variance; see also Fig. S1B), cell positions reflected response polarity, timing and transience (Fig. 1K, Methods).

Both catsharks exhibited strongly separated ON and OFF populations, an organisation also apparent, although less pronounced, in mouse (Fig. 1L, Fig. S1C,D). In contrast, zebrafish, chicken and Xenopus showed more continuous distributions, including many mixed ON--OFF responses; Xenopus was thus a notable exception to the strong polarity segregation observed in the other low-light-adapted species. Differences also extended to the relative prevalence of fast, slow, transient and sustained responses.

The resemblance between catshark and mouse retinal output might reflect their shared low-light ecology. To explore this possibility, we turned to published recordings from the retinorecipient dorsal lateral geniculate nucleus (dLGN) of nocturnal laboratory mice and diurnal grass mice (*Rhabdomys*; Fig. 1M) (*26*). Projecting these responses onto the retinal principal components recapitulated the reported shift towards faster, more mixed ON--OFF responses in diurnal grass mice compared with nocturnal laboratory mice (Fig. 1N).

We visualised relationships among all eight populations by principal coordinate analysis (PCoA) of pairwise energy distances in the full response space (Fig. 1O). The dominant coordinate (61.9%) broadly aligned with light ecology, while the second coordinate (13.2%) mainly distinguished mouse dLGN responses from retinal responses. Grass mouse dLGN responses more closely resembled retinal responses in chicken and zebrafish, whereas laboratory mouse dLGN responses more closely resembled those in both catsharks and *Xenopus* (Fig. 1O, Table T1). Across the six retinal datasets, grouping species by their predominant light ecology maximised the separation in response similarity among all 15 possible groupings of equivalent size (Table T1). Excluding the dLGN datasets yielded a near-identical first coordinate, while the second coordinate primarily distinguished *Xenopus* and zebrafish from the remaining species.

Together, these comparisons suggest similarities in visual response organisation between distantly related vertebrates facing similar sensory demands. However, similarity at the population level need not imply equivalent computations or underlying circuitry. We therefore examined in greater detail the cellular and functional organisation of shark retinal output.

### Shark ON and OFF pathways are electrically distinct

We first considered which cells in the shark retina we might be recording from with our MEA (Fig. 2A,B). Although neuronal densities in the ganglion-cell layer (GCL) were broadly comparable to mouse (*38, 39*), the layer was traversed by prominent axon bundles (*40*) (Fig. 1C, Fig. 2C). In addition, optic nerve backfills and RBPMS immunolabelling confirmed that many retinal ganglion cells (RGCs) were interstitial or fully displaced across the inner plexiform layer (IPL), as described in other sharks (*40, 41*). Based on RBPMS immunolabelling, approximately half of interstitial somata and ∼5% of lower INL somata belonged to RGCs, with the remainder presumably comprising amacrine cells (Fig. 2B,C). Given that spikes from individual RGCs were routinely detected across multiple neighbouring electrodes, and that RGC axons converge into the nerve fibre layer, the MEA likely sampled RGCs across all three somatic layers, and potentially amacrine cells, although many displaced ACs appear to be presumably non-spiking starburst cells (see below). Given our focus on upstream circuitry, we analysed all spiking units collectively.

**Figure 2.**
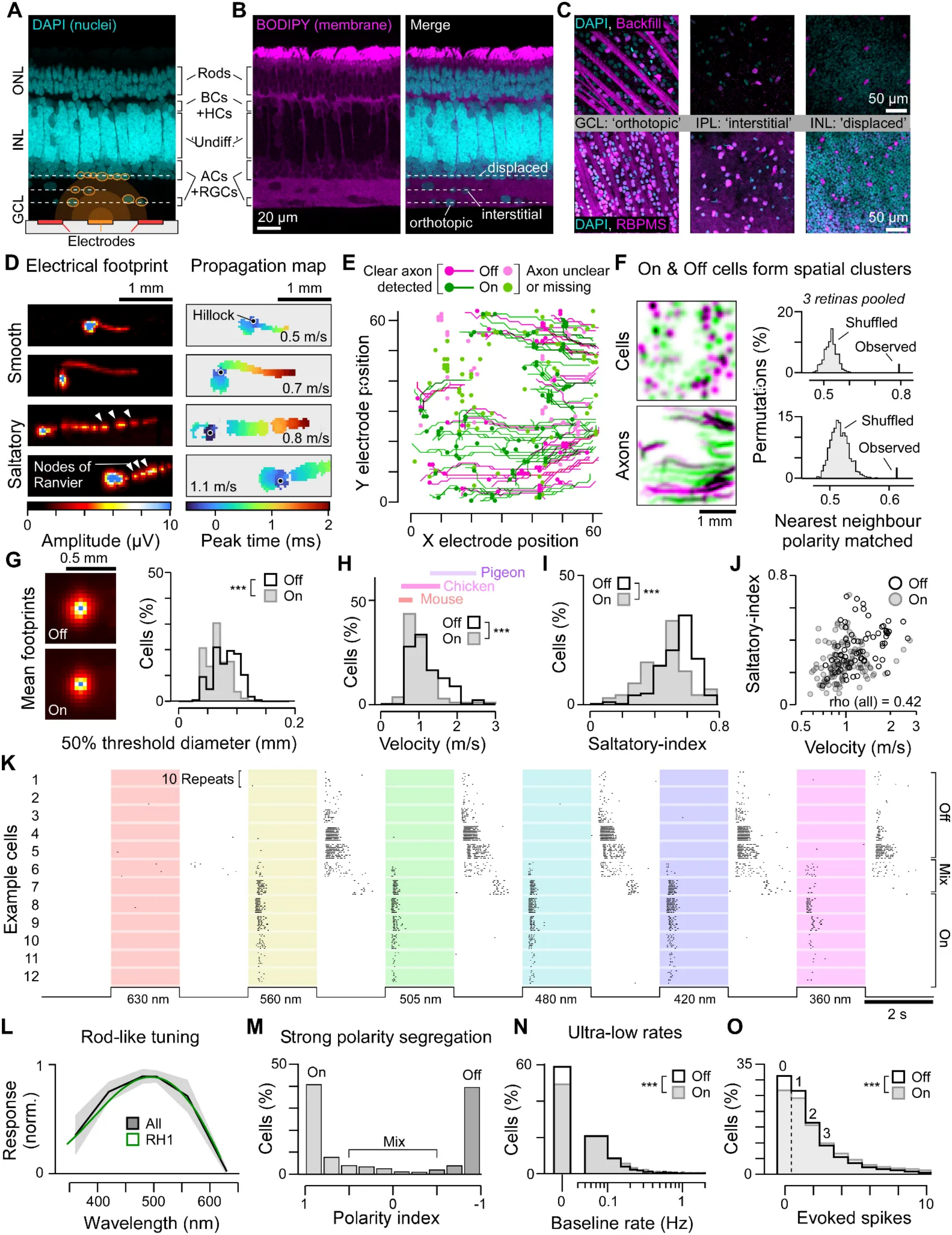
Shark retinal output is sparse and electrically segregated by polarity. **A**, DAPI-labelled *S. canicula* retinal cross-section and MEA configuration. ONL, outer nuclear layer; INL, inner nuclear layer; IPL, inner plexiform layer; GCL, ganglion-cell layer; BCs, bipolar cells; HCs, horizontal cells; ACs, amacrine cells; RGCs, retinal ganglion cells; Undiff., undifferentiated neurons. **B**, Cross-section labelled with BODIPY (membranes, magenta) and DAPI (nuclei, cyan). **C**, Flatmounts at GCL (orthotopic), IPL (interstitial) and INL (displaced) levels; optic nerve backfill (top) or RBPMS immunolabelling (bottom) in magenta, DAPI in cyan. Only RBPMS and DAPI channels are shown for the double-immunolabelled preparation. Incomplete backfilling may bias relative abundances. **D**, Spike-triggered electrical footprints and propagation maps with estimated conduction velocities; separated amplitude peaks suggest saltatory conduction. **E**, Unit positions and axonal trajectories, coloured by polarity and axon detection. **F**, ON/OFF footprint (top) and axonal (bottom) distributions and polarity matching of nearest electrical peaks or overlapping trajectories, respectively, against shuffled controls (three retinas pooled, Methods). **G**, Mean peak-aligned electrical footprints and 50%-threshold diameters (electrical footprint analyses: 681 units, three *S. canicula* retinas). **H**, Conduction velocities (155 ON, 105 OFF axons) and published pigeon, chicken and mouse values (*43*). **I**, Spatial amplitude modulation (saltatory index; Methods). **J**, Modulation versus conduction velocity. **K**, Rasters of 12 example cells (10 repeats, six wavelengths). **L**, Mean normalised spectral sensitivity versus predicted, log-transformed Rh1 sensitivity (*142, 143*) (λ_max_ = 496 nm). **M**, Polarity indices. **N**, Baseline firing rates. **O**, Mean spike counts within 500 ms of preferred light transition. Grey, ON; black, OFF (histograms). Statistics, Table T1.

We began by reconstructing spike-triggered electrical footprints of the recorded units across the array (*42*). These revealed localised regions of strong activity and extended axonal trajectories with propagating signals (Fig. 2D). Both axonal trajectories (Fig. 2E) and localised electrical footprints (Fig. 2F) exhibited spatial clustering by response polarity at the scale of neighbouring electrodes (42 µm pitch). In *S. stellaris*, ON and OFF signals appeared even more strongly segregated (Fig. S2A). In both species, OFF electrical footprints were also broader on average than ON footprints (Fig. 2G; Fig. S2B). As we show later, ON and OFF RGCs also occupy systematically different positions relative to the recording electrodes (cf. Fig. 7), which may account for these differences.

ON and OFF axons also differed in their conduction properties. Consistent with the presence of myelinated axons in shark retinas (*40*), many axons exhibited spatially separated amplitude peaks suggestive of saltatory conduction (Fig. 2D), as also observed in birds (*43, 44*). Among cells with clearly identifiable axonal trajectories, conduction velocities were higher in OFF than ON cells (Fig. 2H, Table T1). While both ON and OFF axons exhibited continuous and saltatory-like propagation, spatial amplitude modulation was stronger in OFF axons (Fig. 2I) and positively correlated with conduction velocity (Fig. 2J). Notably, conduction was faster than reported for mouse and approached that of chicken, despite catsharks typically having body temperatures more than 20 °C below those of birds.

### Shark retinal output is exceptionally sparse but reliable

Having established that ON and OFF pathways differ in their electrical organisation, we examined the visual signals they transmit. Across 2,453 units passing our inclusion criteria (Methods) from 31 recordings in *S. canicula* (Fig. S2C), successive flashes of six wavelengths elicited remarkably sparse but distinct patterns of spiking activity (Fig. 2K). A corresponding dataset from *S. stellaris* (906 units, 10 recordings) revealed broadly similar response patterns (Fig. S2D). In *S. canicula*, temporal variation accounted for approximately 15 times more response variance than spectral variation (Methods), and spectral sensitivity closely matched the rod photopigment Rh1 (λmax = 496 nm) (*45*) (Fig. 2L), consistent with rod monochromacy (*36, 46*). We therefore focused subsequent analyses on rod-aligned cyan (480 nm) or achromatic stimuli (Methods). Responses segregated overwhelmingly into ON and OFF populations, with few mixed ON--OFF cells in either catshark species (Fig. 2M, Fig. S3E). Where mixed responses occurred, they typically combined a fast ON response with a slow OFF component. Subsequent analyses therefore focused on ON and OFF cells.

More than half of all classified units fired no spikes during a 20-second baseline observation period (Methods), with an average spontaneous rate of just one spike per cell every eight seconds (Fig. 2N). Light transitions nevertheless elicited clear responses, with more than two-thirds of cells averaging fewer than three spikes per transition (Fig. 2O). Despite this sparseness, responses were highly reliable across repetitions, particularly among ON cells (Fig. S2E). Combining even small populations substantially improved stimulus detection, approaching ceiling performance (>99.9%) with approximately 5 cells (Fig. S2F).

However, the responses were not particularly precise in time. Median first-spike jitter was ∼8 and 13 ms for ON and OFF cells, respectively (Fig. S2G), and even after pooling responses across cells (Fig. S2H), estimates of stimulus timing did not approach the 1--2 ms temporal precision reported in some other vertebrates (*47-- 50*).

### Catshark ON and OFF pathways serve distinct visual functions

Despite their strong segregation by polarity, shark ON and OFF signals appeared far from symmetrical. In mammals, particularly primates, many ON and OFF pathways occur as functionally paired populations that encode similar visual features with opposite polarity (*51, 52*). This parallel organisation is central to theories of efficient visual coding (*53--56*). We therefore asked whether shark ON and OFF pathways encode similar features or serve different computational roles.

We presented an achromatic compound stimulus (*13*) combining luminance steps with sinusoidal modulations of increasing temporal frequency and contrast to both *S. canicula* (Fig. 3A--J) and *S. stellaris (*correspondingly, Fig. S3A--J). In response to luminance steps (Fig. 3B), ON cells in both species typically produced a single rapid transient, whereas OFF responses were more diverse, often combining fast and slow components. Although both pathways responded with considerable delay, ON cells exhibited shorter and more consistent latencies (Fig. 3E,F), higher signal-to-noise ratios (Fig. 3G), and lower temporal dimensionality than OFF cells (Fig. 3H). ON cells also followed higher temporal frequencies (Fig. 3C,I, Fig. S3K). ON signalling was therefore relatively fast and stereotyped, while the OFF pathway carried a wider range of response kinetics.

**Figure 3.**
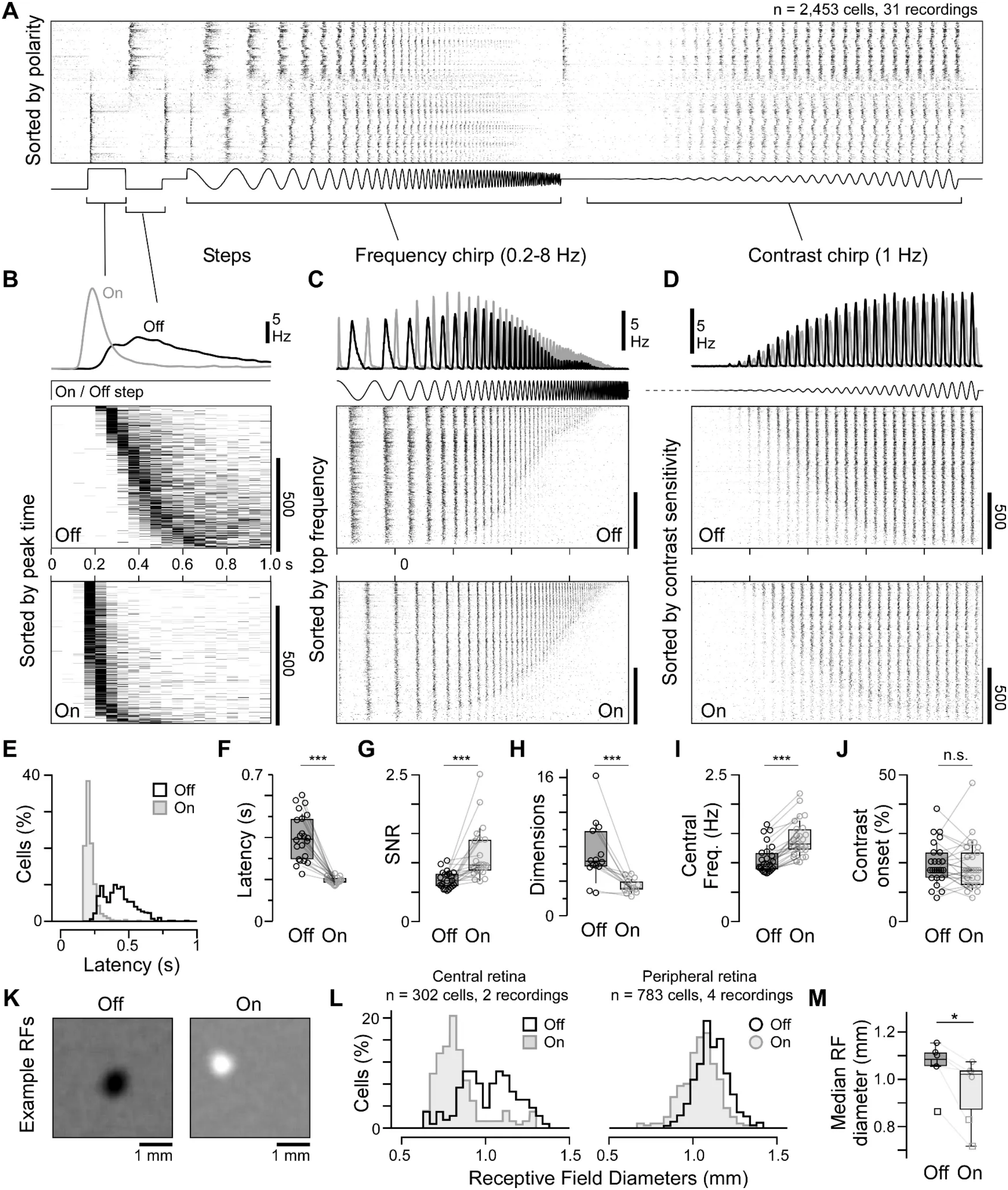
Asymmetric processing of space, time and contrast across ON and OFF pathways. **A**, Polarity-sorted *S. canicula* responses to luminance steps, frequency (0.2--8 Hz) and contrast (1 Hz) chirps. **B--D**, Corresponding ON/OFF population means and heatmaps, sorted by latency (T20; B), highest reliably followed frequency (C) or contrast recruitment threshold (D; Methods). **E**, Latency (T20) distributions. **F--J**, Paired recording-level comparisons of latency, temporal signal-to-noise ratio, effective temporal dimensionality, central response frequency and contrast recruitment threshold, respectively. **K**,**L**, Example receptive fields and diameter distributions in central and peripheral retina. Central retina: 302 cells (164 ON, 138 OFF; two recordings); peripheral retina: 783 cells (252 ON, 531 OFF; four recordings). **M**, Paired recording-level median receptive-field diameters. Grey, ON; black, OFF. Statistics, Table T1.

ON and OFF cells nevertheless responded over broadly similar contrast ranges when responses were normalised to their maxima (Fig. 3D,J, Fig. S3L), although ON cells were recruited at somewhat lower contrasts in *S. stellaris* (Fig. S3J). Relative to baseline, however, ON responses were detectable at substantially lower contrasts than OFF responses (Table T1), consistent with their higher signal-to-noise ratios. Increasing contrast also shortened ON responses but prolonged OFF responses (Fig. S3M,N), suggesting stronger drive through a common ON pathway but recruitment of additional circuit components in the OFF pathway, as explored below.

We next asked whether the pronounced temporal differences between ON and OFF pathways extended to their spatial organisation. Receptive-field measurements in *S. canicula* (Methods) revealed a contrasting pattern (Fig. 3K,L). OFF cells generally had larger receptive fields (Fig. 3M), whereas ON cells accounted for nearly all of the smallest fields. The difference in size was most apparent in central retina, with considerable overlap in the periphery. Receptive fields were large overall, with centre diameters of approximately a millimetre, consistent with anatomical descriptions of extensive dendritic arbours in shark RGCs (*57, 58*).

Shark ON pathways thus carry fast, stereotyped, and reliable signals including at relatively fine spatial scales. Conversely, OFF pathways carry kinetically diverse signals over generally larger areas of visual space. While the separation of retinal signals into ON and OFF pathways resembles that in mammals (Fig. 1), the two pathways therefore carry quite different aspects of visual information (Fig. 3, Fig. S3).

### Inhibition has limited influence on basic retinal signalling

In vertebrate retinas, inhibitory interactions are major contributors to response diversity, shaping firing rates, kinetics and selectivity (*15, 28, 59--61*). To what extent does inhibition account for the differences between ON and OFF signalling? We focused on *S. canicula* and blocked the major GABAergic and glycinergic receptors using TPMPA, gabazine and strychnine (Methods) (*62*), and repeated the full-field colour-step and chirp stimuli (Fig. 4A--D). Remarkably, the characteristic ON and OFF response patterns remained largely intact (Fig. S4A).

**Figure 4.**
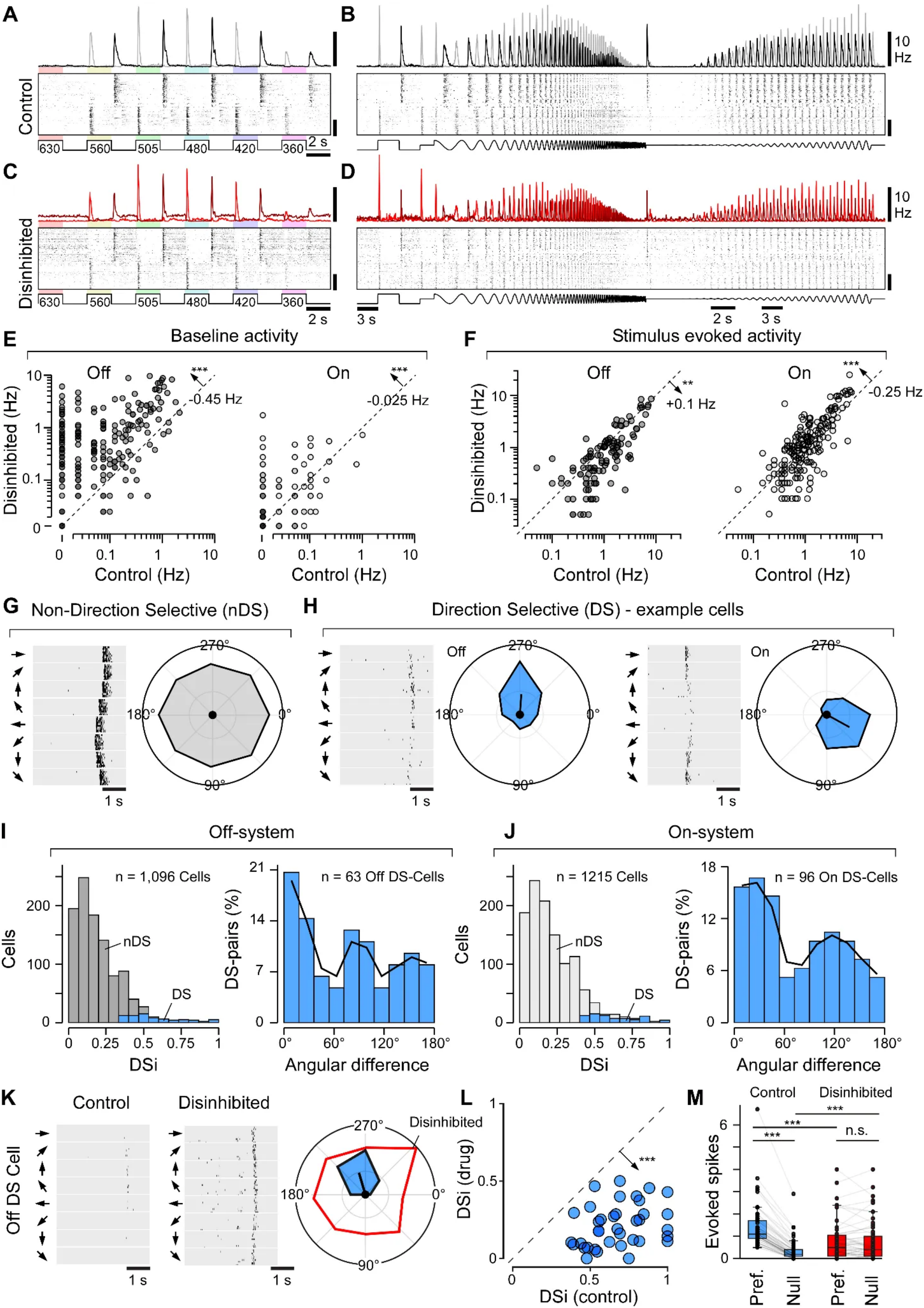
Inhibition selectively regulates shark retinal activity and direction selectivity. **A--D**, Population firing rates and heatmaps for wavelength steps (A,C) and chirps (B,D), before (A,B) and after GABAergic and glycinergic blockade (C,D). **E**,**F**, Paired baseline (E) and stimulus-evoked (F) firing rates; dashed lines, equality. Differences are control minus drug. **G**,**H**, Rasters and polar plots of non-direction-selective (G) and direction-selective OFF/ON cells (H) for squares moving in eight directions. **I**,**J**, OFF (I) and ON (J) direction-selectivity indices (DSIs; selective cells in blue) and pairwise angular differences between preferred directions (Methods, Table T1). **K**, Example OFF direction-selective cell before and after blockade. **L**,**M**, Paired DSIs (L; preferred and null directions re-estimated in each condition; cells meeting the response-peak criterion in both conditions) and spike counts in control-defined preferred and null directions (M; cells classified as direction-selective in control). Points, cells; connecting lines, matched measurements. Statistics, Table T1.

Across cells matched before and after drug application, effects were statistically significant but generally small (Fig. 4E,F). Spontaneous OFF firing increased most strongly, whereas ON cells remained almost completely silent (Fig. 4E). ON responses increased slightly while OFF response latencies shortened modestly (Fig. S4B). Unexpectedly, however, visually evoked OFF activity decreased rather than increased. Inhibition therefore contributes relatively little to the basic ON and OFF response patterns, and the near silence of ON cells between stimuli also appears largely independent of inhibition.

### Direction-selective signalling depends on inhibition

Although inhibitory blockade had little influence on basic ON and OFF responses, full-field stimuli cannot reveal more specialised visual computations (*63*). A case in point is direction selectivity (*64, 65*), which in mammals depends on spatially asymmetric inhibitory circuits to distinguish different directions of visual motion (*66, 67*). We therefore asked whether shark direction selectivity similarly depends on inhibition.

Moving squares presented in eight directions revealed strongly tuned responses in subsets of both ON and OFF RGCs (∼6--7% of each population; Table T1), with little activity in the non-preferred direction (Fig. 4G,H). Although individual retinas contained too few tuned cells to resolve distinct directional populations, the angular separations between their preferred directions revealed a clear organisation (Fig. 4I,J). ON cells exhibited separations consistent with three directional groups spaced approximately 120° apart, whereas OFF cells suggested four groups separated by approximately 90°. This resembles the mammalian arrangement of three ON and four ON--OFF direction-selective populations (*68, 69*). In sharks, however, the four-direction system appears to be carried by purely OFF cells.

Next, blocking inhibition strongly disrupted direction selectivity (Fig. 4K--M). Direction-selectivity indices decreased substantially in matched cells (Fig. 4L). Firing increased in the previously suppressed null direction, and preferred-direction responses also changed, such that firing no longer differed significantly between the two directions (Fig. 4M, Table T1).

Thus, despite its limited influence on basic ON and OFF responses, inhibition is essential for direction-selective signalling, acting at least in part through suppression of responses to motion in the null direction, much as in mammals. The three- and four-direction systems may thus have been retained, but in the latter case the signals appear to travel to the brain through a different output pathway.

### A common AP4-sensitive pathway dominates ON and fast OFF signalling

The pronounced differences between shark ON and OFF pathways raised the question of how independently their signals are generated. In vertebrate retinas, bipolar cells (BCs) establish much of the initial separation of photoreceptor signals into ON and OFF channels (*70*). Mammalian OFF BCs use ionotropic glutamate receptors to preserve the sign of photoreceptor signals (*71, 72*), whereas ON BCs invert it mainly through group III metabotropic glutamate receptors (mGluRs) (*73, 74*). We therefore applied the group III mGluR agonist AP4 (*75*) to examine the contribution of metabotropic signalling to shark retinal output.

As expected from mammals (*76*), AP4 almost completely abolished ON responses to full-field stimuli and unmasked weak OFF responses in a subset of previously ON-dominated cells (Fig. 5A--D). AP4 also strongly suppressed OFF signalling, eliminating much of its fast component and leaving weaker, delayed responses (Fig. 5C,D, Fig. S5B). The remaining responses also showed reduced sensitivity to higher temporal frequencies (Fig. S5C). Across the population, visually evoked spike counts fell sharply, and many previously responsive cells became effectively silent (Fig. 5E,F). Baseline firing also decreased in both pathways (Fig. S5A). Thus, despite their distinct functional properties, both ON signalling and much of the fast OFF output depend on an AP4-sensitive pathway. The same pathway also appears to underpin sensitivity to low contrasts (Fig. 5G, Fig. S5E--G). With ON responses largely abolished, the remaining or newly unmasked OFF responses required substantially higher contrasts for recruitment. Thus, AP4-sensitive signalling is important for detecting weak contrasts in both channels, consistent with the differential sensitivity of rod pathways in mammals (*77*). The complementary effects of inhibitory blockade and AP4 were further apparent in peak-aligned responses, whose residual components together broadly reproduced the temporal structure, though not the full amplitude, of the original responses (Fig. 5H--J, Fig. S5D).

**Figure 5.**
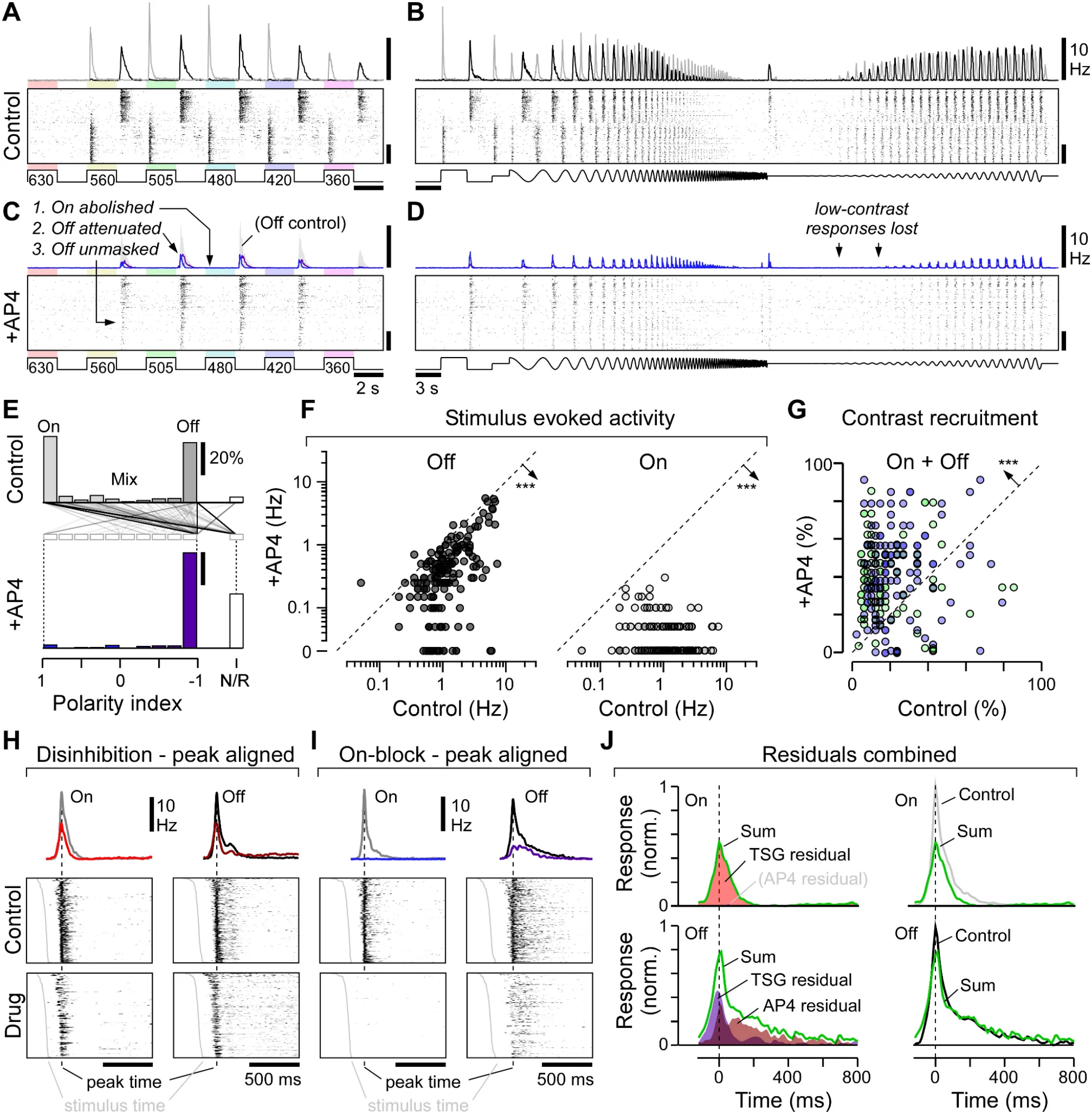
A common L-AP4-sensitive pathway dominates ON and fast OFF signalling. **A--D**, Population firing rates and heatmaps for wavelength steps (A,C) and chirps (B,D), before (A,B) and after the group III mGluR agonist L-AP4 (C,D). **E**, Polarity-index distributions before and after L-AP4; lines link matched cells; N/R, non-responsive. **F**, Paired evoked OFF/ON firing rates. **G**, Paired contrast recruitment thresholds for cells retaining measurable responses. Dashed lines in F,G, equality. **H**,**I**, Peak-aligned ON/OFF step responses before and after inhibitory blockade (H) or L-AP4 (I). **J**, Normalised residuals after the two treatments, their sum and control responses, separately for ON and OFF cells. Statistics, Table T1.

At least two pathways therefore appear to contribute to shark retinal output: a fast, AP4-sensitive pathway supplying ON and much of the OFF signalling, and a slower, relatively AP4-insensitive pathway providing additional OFF activity. A possible candidate for the former is the equivalent of the mammalian primary rod pathway (*78, 79*), through which ON bipolar circuitry also supplies signals to OFF cells. If so, its prominent contribution to fast ON and OFF signalling in sharks contrasts with the relatively slow responses typically associated with the mammalian rod bipolar pathway.

### Deep conservation of retinal cell identities

To identify the neurons likely to underlie AP4-sensitive signalling, we analysed single-nucleus transcriptomic data from *S. canicula* (*46*), spanning all major retinal cell classes (Fig. 6A,B). Consistent with Rh1-like spectral sensitivity (Fig. 2L), rods were the only distinct photoreceptor population resolved. Downstream, however, bipolar cells (BCs) exhibited considerable molecular diversity (see also Fig. S6A--D). Cross-species transcriptomic alignment using SAMap (*80*) revealed extensive correspondence between catshark and mouse BC populations (Fig. 6C).

**Figure 6.**
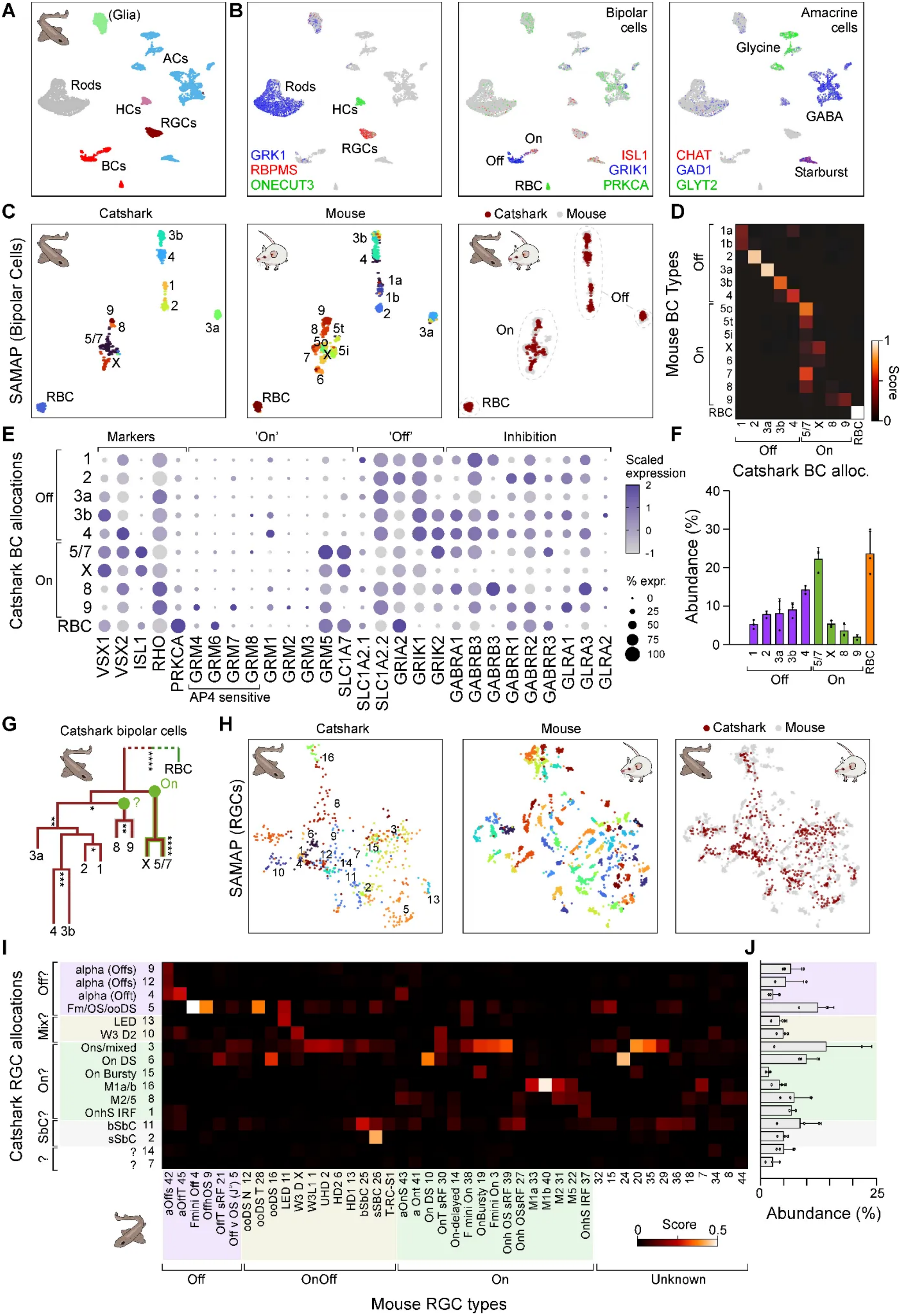
Deep conservation of retinal cell identities. **A**, Catshark retinal transcriptomic embedding (*46*), coloured by cell class: rods, horizontal cells (HCs), bipolar cells (BCs), amacrine cells (ACs), retinal ganglion cells (RGCs) and Müller glia (MGs). **B**, Selected molecular markers in the same embedding. ONECUT3 marks HCs in catshark. **C**,**D**, SAMap alignment of catshark and mouse BCs (individual and joint embeddings) and pairwise correspondence scores, respectively. **E**, BC markers, glutamate receptors/transporters and inhibitory receptors. **F**,**G**, BC abundances and transcriptomic clustering tree. Asterisks indicate approximately unbiased (AU) bootstrap support (*, >90%; **, >99%; ***, >99.9%; ****, >99.99%); NS, >70% to ≤90%; branches with support ≤70% are unlabelled. **H--J**, Corresponding SAMap embeddings, correspondence scores and abundances for RGCs, grouped by inferred response class using mouse nomenclature (*99*). Catshark cell-type assignments (alloc., allocation) are provisional, based on cross-species transcriptomic correspondence. In F and J, bars show means across three specimens weighted equally, with error bars extending to mean + 1 SD. Mouse types 5o, 5t, 5i and X correspond collectively to the 5a--d types of Shekhar et al. (2016). Statistics, Table T1.

**Figure 7.**
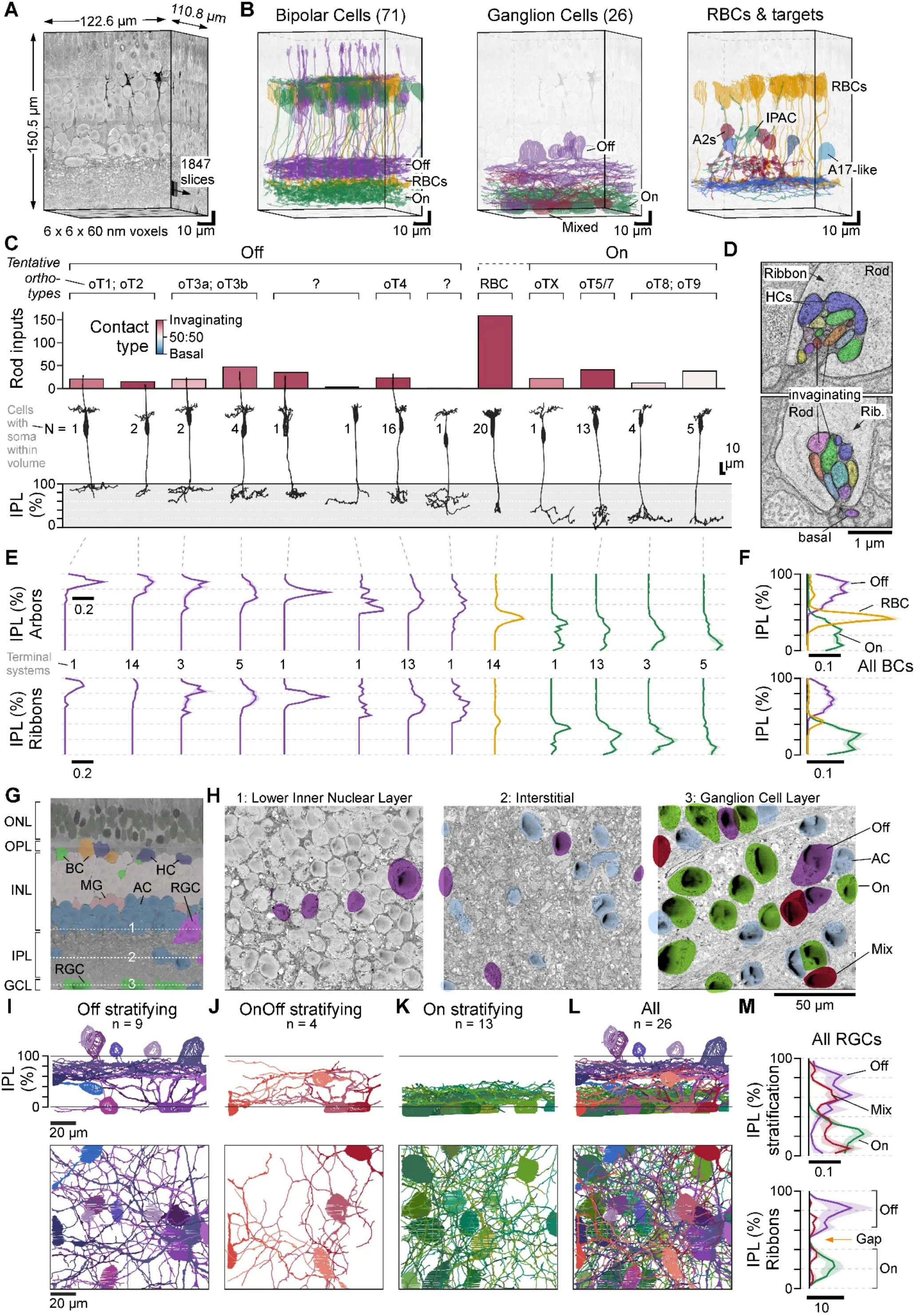
Anatomical reorganisation of conserved retinal pathways. **A**,**B**, *S. canicula* serial block-face scanning electron microscopy (SBF-SEM) volume spanning photoreceptor inner segments to nerve fibre layer, with reconstructions of bipolar cells (BCs; n = 71; Supplementary Movie M2), retinal ganglion cells (RGCs; n = 26; Supplementary Movie M3) and rod bipolar cells (RBCs) with A2, A17-like and interplexiform amacrine cells (IPAC). **C**, Representative BCs grouped by morphology, inferred polarity and tentative mouse orthotype (oT; ?, unresolved). Bars, rod convergence of illustrated cells, coloured by invaginating/basal contacts; numbers, somata within volume. **D**, Invaginating (top) and basal (bottom) BC contacts at rod terminals. HCs, horizontal cells. **E**,**F**, IPL depth profiles of BC arbours (top) and output ribbons (bottom), grouped by orthotype (E) or polarity/RBC identity (F). Numbers in E include terminal systems of cells with somata outside the volume. In F, profiles are shown separately for each BC population (top) and relative to their combined contribution (bottom). **G**,**H**, Retinal cross-section and tangential EM views at three depths. MG, Müller glia; ONL, outer nuclear layer; OPL, outer plexiform layer; INL, inner nuclear layer; IPL, inner plexiform layer; GCL, ganglion-cell layer. Colours: OFF-stratifying RGCs, purple; ON, green; mixed, red; ACs, blue. Displaced RGCs are likely underestimated (limited INL tracing). **I--L**, Cross-sectional (top) and tangential (bottom) RGC reconstructions: OFF (n = 9), mixed (n = 4), ON (n = 13) and all (n = 26). **M**, Corresponding IPL stratification and BC ribbon input profiles (ribbons: five OFF, two mixed and five ON RGCs with fully annotated BC inputs). Shaded bands in E,F,M indicate mean ± 1 SEM.

At the cell-type level (Fig. 6D, cf. Fig. 6E--G), we identified putative shark counterparts of all major mouse OFF BC types (*81*), including types 1a--4. Among conventional ON populations, clusters 5/7 and X showed clearer correspondence to mouse types, whereas the assignments of clusters 8 and 9 remained more tentative. These provisional assignments are based on transcriptomic evidence, pending functional validation. Shark and mouse rod bipolar cells (RBCs) mapped strongly to one another, and shark RBCs formed a distinct branch in the catshark clustering tree alongside groups of related conventional BC types (Fig. 6G). Moreover, comparisons with sea lamprey (*82*) revealed substantially stronger shark--mouse than lamprey--mouse BC correspondence (Supplementary Fig. S6E--H). This may partly reflect the fact that, while RBC and OFF BC identities are recognisable in lamprey, most conventional ON BC types lack clear lamprey counterparts. The diverse ON BC repertoire shared by sharks and mammals may thus have emerged early in jawed vertebrate evolution. The greater conservation of OFF BC identities across vertebrates is also consistent with the proposal that ON BCs evolved from ancestral OFF BCs (*19*).

We next compared the receptors and transporters through which BCs receive signals (Fig. 6E). OFF BC populations preferentially expressed ionotropic glutamate receptors, whereas putative conventional ON populations expressed various combinations of metabotropic glutamate receptors and putatively sign-inverting excitatory amino acid transporters (EAATs) (*28, 83, 84*). Notably, among the AP4-sensitive group III metabotropic glutamate receptors (mGluR4, 6, 7 and 8) (*85*), mGluR6 expression was concentrated almost exclusively in RBCs, with BC expression of the remaining group III receptors largely confined to the exceptionally rare BC orthotype 9. Thus, the canonical AP4-sensitive ON-pathway receptor was largely restricted to a single, ancient and molecularly distinct bipolar-cell population. The expression of ON-associated markers and candidate sign-inverting transporters supports the inferred ON identity of clusters 5/7 and X, although their light responses remain to be measured. Some group III receptors were also expressed by GABAergic ACs (*7*).

RBCs were particularly abundant, representing a substantial fraction of the putative ON BC population (Fig. 6F), alongside diverse conventional BCs. Thus, despite the apparent loss of cones, the catshark retina retains much of the conventional mammalian BC repertoire, although the abundance and signalling machinery of individual types differ.

The abundance of RBCs may help explain why ON output is dominated by a common fast signal despite the diversity of putative ON CBCs. If, as in mammals, signals from RBCs are also relayed to the OFF pathway, this could account for the fast, AP4-sensitive component of OFF responses, with conventional OFF BCs providing additional signals of diverse kinetics. We return below to why the conventional ON circuitry contributes so little to temporal response diversity.

We next asked whether this molecular conservation extended to RGCs. Cross-species transcriptomic alignment also revealed a number of candidate correspondences between catshark and mouse RGC populations (*4*) (Fig. 6H, Fig. S6I). Individual matches were generally weaker and less specific than for BCs but included putative counterparts of sustained and transient OFF alpha cells, direction-selective RGCs and several other ON, OFF and mixed-polarity populations (Fig. 6I). Molecular markers, receptor expression and relative abundances further distinguished these populations (Fig. S6I, Fig. 6J). Thus, the uniform temporal responses of ON RGCs do not necessarily imply a small repertoire of ON RGC types.

These comparisons support substantial conservation of retinal cell identities, particularly among BCs. To see how they are arranged and connected in sharks, we turned to synaptic-resolution electron microscopy.

### An all-rod retina reorganises conserved retinal pathways

In mammals, all but one bipolar-cell type receive their principal input from cones (*cone bipolar cells*, CBCs) (*86--88*). The exception, the rod bipolar cell (RBC), relays rod signals through specialised amacrine cells, forming the highly sensitive primary rod pathway (*78*). Two progressively less sensitive pathways involve rod--cone gap junctions (secondary) and direct rod contacts onto OFF CBCs (tertiary) (*78, 87, 89*), while ON CBCs typically lack direct rod input (*70, 88*). Although both rods and cones are likely ancestral to vertebrates (*19, 20, 82, 90, 91*), catsharks appear to have secondarily lost the principal input to CBCs and the secondary rod pathway, yet retain much of the CBC repertoire (Fig. 6C,D). How, then, are rod signals distributed across this diverse circuitry without cones?

We reconstructed a *S. canicula* retinal volume at synaptic resolution using serial block-face scanning electron microscopy (SBF-SEM; Fig. 7A, Methods). The volume (122.6 × 150.5 × 110.8 µm; 1,847 sections; 6 × 6 × 60 nm voxels) extended from the rod inner segments to the nerve fibre layer, encompassing all somatic layers. We skeletonised all BCs (n = 71) whose somata lay within the volume, as well as 26 RGCs, additional BC terminal systems from outside the volume, and selected synaptic partners and other cells (Fig. 7B, Fig. S7, Supplementary Movies M2 and M3).

The reconstructed BCs were morphologically similar to those of mice (*88*), with axon terminals typically confined to a narrow stratum of the IPL, contrasting with the frequently multistratified BCs of many non-mammalian species (Fig. 7C,E, see also Fig. S7) (*92--94*). We distinguished OFF and ON BCs by their IPL stratification in conjunction with the presence or absence of a Landolt club, a feature typically associated with OFF sublamina-stratifying BCs in non-mammalian retinas including in sharks (*58*). The two criteria agreed in all but one reconstructed BC. Using IPL stratification depth as a guide, alongside molecular orthotypes and their relative abundances (Fig. 6C,D), we provisionally assigned morphological BC populations to known mouse types wherever possible (Fig. 7C,E).

Despite these morphological similarities, shark BC axon terminals were arranged differently from those in mice. A broad central IPL band between the conventional OFF and ON BC output strata housed interstitial RGC and amacrine cell somata alongside the axon terminals of a morphologically distinct BC population (Fig. 7E,F), consistent with morphological descriptions in dogfish (*58*). The cells in this band had the characteristic morphology of mammalian RBCs, including densely branched dendrites emerging directly from the soma and compact axonal arbours with bulbous terminals. They were particularly numerous (20 of 71 cells, 28%), with relatively few output ribbons per cell (Fig. 6F, Fig. 7C,E). Together with transcriptomic (Fig. 6D), immunohistochemical and connectivity evidence presented below (Fig. 8), these features establish their RBC identity. Thus, rather than terminating within the ON territory as in mammals, shark RBCs formed a third major IPL territory, interposed between the conventional OFF and ON circuits. Centrally positioned ‘secondary’ RBC output strata have been described in teleosts (*95, 96*), bats (*97*), and anecdotally in macaque (*98*).

**Figure 8.**
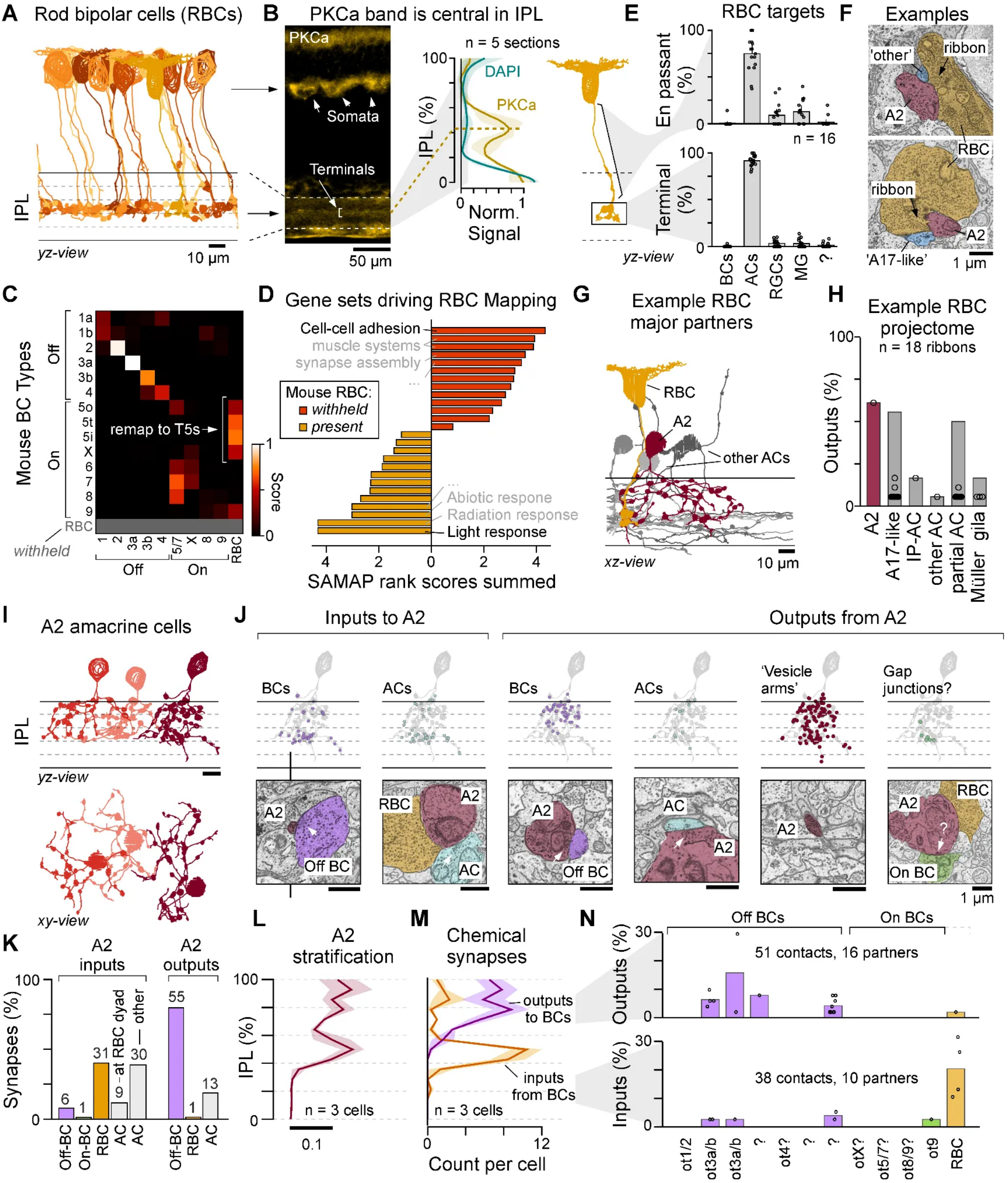
Conservation and divergence of the primary rod pathway. **A**, Cross-sectional RBC reconstructions, including partial cells. **B**, Protein kinase Cα (PKCα) immunolabelling and normalised PKCα/DAPI IPL profiles (five sections, Methods). **C**, SAMap BC correspondence after withholding mouse RBCs. **D**, Gene sets ranked by summed SAMap rank scores for shark RBC mapping with mouse RBCs included (yellow) or withheld (red); GO terms, contributing genes and scores in Supplementary Table T4. **E**, Postsynaptic classes at en passant and terminal RBC ribbons (16 complete RBCs; points, cells). Bars show mean per-RBC percentages; whiskers extend to the upper bound of the two-sided 95% Student’s t confidence interval. MG, Müller glia; ?, unidentified partners. **F**, Example RBC ribbon dyads with A2 and A17-like partners. **G**,**H**, Example RBC with selected partners and their distribution across its 18 ribbons. Percentages indicate the fraction of ribbons contacting each postsynaptic cell class and can sum to more than 100% because individual ribbons contact multiple partners. **I**, Three A2-like AC reconstructions in cross-sectional and tangential views. **J**, Locations and EM examples of BC/AC inputs, chemical BC/AC outputs, ‘vesicle arms’ and candidate gap junctions in an A2-like AC. **K**, A2 input/output fractions by partner class, separating AC inputs at RBC dyads from other AC inputs; numbers, synapse counts. **L**,**M**, IPL stratification and BC chemical input/output depth profiles (three A2-like ACs). Shaded bands indicate mean ± 1 SEM. **N**, Chemical outputs (51 contacts, 16 partners) and inputs (38 contacts, 10 partners) by BC orthotype (Fig. 7C). Points represent individual BCs; four additional OFF BC output contacts in K could not be assigned to a subtype and are excluded from N.

What then are the inputs to shark CBCs? Consistent with rod monochromacy, no clear cones were identified within the reconstructed volume, and direct rod input extended across all conventional ‘cone’ bipolar cells (Fig. 7C). Nevertheless, the illustrated RBC received input from substantially more rods than any of the conventional BCs shown. Moreover, whereas invaginating and basal cone contacts broadly distinguish ON from OFF BCs in mammalian retinas (*70*), invaginating rod contacts predominated across shark BC populations, irrespective of their inferred polarity (Fig. 7C,D). Rather than losing their CBCs along with their cones, catsharks appear to have connected them directly to rods.

Consistent with their exceptionally large receptive fields (Fig. 3K--M), the dendritic arbours of all reconstructed RGCs extended beyond the EM volume. Nevertheless, no two reconstructed RGCs were readily identifiable as the same morphological type (Fig. 7I--L). Together with the transcriptomic diversity described above (Fig. 6H,I), these observations suggest that catsharks, like mice (*13, 16, 99, 100*) and lampreys (*82*), possess a rich repertoire of RGC types whose diversity is only partially reflected in the responses to simple visual stimuli examined here (Figs. 1--5).

The ON and OFF output systems were also physically segregated. As in mice (*18, 101*), their dendrites occupied the inner and outer IPL, respectively. In sharks, however, these territories were separated by the broad central band of RBC terminals, with a corresponding gap in BC ribbon input to RGCs (Fig. 7I--M). This segregation extended to their somata: all 13 ON-stratifying RGCs occupied the conventional ganglion-cell layer (orthotopic RGCs), as did all nine reconstructed displaced ACs, whose processes also stratified within the ON territory. Among the latter, morphological and immunohistochemical evidence supported the widespread presence of cholinergic ACs, consistent with starburst amacrine cells (SACs) (Fig. S7B,C). This identification is further supported by a strong transcriptomic correspondence between catshark cluster C14 and mouse SACs (Fig. S8C--E), consistent with the inhibition-dependent direction selectivity described above (Fig. 4G--M). By contrast, seven of the nine OFF-stratifying RGCs had somata within the IPL (interstitial RGCs) or on its opposite side (displaced RGCs; Fig. 7G,H). The prevalence of displaced RGCs is likely underestimated, as only a small fraction of INL somata were traced. Four additional RGCs arborised across both territories (Fig. 7J). Even within this small volume, ON- and OFF-stratifying RGC somata appeared to cluster in the retinal plane (Fig. 7I--L). The different positions of ON and OFF RGCs, both in depth and perhaps also in the retinal plane, may explain why their electrical footprints differed (Fig. 2E--G).

How, then, does the centrally positioned RBC pathway distribute rod signals across these anatomically segregated ON and OFF circuits?

### A conserved primary rod pathway with divergent connectivity

The abundance of RBCs, their extensive rod convergence and largely exclusive expression of mGluR6 among BCs (Fig. 6), together with the pharmacological results (Fig. 5), suggest that shark retinal output is dominated by RBC signalling. But why do shark RBCs stratify where they do, and how do their signals reach the RGCs?

First, protein kinase Cα (PKCα), a hallmark of mammalian RBCs (*102*), was selectively expressed by shark RBCs (Fig. S6D), and PKCα immunolabelling revealed a prominent band of terminals in the central IPL, closely matching the stratification of reconstructed RBC axon terminals (Fig. 8A,B). When mammalian RBCs were excluded from the transcriptomic comparison, shark RBCs preferentially mapped onto mouse type 5 ON BCs, which stratify near the centre of the IPL (Fig. 8C). Among the gene sets contributing to this correspondence, cell-cell adhesion ranked highest (Fig. 8D, Table T4). Differences in the expression of cell adhesion molecules (*103*) may thus underlie the divergent stratification of an otherwise highly conserved BC type.

Second, despite their unusual stratification, shark RBCs exhibited a defining feature of mammalian RBC connectivity (*104, 105*): across 16 fully annotated RBCs, amacrine cells (ACs) were the predominant postsynaptic partners at both terminal and en passant ribbon synapses; the few direct contacts onto RGCs occurred primarily en passant (Fig. 8E,F). This en passant output contrasts with the terminal ribbon organisation of mammalian RBCs. This distinguishes RBCs from conventional BCs, which in both sharks and mammals provide substantial direct input to RGCs.

Third, individual shark RBC ribbon synapses frequently contacted two ACs resembling mammalian A2 and A17 ACs (*105, 106*) (Fig. 8F). Together with RBCs, these two cell types form the core of the highly sensitive primary rod pathway in mammals: A2 ACs distribute rod signals to conventional ON and OFF BCs, while A17 ACs provide local inhibitory feedback to RBCs. Both AC morphologies were prominent among the partners of a fully annotated RBC (Fig. 8G,H). Thus, a similar cellular motif appears to have been retained at individual synapses in sharks and mammals, despite the relocation of the pathway. How they interact, however, differs considerably.

### Conservation of the A2 amacrine cell pathway

In mammals, A2 ACs receive their principal excitatory input from RBCs and distribute rod signals to the OFF pathway through glycinergic synapses and to the ON pathway through gap junctions with ON CBCs (*78, 107*). We reconstructed three A2-like ACs (Fig. 8I). As also observed in zebrafish (*95*), their morphology resembled that of mammalian A2 ACs, with lobular appendages in the outer IPL and more finely branched processes extending into deeper strata. Cross-species transcriptomic alignment revealed a strong and selective correspondence between catshark cluster C1 and mouse A2 ACs (Fig. S8C--E), supporting the presence of a molecularly conserved A2 population in catsharks (*7*).

Their synaptic organisation further supported this identification: input and output synapses with BCs were spatially segregated across the dendritic arbour (Fig. 8M), most BC input arose from RBCs, and chemical synaptic outputs predominantly targeted conventional OFF BCs (Fig. 8J,K, Table T1). Curiously, a substantial fraction of their input from other ACs occurred at RBC ribbon dyads (see A17-like ACs below). Not all OFF BCs were equally represented amongst A2 outputs: particularly prominent were putative orthotypes 3a/b (Fig. 8N). Individual A2-like processes also closely followed the axonal branches of some of these BCs, whose arbours appeared preferentially elongated along a common retinal axis (Fig. S8A). Connections with OFF BCs were often reciprocal. Alongside the conventional route for RBC signals to reach OFF BCs, this allows direct rod signals from OFF BCs to enter the A2 network independently of RBCs, potentially reaching both ON and OFF pathways even under AP4 (cf. Fig. 5).

We also found evidence consistent with electrical coupling between shark A2 ACs and ON BCs. Although our EM data did not resolve gap junctions, numerous candidate sites of electrical coupling were apparent at contacts between A2-like ACs and ON BCs (Fig. 8J), resembling those described in zebrafish (*95*). Connexin 36 (Cx36), a key component of mammalian A2 gap junctions (*108, 109*), was not detected in the shark transcriptomic data, as in lamprey A2-like Acs (*82*). However, immunolabelling revealed abundant Cx36 puncta throughout the shark retina (Fig. S8B). Puncta were particularly concentrated in the OPL, consistent with a role in horizontal-cell circuitry, but were also present throughout the inner retina, including within the IPL. Cx36 may therefore have escaped transcriptomic detection for technical reasons, although we could not assign individual IPL puncta to specific cell types.

Despite these striking similarities, shark A2 ACs differed from their mammalian counterparts in two notable respects. First, their arbours did not extend into the innermost IPL, consistent with the more central stratification of shark RBC terminals (Fig. 8I,L). Second, they possessed numerous short processes densely packed with synaptic vesicles, which we termed ‘vesicle arms’ (Fig. 8J). These structures occurred throughout their arbours, but their postsynaptic partners and modes of transmission remain unknown.

The A2 AC therefore appears to have retained much of its connectivity despite its change in position. The A17-like ACs differed more substantially.

### A17-like amacrine cells form a feedforward inhibitory network

The second major synaptic partner of mammalian RBCs, the A17 AC (*106*), has long, thin neurites bearing synaptic varicosities, each receiving excitatory input from an RBC and returning inhibition to the same terminal (*110, 111*). A single murine A17 AC thus comprises many largely independent local feedback circuits (*106*). In catsharks, morphologically similar processes formed a dense plexus within the central IPL (Fig. 9A). Most extended laterally beyond the reconstructed volume without encountering a soma, suggesting that they belong to large-field ACs, potentially comprising more than one cell type. We annotated synaptic connectivity in three cells whose somata lay within the volume and 13 partially reconstructed A17-like processes (Fig. 9C). Their long, thin, varicose neurites resembled those of mammalian A17 ACs and stratified alongside RBC terminals (Fig. 9A,B), although their full dendritic extent could not be established within the reconstructed volume.

**Figure 9.**
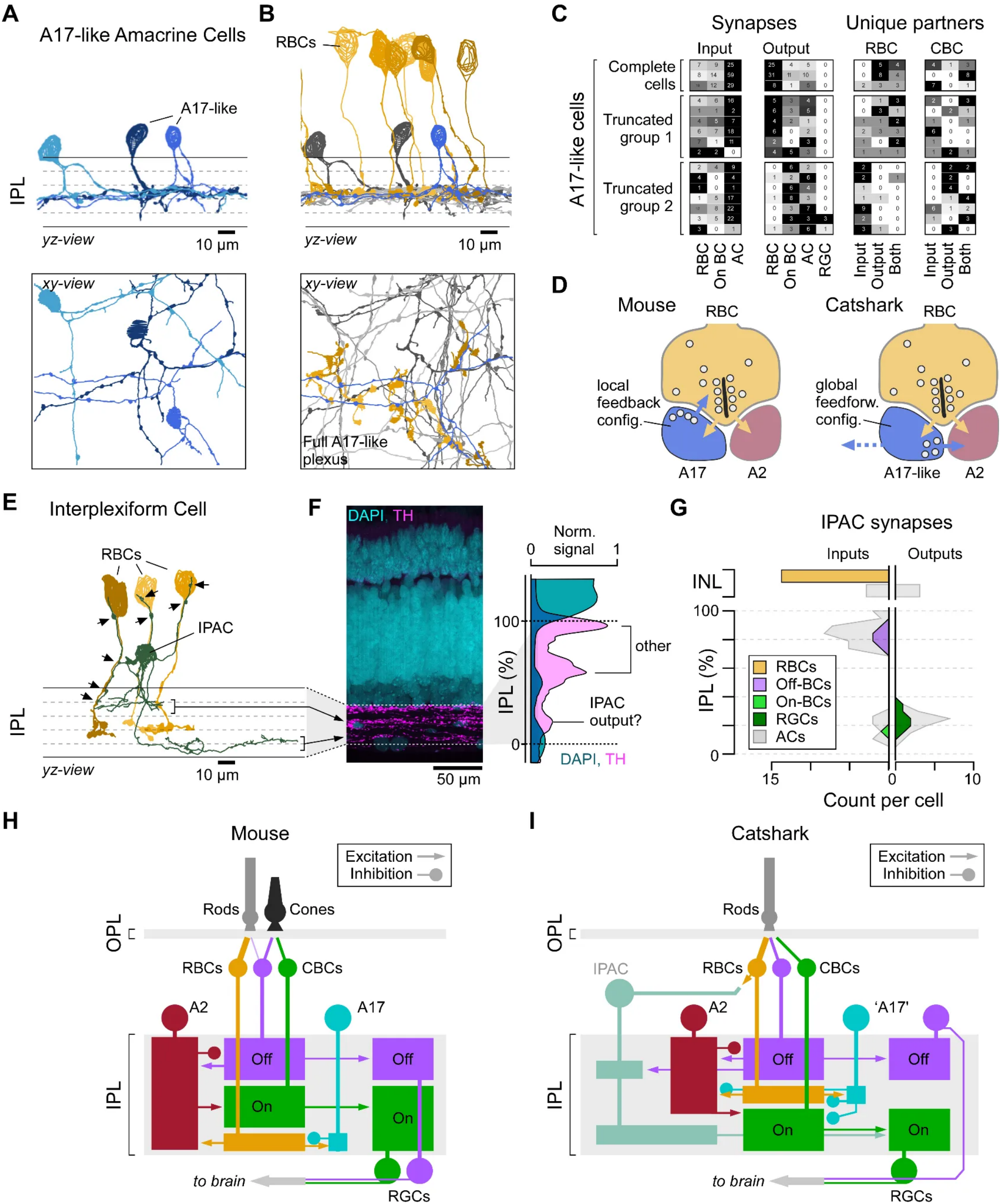
Divergent synaptic organisation of the rod bipolar pathway. **A**,**B**, Cross-sectional (top) and tangential (bottom) views of three A17-like ACs (A) and an example with presynaptic RBCs (gold) and the A17-like plexus (grey; B). **C**, Input/output synapse counts by cell class (left) and unique presynaptic, postsynaptic and reciprocal RBC/CBC partners (right; CBCs, cone bipolar cells). Rows, individual reconstructions; truncated processes divided into two tentative connectivity groups (Fig. S9G,H). Shading, row-wise fractions within submatrices (white, 0%; black, 100%). **D**, Mouse and catshark RBC dyads, consistent with local feedback and feedforward inhibition, respectively. **E**, Interplexiform AC (IPAC) and three presynaptic RBCs; arrows, en passant contacts along RBC axons and near somata (Supplementary Movie M4). **F**, Tyrosine hydroxylase (TH, magenta) and DAPI (cyan) labelling and normalised IPL profiles; deepest TH band matches IPAC output depth. **G**, IPAC input/output depth profiles by partner class. **H**,**I**, Schematic mouse and catshark retinal circuits, respectively.

Their extensive input from RBCs also supported their identification as A17-like ACs. Unlike the clear A2 correspondence, however, transcriptomic mapping to mouse A17-associated populations was relatively weak and shared across several catshark clusters (C6--C8; Fig. S8E), precluding confident assignment of individual A17 orthotypes. In contrast to their mammalian counterparts, they rarely returned inhibition to the same RBC, and almost never near the site of input. Instead, they targeted other RBCs, conventional ON BCs and ACs, with considerable variation in the balance of these outputs. Principal component analysis of synaptic connectivity distinguished two putative groups of A17-like processes, differing primarily in their synaptic output to RBCs (Fig. 9C, Fig. S9G,H). Whether these represent distinct cell types remains unclear. A comparable diversity of RBC-associated wide-field ACs has been reported in zebrafish, where some return inhibition to RBCs and others do not (*95*). Mouse transcriptomic atlases likewise distinguish two A17-associated populations (*7*). Even at individual RBC-A2-A17 synaptic dyads (*105, 106*), A17-like processes frequently targeted the A2 AC rather than the presynaptic RBC (Fig. 9D). Together with their extensive reciprocal connectivity with conventional ON BCs, this organisation suggests that shark A17-like ACs form a broader, putatively ‘global’ network of ON-pathway inhibition, rather than primarily mediating local feedback.

This organisation may explain two features of shark retinal output: the scarcity of local feedback inhibition onto RBCs is consistent with the limited effect of inhibitory blockade on some aspects of RBC-dependent signalling (Fig. 4A--F), while RBC-driven inhibition of conventional ON BCs may suppress competing signals and contribute to stereotyped ON kinetics (Fig. 3B,H). If so, blocking both RBC signalling and inhibition should reveal additional ON responses. Indeed, simultaneous blockade of inhibition and AP4-sensitive signalling uncovered a diverse set of ON responses (Fig. S9A--F, Table T1), consistent with the alternative glutamate-signalling machinery of conventional ON BCs (Fig. 6E). The shark ON system thus appears capable of generating diverse temporal signals that are normally masked by the dominant RBC pathway.

### Interplexiform circuitry extends the reach of the rod bipolar pathway

Finally, although putative A2-ON BC gap junctions provide a potential route for RBC signals to enter the ON pathway, neither RBC nor A2 AC arbours reach the deepest IPL strata. Another possible route emerged when we traced an interplexiform AC (IPAC; Fig. 9E). Its ascending processes closely followed the axons and somata of three neighbouring RBCs, receiving numerous synaptic inputs along these trajectories. Although only one IPAC was reconstructed, similar synaptic specialisations beneath RBC somata were widespread, suggesting a more general circuit motif.

Within the IPL, the IPAC received additional input from conventional OFF BCs, while its output synapses targeted other ACs and directly contacted RGCs deep within the ON territory (Fig. 9G, Supplementary Movie M4). This one cell thus spans all three territories, both anatomically and in terms of its connectivity.

Given the dopaminergic identity of IPACs in other vertebrates (*112*), we immunolabelled tyrosine hydroxylase (TH), a central enzyme in dopamine synthesis (*113*). Of the three prominent bands of TH immunoreactivity within the IPL, the deepest closely matched the synaptic output territory of the reconstructed IPAC, consistent with its putative dopaminergic identity and TH localisation to output sites (Fig. 9F,G).

The catshark primary rod pathway therefore appears to retain the principal neuronal components of its mammalian counterpart. These neurons are positioned and connected differently, and the pathway plays a different role in vision (summarised in Fig. 9H,I). Many of the conventional CBC types also remain and receive direct rod input, yet their cellular diversity is not reflected in a corresponding diversity of temporal response profiles at the retinal output, particularly in the ON pathway.

## Discussion

Perhaps the most striking aspect of the shark retina is how many familiar cell types it contains, given how differently it operates. Despite more than 400 million years of independent evolution (*29*), catsharks and mammals share many retinal cell types and face broadly similar challenges in low-light vision (*33, 35*), yet differ profoundly in how their retinal circuits operate. Below, we discuss how changes in molecular (Fig. 6), anatomical and synaptic properties (Figs. 7--9) relate to these functional differences (Figs. 1--5), and what this might tell us about the evolution of neural circuits in general (*1*).

### Distinct evolutionary trajectories of neural computations

First, the overall function of a neural circuit and the computational roles of its constituent pathways can follow distinct evolutionary trajectories.

Although shark retinal response profiles broadly resemble those of nocturnal mammals, their ON and OFF pathways divide computational labour differently. Whereas mammalian ON and OFF pathways often extract complementary information from visual scenes (*51, 52, 56*), shark ON pathways favour fast, low-contrast signals and finer spatial scales, while OFF pathways exhibit greater temporal diversity (Figs. 1,3). Conversely, in zebrafish and chicken, OFF pathways preferentially encode rapid changes in light intensity, while ON pathways emphasise spectral information (*44, 114*), which is largely absent from shark retinal output. Perhaps, then, it is the relatively balanced tuning of ON and OFF pathways in mammals, rather than their disparate specialisations in these sharks, teleosts and birds, that warrants an evolutionary explanation. The functional symmetry of mammalian ON and OFF pathways may represent an evolutionary innovation in its own right. Broader phylogenetic sampling will help test this possibility and disentangle the effects of ecology and evolutionary history. The dissociation between neuronal identity and circuit function is not unique to vision. For example, in sea slugs, homologous interneurons can differ in both their synaptic connectivity and their functional contribution to circuits that generate remarkably similar swimming behaviours (*115, 116*).

A similar argument can be made at the level of the mechanisms that implement a computation. In mammals, inhibition extensively shapes the temporal and spatial properties of retinal computations (*15, 28, 59-- 61*), whereas blocking inhibition in sharks leaves many basic response properties largely intact (Fig. 4). Yet in both groups, direction selectivity critically depends on inhibition (*65*), despite differences in how direction selectivity is distributed across ON and OFF pathways, as also observed in salamanders (*117*). Inhibition can therefore be of rather different importance to the retina as a whole, while retaining a key role in one particular computation.

### Modular evolution of neuronal properties

Second, neuronal properties appear to be evolutionarily modular, such that some can change substantially while others remain deeply conserved (*118, 119*). ON and OFF RGCs in sharks have their somata at different retinal depths, and a prominent band of RBC terminals separates their dendrites (Fig. 7). What makes this arrangement particularly interesting is that RBCs are amongst the most deeply conserved neuronal types in the vertebrate retina (*82, 95*). Their A2 and A17-like partners also occupy more central IPL territories, effectively repositioning the entire rod bipolar pathway (Figs. 8,9). While RBC molecular identity, dendritic morphology and receptor machinery are remarkably conserved, genes encoding cell adhesion molecules contribute strongly to their molecular similarity to a different mammalian BC type that terminates at a similar depth (Fig. 8A--D). Comparative studies of cortical and nematode neurons have similarly revealed that anatomical properties and molecular signalling machinery can change considerably without loss of the underlying cell type (*5, 120*). Perhaps, in evolutionary terms, changing particular sets of genes allows one to change some properties of a cell without changing others. In this context, evolutionary changes in neuronal properties and circuit connectivity, often treated as separate mechanisms of circuit evolution (*1*), may go hand in hand: changes in the molecules that guide neurites to their targets during retinal lamination (*121--123*) could reorganise an entire circuit without changing its constituent cell types.

### Conservation of synaptic partners versus circuit architecture

Third, conserved synaptic partnerships need not imply conserved patterns of connectivity. Despite their different positions in the retina, shark and mammalian RBCs share principal partners, even at individual ribbon synaptic dyads (Figs. 8,9). Yet whereas the mammalian A17 provides predominantly local feedback inhibition to RBCs (*78, 106*), the corresponding synaptic arrangement in sharks is consistent with feedforward inhibition of A2 ACs. The apparent preservation of the RBC--A2--A17-like motif in sharks, zebrafish and mammals suggests that it was already present in the last common ancestor of jawed vertebrates (*95*), while molecular evidence from lamprey (*82*) and deeper evolutionary considerations (*19*) open the possibility that RBCs themselves may predate the vertebrate retina. Nevertheless, the ancestral connectivity within this motif remains unresolved. Interestingly, the dominance of RBC signalling in catsharks may find its evolutionary counterpoint in the apparent loss of anatomically distinct RBCs in birds (*124, 125*), despite their putative transcriptomic identification in chicken (*126*). Consistent with this notion, PKCα-positive presumed RBCs have been identified in nocturnal but not diurnal snakes (*127*). The evolutionary fate of this ancient neuronal type may thus be intimately linked to light ecology, ranging from functional dominance to outright loss.

The diversity of A17-like connectivity in sharks suggests that a simple switch from feedback to feedforward inhibition may be only part of the story. Together with the extensive connections of A17-like neurons to conventional ON BCs, these findings may help explain why inhibition has relatively little influence on basic retinal signalling (Fig. 4) and why conventional ON pathways contribute so little under normal conditions (Figs. 3,5, S9). While evolutionary changes in subcellular connectivity can retune existing computations, as shown for mammalian starburst ACs (*11*), the shark A17-like circuit suggests that rewiring may also change the nature of the computation itself. If shark A17-like varicosities operate as independently as those of mammals (*106*), their local computations would differ despite their broadly conserved morphology and synaptic partners. Alternatively, do signals at different synaptic sites interact in shark A17-like cells? If so, the way an individual cell integrates its inputs may itself have changed. Connectivity and the computations of individual neurons may thus evolve together, even within conserved circuits. Future studies combining more extensive connectomic reconstructions with targeted physiological measurements from identified neurons could test these alternatives directly.

Another aspect to consider is what happens when a cell changes its position. For example, the central stratification of shark RBCs and A2 ACs limits their access to the deeper ON territory, a gap that interplexiform circuitry may help bridge (Fig. 9). Repositioning conserved neurons may therefore be accompanied by recruitment of additional cell types into their circuitry. Why much of the fast OFF signal survives inhibitory blockade despite its apparent dependence on RBCs remains unclear. Other routes may be involved: the function of the A2 vesicle arms is unknown (Fig. 8J), the IPAC provides an alternative route to RGCs (Fig. 9E--G), and at least one reconstructed RGC exclusively received input from unknown ACs within the volume. Interestingly, indirect signalling from BCs to RGCs via ACs has long been proposed to be a major feature of the amphibian retina (*128, 129*).

More broadly, the concentration of anatomical, molecular and synaptic differences around the RBC pathway raises the possibility that it represents an evolutionary hot spot within the vertebrate retina (*1*). In this view, evolutionary hot spots may centre as much on deeply conserved neuronal populations whose properties and interactions are particularly consequential for network computation as on populations whose identities are evolutionarily labile.

### Latent computational capacities as substrates for evolution

Finally, for a circuit to send a new kind of signal, it need not necessarily acquire a new way of computing that signal. Despite the apparent loss of cones (*36, 45, 46, 130, 131*), catsharks retain much of the conventional cone bipolar cell repertoire, now with direct access to rod signals (Fig. 7). Yet the diversity of conventional ON circuitry is poorly reflected in the stereotyped temporal responses of ON RGCs to simple visual stimuli (Fig. 3). The combined blockade of AP4-sensitive signalling and inhibition reveals a much wider range of ON response kinetics that is normally concealed (Fig. S9). Whether A17-like ACs specifically mediate this suppression remains to be tested. Similarly, AP4 alone uncovers weak OFF responses in a subset of previously ON-dominated RGCs (Fig. 5C--E) potentially mediated by the reciprocal connectivity of OFF BCs with A2 ACs and the putative electrical coupling of the latter to ON BCs (Fig. 8I--M), and/or via interplexiform circuitry (Fig. 9E--G). While RBCs are the most likely source of AP4-sensitive signalling, group III receptor expression in GABAergic ACs suggests that AP4 may also act elsewhere in the circuit.

Thus, both the temporal diversity and the polarity of retinal output can be altered by changing the relative contributions of existing pathways.

Latent signalling capacities have long been recognised in the vertebrate retina (*132--134*), and more recently across successive stages of visual processing (*28*). The evolutionary recruitment of such latent capacities has been particularly well studied in motor circuits (*135--139*). The shark retina illustrates why retaining diverse cell types may matter for subsequent evolution. Even after the apparent loss of cones, many of the neurons that would normally receive their input can convey diverse rod signals to the brain. The capacity of retinal neurons to acquire alternative sensory inputs is also apparent during photoreceptor degeneration in mammals (*140, 141*).

In evolutionary terms, then, the loss of a sensory input need not be accompanied by the loss of the cells that used to process it. The presence of a neuronal type in a circuit therefore need not imply that it is essential to its current function: some populations may be tolerated rather than load-bearing yet acquire new functions over time. This may be one way in which an ancestral circuit blueprint influences the trajectory of circuit evolution (*1*): rather than merely constraining computational diversification, the evolutionary retention of neuronal diversity and connectivity may preserve a reservoir of computational capacities upon which subsequent evolutionary processes can act.

## Conclusion

As comparative molecular atlases continue to reveal the antiquity of neuronal populations throughout animal nervous systems (*4, 5, 82, 120*), our findings underscore that the evolutionary history of a neuronal type is not necessarily that of its function. Neural computation evolves through changes at partly separable levels of organisation, from molecular programmes and subcellular computations to synaptic relationships and the deployment of entire pathways. A change at one of these levels can have far-reaching consequences at another. As illustrated by the shark retina, the deep conservation of neuronal identities need not constrain the computational diversification of nervous systems but may instead provide its foundation. Evolution can thus fundamentally change what a neural circuit computes without fundamentally changing the neurons that build it.

## Acknowledgments

We thank Rachel O. Wong for her advice on electron microscopy, Greg Schwartz and Marlyn Li for sharing mouse RGC data, and Annette Allen for sharing mouse and grass mouse dLGN data.

## Author contributions

GK: Conceptualisation; Methodology; Investigation; Formal analysis; Data curation; Visualisation; Writing; MS: Methodology (MEA systems/analysis); Investigation (Chicken MEA); DT: Methodology (transcriptomics); PKS: Investigation (Immunostainings); LM: Investigation (EM-analysis: BC-dendrites); YT: Investigation (Immunostainings); CAMY: Investigation (Frog MEA); LS: Investigation (Zebrafish MEA); MF Investigation: (Immunostainings / backfills); SK: Resources (EM-data acquisition); KS: Funding acquisition; Supervision; DB: Investigation (EM-analysis); Funding acquisition; TB: Conceptualisation; Supervision; Funding acquisition; Formal analysis; Visualisation; Writing. All authors: Writing -- review & editing.

## Data and materials availability

### MEA

Spike-sorted DataFrames (including QI values), associated metadata, analysis scripts and software dependencies will be made publicly available upon publication. Raw voltage recordings are available upon reasonable request owing to their large size.

### Electron microscopy

The EM volume, neuronal reconstructions and synaptic annotations (.nml files), and associated Python scripts, notebooks, and necessary packages will be made publicly available upon publication.

### Transcriptomics

Original transcriptomic datasets are publicly available as described in their source publications. Derived cross-species alignments, annotations and gene correspondence tables will be made publicly available upon publication.

## Supplementary Materials

Materials and Methods; Figs. S1 to S9; Tables T1 to T4; Movies M1 to M4 (separate files).

## Materials and Methods

### Physiology: data acquisition

#### Animals and retinal preparation

All animal work was conducted in accordance with institutional animal welfare requirements and the UK Animals (Scientific Procedures) Act 1986. Retinas were obtained following euthanasia in accordance with Schedule 1. Transgenic zebrafish were maintained under UK Home Office project licence PE08A2AD2.

##### Catsharks

Embryos were obtained from North Wales Biologicals and maintained before and after hatching in a custom-built recirculating water system. Animals were provided frozen krill (*Euphausia pacifica* and *Euphausia superba*; BCUK) ad libitum. Water parameters were monitored and partial water changes performed regularly. Salinity was maintained at 32--35 ppt and temperature at 13--16 °C. Tanks were enriched with gravel and hollow caves, and animals were group-housed on a 12 h light:12 h dark cycle (19:00--07:00). Physiology recordings were obtained from dark-adapted animals aged 2--7 months, euthanised with tricaine methanesulfonate (MS-222). Eyes were rapidly enucleated by cutting around the cornea and severing the optic nerve close to the eye to minimise traction on retinal ganglion cell (RGC) axons. The cornea was immediately punctured to allow oxygenated Ringer solution to enter the eye, then removed along with the lens. The ventral retina, including the optic nerve head, was excised to facilitate flattening. Vitreous fibres and the inner limiting membrane were removed as far as possible using forceps and fine needles.

The remaining retina was placed retinal pigment epithelium (RPE) side down on an Anodisc membrane (Cytiva Whatman), briefly blotted on absorbent paper and rehydrated in Ringer solution. Filter paper was placed against the ganglion-cell surface, and blotting and rehydration were repeated before the Anodisc was removed. Pieces (∼5 mm^2^) from the temporal or nasal retina were detached from the filter paper and trimmed to 2.5--3 mm^2^ to prevent folding. For receptive-field measurements using checkerboard white noise, central retinal pieces were also recorded, and the RPE was retained.

Each piece was transferred to the multielectrode array (MEA) chamber using a wide-bore glass pipette and positioned with the ganglion-cell layer facing the electrodes. Ringer solution was briefly withdrawn and gently replenished to promote contact with the array. A lightweight, custom 3D-printed weight with an Anodisc window held the tissue flat while allowing visual stimulation. The tissue was allowed to settle for 30 min before recording.

##### Xenopus

Retinal MEA recordings followed the general approach described in Ref. (*144*) (Appendices A.4 and A.7), using the high-density recording configuration described below. An adult wild-type male *Xenopus laevis* was dark-adapted overnight and euthanised by concussion followed by brain destruction. Eyes were enucleated after confirmation of death, opened along the cornea and placed in Ringer solution. The anterior eye and vitreous were removed, and the retina was separated from the choroid. Retinal pieces were cut to fit the MEA recording area, with residual RPE removed where necessary. Pieces were placed ganglion-cell side down in the Ringer-filled MEA chamber and held in place using an Anodisc membrane attached to a custom 3D-printed frame. All preparation steps were performed under dim red light.

##### Zebrafish

Adult fish (WT or sws2:nfsBmCherry) were dark-adapted overnight for at least 12 h and euthanised under dim red light by immersion in 1--2 °C water for approximately 30 s, followed by decapitation. Heads were placed in Ringer solution and eyes enucleated. The cornea, lens and vitreous were removed, followed by the sclera and choroid, retaining as much retinal pigment epithelium (RPE) as possible. The inner limiting membrane was removed. Four radial incisions extending approximately one-third of the distance from the retinal edge to the optic nerve allowed the retina to be flattened onto filter paper (MCE Membrane Filter, AABG0100), photoreceptor side against the paper. Excess solution was briefly removed (∼5 s) on paper towel. The retina was transferred to the MEA chamber with the ganglion-cell layer facing the array; solution was temporarily removed and then replenished to promote attachment. A harp slice grid (ALA HSG-MEA-5B, 0.4 g) was placed on the filter paper. Retinas were dark-adapted for 45 min before recording and continuously perfused with Ringer solution bubbled with 95% O_2_/5% CO_2_.

##### Chicken

Retinas from male chicks were dissected and prepared as described in Ref. (*44*), except that the RPE was retained because transparent MEAs were used. In brief, chicks were dark-adapted overnight for at least 12 h before euthanasia and enucleation under infrared illumination. Retinal dissection was performed in oxygenated, high-magnesium Ringer solution. Following removal of the cornea, lens and vitreous, pieces of dorsal retina were flattened on filter paper, and the sclera and choroid were removed. Unfolded retinal pieces were transferred to the MEA with the ganglion-cell layer facing the electrodes, allowed to settle for approximately 30 min and continuously perfused with recording Ringer solution.

#### Ringer solutions

##### Catsharks

The adapted elasmobranch Ringer solution (940 mOsm/L, pH 7.3) was prepared in purified water (18.2 MΩ·cm; Purelab Chorus, ELGA) and contained (in mM): 260 NaCl, 2.95 KCl, 350 urea, 3.97 CaCl_2_, 0.24 MgSO_4_, 20 NaHCO_3_ and 10 D-glucose. The solution was bubbled with 95% O_2_/5% CO_2_.

##### Xenopus

Ringer solution (265 mOsm/L, pH 7.4) was prepared in purified water (18.2 MΩ·cm; Purelab Chorus, ELGA) and contained (in mM): 110 NaCl, 2.5 KCl, 1 CaCl_2_, 1.6 MgCl_2_, 22 NaHCO_3_ and 10 D-glucose. The solution was bubbled with 95% O_2_/5% CO_2_.

##### Zebrafish

Ringer solution (255 mOsm/L) was freshly prepared for each experiment in purified water (18.2 MΩ·cm; Purelab Chorus, ELGA) and contained (in mM): 96.7 NaCl, 2.01 KCl, 0.787 MgCl_2_·6H_2_O, 1 NaH_2_PO_4,_ 15.4 D-glucose, 20.1 NaHCO_3_, 2.07 CaCl_2_ and 0.411 L-glutamine. The solution was bubbled with 95% O_2_/5% CO_2_ for at least 5 min before adding CaCl_2_ and L-glutamine.

##### Chicken

Ringer solution (331 mOsm/L) contained (in mM): 100 NaCl, 6 KCl, 2 MgSO_4_, 1 CaCl_2_, 30 NaHCO_3_, 1 NaH_2_PO_4_ and 50 sucrose. The solution was freshly prepared for each experiment and bubbled with 95% O_2_/5% CO_2_ for at least 1 h before use. For dissection, an additional 0.4 mM MgSO_4_ was included (*44*).

#### Multielectrode array recordings

Catshark (excluding receptive-field recordings) and frog recordings were performed using the BIOCAM X system (3Brain) with Arena HD-MEA chips (4,096 electrodes in a 64 × 64 array, 2.67 × 2.67 mm recording area, 21 µm electrode diameter, 42 µm pitch, 7 mm chamber depth). For Xenopus, CorePlate™ 1W 27/42L chips (3Brain) were used. Data were acquired using Brainwave 4 (3Brain) at approximately 18 kHz (17.85 kHz for the electrical-image analyses).

Zebrafish and chicken recordings were performed using the MEA2100 system (Multichannel Systems, Germany). Zebrafish arrays contained 256 electrodes (16 × 16, 30 µm diameter, 100 µm pitch); chicken arrays contained 256 electrodes (10 µm diameter, 30 µm pitch). Shark receptive-field recordings also used the chicken array configuration, with the RPE retained. Chamber depth was 6 mm. Data were acquired using Multichannel Experimenter at 20 kHz.

Approximate recording temperatures and animal numbers for the six retinal datasets are indicated in Supplementary Table T2. Recording temperatures are also indicated in Fig. 1G.

#### Visual stimulation

##### Catsharks and frogs (BIOCAM X)

Visual stimuli were projected onto the photoreceptor side of the retina using two custom-modified projection engines (DLP LightCrafter E4500 MKII Fiber Couple). Six LEDs had peak wavelengths of 360, 420, 480, 505, 560 and 630 nm. LED power was set to 50 nW except for UV (20 nW maximum) before neutral-density attenuation by two orders of magnitude (Edmund Optics), corresponding to delivered powers of 0.5 nW and 0.2 nW, respectively.

Shark stimuli comprised full-field colour steps (2 s ON, 2 s OFF, ten repetitions at each wavelength), an achromatic compound chirp (all LEDs concurrently active) (*13*), moving squares and checkerboard white noise. The chirp (three repetitions, 78 s each) comprised luminance steps, a logarithmically increasing frequency sweep (0.2--8 Hz, 100% contrast) and a contrast sweep at 1 Hz with a quadratic amplitude ramp from 0 to 100% contrast (Fig. 3A). White squares (1 × 1 mm -- instead of bars, to minimise spatial position artefacts) moved across a dark background at 1 mm s^−1^ in eight directions spaced 45° apart. Each sweep lasted 4 s, covered 4 mm and was preceded by a 50-ms dark interval. The eight-direction sequence was repeated 10 times. For shark receptive-field measurements using the MEA2100, dense binary checkerboard white noise was presented at 1 Hz over a 3.6 × 3.6 mm field, with each checker comprising 60 × 60 display pixels (6 µm per pixel), corresponding to 360 × 360 µm on the retina. For Xenopus, full-field steps (2 s ON, 2 s OFF) were presented ten times for each LED, and responses to the 505-nm green LED of the same projection system were used for the cross-species comparison (Supplementary Table T2).

##### Zebrafish and chicken (MEA2100)

Eight spectral LEDs (λmax: 365, 413, 460, 510, 535, 560, 610 and 660 nm) were mounted on an Adafruit 24-channel 12-bit PWM board and controlled using a TLC5947 driver (SPI interface). LEDs from 413--660 nm were bandpass-filtered (Edmund Optics 34-493, 65-088, 65-095, 97-887, 65-103, 86-086). A liquid light guide (LLG5-8H, Thorlabs) delivered light to a custom-modified DLP LightCrafter E4500 MKII Fiber Couple projection engine, which illuminated the ganglion-cell side of the retina. Each LED was set to 5 nW at the level of the electrode array (photopic conditions). Stimuli, written in C++ and uploaded via PlatformIO to an Adafruit ESP32 Feather V2 microcontroller, covered an area larger than the array. Full-field flashes of each LED (2 s ON, 2 s OFF) were repeated five times. For the cross-species comparison, we used the 510-nm LED, whose peak wavelength after filtering was 500 nm.

#### Pharmacology

Inhibitory signalling was blocked by extracellular application of gabazine (10 µM; Sigma-Aldrich S106-10MG), TPMPA (75 µM; T200-10MG) and strychnine (20 µM; S8753-25G), antagonists of GABA-A, GABA-C and glycine receptors, respectively (*62*). Group III metabotropic glutamate receptors, including mGluR6, were activated with L-AP4 (50 µM; Sigma-Aldrich A7929-.5MG) (*75*). These treatments were applied separately or in combination as indicated (Figs. 4, 5 and S9). Drugs were added directly to the recording chamber. No visual stimuli were presented during the first 5 min after drug application; this interval was established in pilot experiments using brief white flashes (1 s, three repeats). No washout was performed.

### Physiology: data analysis

#### Spike sorting and response quality

Data acquired with BIOCAM X and MEA2100 were spike-sorted using Herding Spikes 2 (HS2) (*145*) and Spyking Circus (*146*), respectively. Xenopus data were bandpass filtered and spike-sorted using HS2 v0.3.7. Spike-sorting parameters for all datasets recorded in this study are listed in Supplementary Table T3.

##### Response quality

Trial-to-trial reproducibility for the full-field colour steps and chirp was assessed using a quality index (QI), defined as the temporal variance of the trial-averaged firing rate divided by the mean temporal variance of individual trials. Firing rates were estimated by kernel density estimation separately for each repetition. For firing-rate matrix C(t,r), with time t and repetition r, QI = Var_t_[mean_r_(C)] / mean_r_[Var_t_(C)]. The QI thresholds were 0.146 for colour steps and 0.497 for the chirp, with units retained when they met the threshold for at least one stimulus. The full-field datasets used for subsequent analyses had already been filtered by the colour-step QI criterion. The more stringent chirp threshold reflects its use in quantifying complex temporal and contrast response properties, whereas the colour steps primarily established spectral tuning and response polarity.

#### Spike train processing and cell selection

Unless otherwise specified, statistical comparisons of MEA population responses were performed at the level of individual recordings, with occasional multiple recordings obtained from individual retinas. Paired pharmacological comparisons used matched cells or recordings as indicated. Analyses used custom scripts in Igor Pro 9 (WaveMetrics) and Python.

Spike times were aligned to the visual stimulus and converted into peri-stimulus time histograms (PSTHs). Unless stated otherwise, PSTHs were calculated using 25-ms bins for response quantification and 50-ms bins for population heatmaps, with firing rates expressed in spikes/s. Heatmaps were normalised to each cell’s maximum response for visualisation, whereas quantitative analyses used the underlying spike counts or firing rates. For paired control--drug heatmaps, the normalisation used each cell’s maximum across both conditions; population firing-rate traces are shown in absolute Hz.

For the *S. canicula* full-field population heatmap, one continuously firing cell was excluded, followed by the least responsive 17% of the remaining cells, ranked by total evoked spike counts across the six wavelength steps. The equivalent responsiveness exclusion was applied to the *S. stellaris* heatmap (dataset sizes in Table T1). The full *S. stellaris* population was used for polarity distributions. Other analyses applied their own inclusion criteria as described below.

##### Polarity index

Response polarity was quantified using a polarity index, PI = (ON − OFF)/(ON + OFF), where ON and OFF represent the evoked spike counts following light onset and offset, respectively. For the 480-nm full-field stimulus, these counts were measured over 1 s windows beginning 150 ms after each transition. The resulting index ranges from −1 (OFF) to +1 (ON). Cells with PI ≥ 0.5 were classified as ON, those with PI ≤ −0.5 as OFF, and the remainder as mixed ON--OFF. For population heatmaps, unless otherwise indicated, cells were sorted continuously by their control polarity index, preserving the same ordering across corresponding stimuli and pharmacological conditions.

For paired pharmacology datasets, the same inclusion mask was applied in control and drug conditions. Continuously firing cells were excluded from the AP4 and combined AP4/disinhibition datasets, and one technically unsuccessful recording was excluded from the disinhibition dataset (sample sizes in Table T1). The full-field heatmap responsiveness exclusion was not applied to these paired datasets.

For receptive-field polarity assignments, see Receptive-field mapping below.

#### Electrical footprint reconstruction and analysis

Electrical images (EIs) were reconstructed by spike-triggered averaging of extracellular voltage signals across the 4,096-electrode array. Each sorted unit yielded a 64 × 64 × 50 spatiotemporal waveform, sampled at approximately 17.85 kHz, with an electrode pitch of 42 µm. *S. canicula* and *S. stellaris* retinas were analysed separately (sample sizes in Table T1). For each unit, we identified the largest negative extracellular voltage peak across the array and used its electrode location as the reference for subsequent spatial analyses.

##### Axon reconstruction and conduction velocity

Candidate axonal trajectories were identified from spatially extended electrical signals, followed by independent assessment of propagation timing. For each cell, the negative-trough amplitude map was background-corrected by subtracting its median amplitude and 1.5 times its robust standard deviation. Negative values were set to zero, and the image was spatially smoothed using a 3 × 3 weighted averaging filter. To identify both strong and weaker axonal signals, candidate trajectories were extracted using strict (2.5 MAD or 3% of peak amplitude) and permissive (1.2 MAD or 1%) detection thresholds. Thresholded images were reduced to one-electrode-wide skeletons using Zhang--Suen thinning. Candidate axonal trajectories were traced along spatially continuous electrical signals, allowing curved paths. The trajectories identified using the two thresholds were compared, retaining the longer path where consistent propagation timing supported its extension. Next, propagation was assessed by extracting the negative waveform trough time at each electrode along the reconstructed trajectory. Electrodes were retained if their trough amplitude exceeded the greater of the local background plus 3.5 MAD or 3.5% of the cell’s maximum amplitude. Trough times within the first or last two waveform samples were excluded to avoid truncated peaks. Cumulative distance was calculated along the curved trajectory, and trough time was linearly regressed against distance. Accepted paths required at least six valid electrodes, a length of at least 12 electrode pitches, a trough-time range of at least three samples, a Pearson correlation coefficient r ≥ 0.72, a regression slope of 0.12--2.7 samples per electrode pitch, and detectable electrical activity along at least 48% of the trajectory. Together, these criteria allowed weak but spatially supported trajectories to be recovered while excluding paths with insufficient signal or inconsistent propagation timing. Conduction velocity was then calculated from the fitted propagation delay and the cumulative path distance, and expressed in m/s. This deliberately conservative analysis identified 155 ON and 105 OFF timing-supported trajectories across the three *S. canicula* retinas. Notably, these numbers likely underestimate the true prevalence of axons, as our detection criteria prioritised reliable path reconstruction and conduction velocity estimates rather than identifying all axon-bearing cells.

##### Spatial amplitude modulation along axons

To quantify the spatially discontinuous appearance of some propagating signals, interpreted as saltatory conduction, we measured changes in extracellular spike amplitude along reconstructed trajectories. Waveform amplitudes were sampled at the expected propagation time, using either the fitted conduction delay or the local waveform trough. At each position, the negative signal amplitude was measured relative to the pre-spike baseline, producing a one-dimensional amplitude profile. A local amplitude envelope was obtained by smoothing this profile over seven positions with triangular weighting. Spatial modulation was quantified as the summed absolute deviations from this envelope, normalised by the summed envelope amplitude. This yielded a dimensionless spatial amplitude modulation index (M), bounded below by zero, with higher values indicating more spatially discontinuous, saltatory-like signals and lower values indicating more continuous propagation.

##### Electrical footprint size

The compact electrical footprint of each cell was defined as the contiguous region surrounding its largest negative voltage peak in which amplitudes exceeded 50% of the cell’s maximum, using eight-connected components. Footprint size was expressed as the equivalent circular diameter, converted to µm using the 42-µm electrode pitch.

To compare complete spatial profiles, individual amplitude maps were normalised to their maximum and aligned to their electrical peaks. Mean two-dimensional footprints and cross-sectional amplitude profiles were calculated separately for ON and OFF cells, with 95% confidence intervals across cells. These analyses used the full, unthresholded amplitude maps.

##### Spatial segregation of ON and OFF signals

To test whether ON and OFF electrical signals were spatially segregated, we calculated the proportion of cells whose nearest electrical peak belonged to another cell of the same polarity. Significance was assessed by randomly permuting ON and OFF identities within each retina while preserving the recorded positions and numbers of cells in each class.

We additionally examined whether putative axonal trajectories preferentially shared spatial corridors with cells of the same polarity. Two trajectories were considered overlapping when at least five positions along each lay within 1.5 electrode pitches of the other. The proportion of overlapping pairs with matching polarity was compared with null distributions generated by shuffling cell identities within each retina while keeping trajectory geometries fixed. For both analyses, 1,000 permutations were performed independently within each retina. Pooled observed and shuffled fractions were weighted by the number of cells or overlapping axonal pairs per retina, respectively. One-sided permutation P values were calculated using a plus-one correction.

##### Electrical activity movie

Supplementary Movie M1 was generated from the example recording shown in Fig. 1D,E (*S. canicula*) by matching spike times from 260 sorted units to the electrode positions of their electrical image maxima on the 64 × 64 array. Spikes were displayed as transient black markers and accompanied by audible clicks, synchronised with the population spike histogram (3-ms bins), experimental stimulus sequence and a moving time cursor. The movie covers 274--338 s of acquisition time and was exported from Igor Pro at 30 frames/s with a playback speed of 2× real time. Marker persistence was used for visualisation only.

#### Spectral responses, sparseness and temporal precision

##### Spectral responses

Catshark spectral sensitivity was quantified from responses to full-field flashes at 630, 560, 505, 480, 420 and 360 nm. For each wavelength, spikes were counted during the first 500 ms following light onset and offset, averaged across ten stimulus repetitions. Individual spectral response profiles were normalised to their maximum before averaging across cells. The theoretical Rh1 spectral sensitivity was calculated using a Govardovskii visual pigment template (*147*) at λ_max_ = 496 nm and subjected to a 1.5-log-unit transformation (*143*).

##### Temporal and spectral variance decomposition

To quantify the relative contributions of response kinetics and stimulus wavelength to retinal response variance, we decomposed responses to the six wavelength steps into temporal, spectral and temporal × spectral interaction components. The variance attributable to each component was expressed as a percentage of total response variance, and temporal and spectral contributions were compared within recordings.

##### Spontaneous firing

Baseline activity was quantified during the initial 2 s of the 630-nm stimulus, when the retina was unresponsive to light, across ten repetitions (20 s total). Firing rates were expressed in Hz, including cells that produced no spikes. This analysis included all classified cells (Table T1), without the responsiveness filter applied to other population analyses.

##### Light-evoked spike counts

For this and the following analyses of response reliability and spike timing, we used 480-nm full-field flashes, close to the peak spectral sensitivity of shark rods. Spike counts were measured during the first 500 ms following each cell’s preferred light transition and averaged across ten repetitions, including trials without spikes. Distributions were expressed as percentages of cells in each polarity group.

##### Response reliability

Reliability was quantified as the fraction of ten repetitions in which a cell generated at least one spike within the same 500-ms response window.

##### First-spike timing

First-spike latency was measured from the preferred light transition to the first spike in each responding trial. Temporal jitter was quantified as the median absolute deviation of first-spike latencies across repetitions. Only cells responding in at least seven of ten repetitions were included.

##### Population decoding

To quantify how reliably RGC populations detected and timed light transitions, we used leave-one-out decoding, training on nine stimulus repetitions and testing on a held-out repetition. For each cell, spike counts were binned at 2 ms resolution and smoothed with a Gaussian kernel (20 ms SD) to construct an evoked-response template. The likelihood of held-out spike trains was evaluated against this template and the cell’s baseline firing rate.

Populations of 1, 2, 3, 4, 5, 10, 20 and 50 cells were randomly sampled without replacement within recordings, separately for ON and OFF cells. Candidate transition times were evaluated at 2 ms intervals within ±750 ms of the actual transition. Detection was defined relative to the 95th percentile of scores obtained during non-event periods. Temporal accuracy was quantified as the absolute difference between estimated and actual transition times. Results were summarised across recordings, with 95% confidence intervals obtained by bootstrapping recordings.

#### Temporal and contrast coding

##### Response latency

Response timing was quantified from the cumulative distribution of spike times following each cell’s preferred luminance transition. T10, T20 and T50 denote the times at which 10%, 20% and 50% of the accumulated spikes occurred, respectively, calculated by linear interpolation between spike times. For the achromatic chirp stimulus, T20 was calculated over 150--1,150 ms after each transition, requiring at least five spikes across three repetitions and responses in at least two repetitions. ON and OFF response heatmaps were sorted independently by T20. For pharmacological comparisons, T10, T20 and T50 were calculated from full-field responses over 0--1,150 ms after each transition, requiring at least five spikes across ten repetitions and responses in at least two repetitions. Cells were matched between control and drug conditions.

##### Temporal signal-to-noise ratio

Temporal SNR was calculated from the 1 s response following the relevant luminance transition, using 25 ms bins. Signal variance was defined as the variance over time of the trial-averaged spike counts, and noise variance as the mean squared deviation of individual trials from that average. Their ratio provided a dimensionless temporal SNR. Cells failing the latency inclusion criteria were excluded from this comparison.

##### Temporal dimensionality

To quantify response diversity, individual 1 s ON or OFF response profiles were represented by 40 temporal bins and normalised to unit integrated response. Within each recording and polarity group, temporal covariance was calculated across cells. Effective dimensionality was quantified as the squared sum of the covariance eigenvalues divided by the sum of their squares. At least five eligible cells were required per group. Higher values indicate a larger number of independently varying temporal response patterns.

##### Temporal-frequency sensitivity

Frequency responses were quantified from the 30-s sinusoidal frequency chirp using 13 bands defined by the stimulus frequency sweep (centre frequencies 0.5--7.7 Hz, in 0.6-Hz increments). Each cell’s central response frequency was calculated as the spike-count-weighted mean across these bands.

For heatmap sorting, we identified the highest frequency at which each cell responded reliably. Responses were evaluated in overlapping 1.5 s windows advancing in 500 ms steps, requiring at least three spikes across repetitions and activity in at least two of three repetitions. Cells were sorted by their last qualifying window.

##### Contrast recruitment

Contrast responses were quantified from the increasing-contrast chirp using spike counts per stimulus cycle. Each cell’s response was referenced to its own maximum, and contrast recruitment was defined as the first three-cycle window in which at least two cycles exceeded 35% of the maximal response, subject to a minimum of 0.1 spikes per cycle. The corresponding Michelson contrast was obtained from the measured stimulus calibration.

For population heatmaps, cells were sorted by their first recruited contrast cycle. Contrast-response curves were additionally normalised to each cell’s maximum after subtraction of the initial low-contrast baseline. ON and OFF differences were evaluated using recording-level medians, including only recordings with sufficient cells in both populations.

##### Baseline-referenced contrast detection and response kinetics

For each cell, spike counts in the first three 1-s cycles of the contrast chirp across three repetitions (nine observations) defined a threshold of mean + 2 population SD. Detection was defined as the first of two consecutive subsequent cycles with trial-averaged spike counts strictly exceeding that threshold. Cells never meeting this criterion were excluded from the detection-threshold comparison. Medians were calculated for each recording and polarity, requiring at least five detected cells per polarity. The initial cycle includes an OFF-biased transient, so this measure is relative to initial low-contrast activity rather than a strictly unstimulated baseline; the ON--OFF difference is sensitive to the baseline definition. For the contrast-kinetics analysis (Fig. S3M,N), spike times were aligned to individual 1-Hz stimulus cycles and binned at 20 ms, with OFF responses shifted by half a cycle. Responses were compared between low (10--38%, ten cycles) and high (85--98%, three cycles) contrast, requiring at least 12 spikes per cell in each contrast range. Spike-count profiles summed across cycles and repetitions were circularly smoothed using a Gaussian kernel (16 ms SD). For each polarity, we selected a fixed late-phase window (ON, 0.36--0.52 s; OFF, 0.50--0.66 s after phase shifting), and quantified the fraction of the total smoothed spike count falling in this window, without baseline subtraction. These windows and contrast ranges were selected exploratorily. Differences in late response fraction (high minus low contrast, in percentage points) were calculated within individual cells and summarised by their median within each recording. Only recordings with at least five cells and at least three eligible cells in each polarity were included. For visualisation, responses from eligible cells were averaged and peak-normalised within each recording, then averaged across recordings and peak-normalised again.

#### Spatial receptive fields and direction selectivity

##### Receptive-field mapping

Spatial receptive fields (RFs) were estimated from responses to binary spatiotemporal white-noise stimulation. Spike-triggered averages (STAs) were calculated from a compact 100 × 100 pixel representation of the stimulus (36 µm per pixel), removing redundant display pixels without changing the stimulus field. For each cell, stimulus frames were averaged around recorded spikes to generate a spatiotemporal STA kernel spanning 6 s before and 2 s after the spike, sampled at 50 ms intervals. RF quality was quantified from Gaussian-smoothed STA kernels (σ = 5 bins/pixels across temporal and spatial dimensions) as the ratio between the maximum and median temporal variance across spatial locations. Cells with a quality index of at least 10 were retained for subsequent analysis. For spatial RF characterisation, STA kernels were centred on the location of maximal temporal variance and processed using a covariance-based dimensionality reduction procedure. The STA was normalised by the cell’s spike count, and the mean stimulus intensity (0.5) was subtracted, giving contrast values. We then subtracted each pixel’s temporal mean and arranged the STA as a time × pixel matrix. A singular value decomposition of this matrix gave the dominant spatial component (first right singular vector). The pixel with the largest absolute loading on this component was taken as the RF reference pixel. The spatial RF map was the covariance over time between each pixel’s STA time course and the reference pixel’s time course. To quantify RF shape, each spatial RF map was resampled onto a polar grid centred on the reference pixel and averaged in 10° angular bins, yielding 36 radial profiles. For the centre, the positive part of the map was normalised to its global maximum, and the centre extent in each direction was defined as the integral of this normalised profile along the radius (an equivalent radius: the extent of a rectangular profile of equal peak and area). The surround extent was computed in the same way from the negative part of the map, normalised to its global minimum. RF centre area was estimated from the radial outline using a polygon approximation based on adjacent triangular sectors, with spatial coordinates expressed in micrometres. RF diameter was defined as the diameter of a circle of equivalent area, rather than as a Gaussian-fit width. Response polarity was determined independently from temporal STAs by identifying significant extrema in Gaussian-smoothed, baseline-subtracted temporal profiles. Cells were classified as ON or OFF according to the sign of the last significant extremum preceding the spike. Polarity assignments were independently assessed using responses to full-field flashes, by comparing baseline-adjusted firing rates following light onset and offset.

#### Direction selectivity

For each of the eight directions of motion, spaced at 45° intervals, spikes were counted in fixed response windows relative to the start of each presentation. Upon visual inspection, the ON window was set at 1.4 -- 2.2 s and the OFF window at 2.6 -- 4.0 s. Counts were taken from the window corresponding to the cell’s response polarity, with spikes from both windows included for the mixed ON--OFF cells. For direction-selectivity analysis, spike counts were averaged across repeats for each direction. The preferred direction (PD) was the presented direction eliciting the largest mean spike count. The null direction (ND) was the direction 180° opposite to PD. The direction-selectivity index (DSI) was calculated as follows, where *R*_*PD*_ and *R*_*ND*_ are the mean in-window spike counts for the preferred and null directions, respectively.

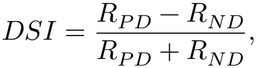

To test for statistical significance of the putative direction-selective RGCs, 1,000 surrogates were generated for each cell by assigning spikes randomly to the eight directions within each repeat, but with the total number of spikes per simulated repeat respecting the cell’s rounded mean in-window spike count.

RGCs were automatically classified as direction-selective if their DSI was ≥ 0.35 and fewer than 5% of surrogate DSIs exceeded the observed value. For the DSI histograms and pairwise preferred-angle analysis (Fig. 4I,J), we included an additional set of RGCs with DSI above 0.35, vector strength > 0.16, fewer than 13% of surrogate DSIs exceeding the observed value and more than 40 in-window spikes across directions and repeats.

Preferred angles and vector strengths were calculated using PyCircStat (*148*) as the circular mean and resultant vector length, respectively. For the pairwise angular analysis (Fig. 4I,J), we calculated the minimum circular separation between preferred angles for all pairs of DS RGCs of the same polarity within each recording. Separations were pooled across recordings and the binned percentages were smoothed with a one-dimensional Gaussian filter (σ = 0.6 bins).

#### Pharmacological response analysis of DS

DSI and DS classification were determined separately in control and disinhibition conditions, using the automated criterion and re-estimating preferred and null directions in each condition. Cells classified as DS in control that met the response-peak criterion in both conditions (Table T1) were compared across conditions using a two-sided Wilcoxon signed-rank test (Fig. 4L).

For the evoked spike-count analysis (Fig. 4M), we included RGCs classified as DS in control alone. Their preferred and null directions were defined in control and held fixed across conditions. Two-sided Wilcoxon signed-rank tests, Bonferroni-corrected across the four comparisons (preferred versus null direction within each condition and control versus disinhibition for each direction), were used to test significance (Table T1).

Control and drug recordings were matched by original recording code and cell identifier, and cells retained their control-defined polarity except where changes in polarity were explicitly quantified. Baseline firing rates were calculated from the first 4 s of the full-field wavelength-step sequence. Evoked rates were calculated over the entire 2-s 480-nm response phase (12--14 s for ON, 14--16 s for OFF), without baseline subtraction. Cells losing responses remained in matched heatmaps and firing-rate comparisons; latency and recruitment comparisons required measurable responses in both conditions. Frequency and relative contrast recruitment were quantified as described above for each condition.

#### Cross-species retinal response comparisons

To place catshark retinal output within a broader vertebrate context, we compared retinal responses from *S. canicula, S. stellaris*, zebrafish, *Xenopus*, chicken and mouse. Stimulus and recording conditions varied across datasets (Supplementary Table T2), partly reflecting the availability of published data. In particular, the relatively short luminance steps in the mouse dataset constrained comparisons to the first 500 ms following light onset and offset. Each cell’s response was thus represented by twenty 50 ms bins (ten per transition), with firing rates expressed in Hz. Cells with zero temporal variance were excluded. For mouse RGCs, the largest available receptive-field-centred spot was used (>1.2 mm diameter), approximating full-field stimulation at the level of individual cells.

To balance species contributions, 174 cells were analysed per species (1,044 cells in total), corresponding to the maximum available zebrafish sample size. Larger datasets were randomly subsampled. For mouse, sampling was balanced across 47 annotated functional RGC types, with three or four cells selected per type to minimise biases from unequal representation of cell classes.

To compare response organisation independently of absolute firing rates, each cell’s 20-bin response profile was z-normalised across time. A common PCA was fitted to these profiles. Reducing the contribution of each catshark species to 87 cells, thereby matching their combined representation to that of each other species, did not appreciably alter the organisation of the PCA space. We therefore retained equal sampling across species.

To assess how faithfully the two-dimensional projection represented individual populations, we quantified the variance captured by the first two common principal components relative to the total variance around each population’s own centroid (Fig. S1B). This fraction varied across populations, with the highest values in catsharks and mouse. Pairwise population similarities (Fig. 1I) were therefore quantified independently of the PCA representation, using multivariate energy distances between the original z-normalised 20-bin response profiles (see below).

The two dLGN populations were subsequently included alongside the six retinal populations in a joint principal coordinate analysis (PCoA). The square roots of their pairwise squared energy distances were used to construct an eight-population distance matrix, from which principal coordinates were obtained by eigendecomposition of the double-centred squared distance matrix.

Given the differences in experimental conditions, these analyses were intended primarily to contextualise the organisation of catshark retinal output rather than to exhaustively characterise interspecies differences or establish their underlying determinants.

##### Population spike counts

Absolute evoked spike counts were calculated for each cell over the combined 1 s ON/OFF response window, using the original, non-normalised responses.

##### Population similarity

Dissimilarity between neuronal populations was quantified using squared multivariate energy distance (E^2^), calculated as twice the mean Euclidean distance between cells from different populations minus the two mean within-population distances, including self-pairs. All distances were calculated in the original 20-dimensional z-normalised response space. For visualisation, E^2^ was converted to a similarity index, 1/(1 + E^2^), ranging from zero in the limit of increasingly dissimilar populations to one for identical response distributions. Sampling uncertainty for pairwise distances, similarities and their contrasts was estimated using 1,000 cell-level bootstrap resamples, with shared resampling of populations entering multiple comparisons. Confidence intervals were defined by the 2.5th and 97.5th percentiles of the bootstrap distributions. The association between retinal response similarity and light ecology was assessed using an exploratory exact permutation test across all 15 possible species-label allocations, without correction for phylogenetic relatedness.

##### Response polarity, timing and transience

Three additional measures were calculated from the original response profiles to characterise the PCA space. Polarity was defined as (ON − OFF)/(ON + OFF), using the mean responses in the respective 500 ms windows. Response timing was defined as the centre of the highest-response 50 ms bin within the dominant ON or OFF epoch. Transience was calculated as the natural logarithm of the ratio between peak and mean firing rate within that dominant epoch.

##### Laboratory mouse and grass mouse comparisons

Published dorsal lateral geniculate nucleus (dLGN) responses from laboratory mice (Mus) and diurnal grass mice (Rhabdomys) were processed identically and projected into the previously established retinal PCA space without refitting its components. These downstream visual responses were analysed separately from the retinal datasets.

The mouse RGC and dLGN reference datasets were supplied directly by the authors of the respective studies. Recording and stimulus conditions are summarised in Supplementary Table T2.

#### Single-cell transcriptomics and cross-species neuronal identity

We reanalysed the annotated Seurat object from the published single-nucleus RNA-sequencing atlas of the *Scyliorhinus canicula* retina (*46*), available through Gene Expression Omnibus (*149*) (GEO) under accession number GSE282457. The source atlas comprised 17,438 nuclei from three specimens after quality control and doublet screening in the original study. We used atlas-derived cell-class annotations to select BCs, ACs and RGCs for separate analyses. Specimen identity was used as the batch variable and RNA counts were normalised to a total of 10,000 counts per nucleus and transformed as log(1+x) using the Seurat method LogNormalize. Throughout the clustering approaches, we examined the contribution of individual specimens to each cluster to assess residual specimen-associated structure and compared the distributions of detected genes across clusters to identify any potentially atypical transcriptional complexity.

##### Bipolar cells

We integrated samples in Seurat (v4.3.0) using anchors identified by canonical correlation analysis (*150*) (30 dimensions, k_anchor_ = 5). We performed PCA on the integrated assay and used the first 20 principal components to construct a shared nearest-neighbour (SNN) graph and compute a UMAP embedding. We clustered the SNN graph in Seurat at a resolution of 0.5 and used Infomap (*151*) on the same graph to assess finer subdivisions. The final BC dataset comprised 766 nuclei in 10 transcriptomic clusters.

##### Retinal ganglion cells

We selected 2,000 highly variable genes using the variance-stabilising transformation method, and scaled expression values before computing 20 principal components. We corrected the principal components for specimen identity using Harmony (*152*) and used all 20 corrected dimensions to construct an SNN graph and compute a UMAP embedding. Initial Seurat clustering at a resolution of 1.2 yielded 12 clusters. We used the Infomap partition of the same graph as the final RGC annotation, yielding 16 transcriptomic clusters from 625 nuclei.

For both cell classes, we applied Infomap to the weighted, undirected SNN graph using the R package igraph (*153*), with 100 partitioning trials per graph.

##### Amacrine cells

We followed the RGC clustering protocol described above but retained the Seurat cluster assignments as the final catshark AC annotations for cross-species alignment (Fig. S8C). The final dataset comprised 16 transcriptomic clusters, with up to 100 nuclei per cluster included in cross-species alignment.

#### Hierarchical clustering of bipolar cell expression profiles

For each of the 10 final BC clusters, we averaged normalised RNA counts across nuclei before applying a log(1+x) transformation to the cluster means. We retained genes with a mean transformed expression greater than 0.1 and a coefficient of variation of at least 0.1 across clusters. We hierarchically clustered the resulting expression profiles using Pearson correlation distance (1-r) and average linkage. Branch support was estimated by multiscale bootstrap resampling of genes using the R package pvclust (*154*). We annotated dendrogram nodes according to their approximately unbiased (AU) support values (Fig. 6G).

#### Cross-species transcriptomic alignment

We compared catshark BCs and RGCs with the corresponding cell classes from published mouse (*Mus musculus*) and sea lamprey (*Petromyzon marinus*) retina single-cell RNA-sequencing datasets (*81, 82, 155*). The mouse references comprised 15 annotated BC types and 45 RGC types (C1--C45) as described previously (*81, 155*). We compared catshark ACs with mouse ACs from Ref. (*156*), retaining the 3,817 cells with published cell-level orthotype assignments from Ref. (*7*), representing all 42 AC orthotypes.

We aligned the datasets using SAMap (*80*), with separate integrations for each cell class and species pair. We supplied RNA count matrices as AnnData (.h5ad) files (*157*) and initialised the alignments with a precomputed gene-homology graph (*7*). To ameliorate differences in representation among species and annotated groups, we randomly subsampled each group to a maximum of 100 nuclei per species and performed four SAMap runs per comparison. The results remained robust for different random seeds and numbers of included cells per run (45--100 tested). We calculated the mean alignment score across the runs (Fig. 6D,I, Fig. S6F,H, Fig. S8E) and used a single alignment for the UMAPs (Fig. 6C,H, Fig. S6E,G, Fig. S8D).

#### In silico rod bipolar cell exclusion and GO enrichment

To assess the cross-species mapping of the shark rod bipolar cell, we reran SAMap alignment after withholding the mouse RBC cluster (Fig. 8C). For each iteration within each condition, we extracted gene pairs for the shark RBC -- mouse RBC mapping (control condition) and pooled gene pairs for the shark RBC -- mouse BC-5t, BC-5i and BC-5X mappings (withheld condition). For each condition, we retained pairs detected in at least one iteration and compiled a list of unique mouse genes. A mouse gene was classified as shared if it appeared in both conditions, even if it paired with different shark genes, because the comparison is performed in mouse gene space. The remaining genes formed the two condition-specific lists.

We tested each condition-specific list separately for over-representation of Gene Ontology (*158, 159*) (GO) Biological Process terms using enrichGO in ClusterProfiler (*160*). Both tests used all RNA features in the original mouse BC dataset as the starting background. Mouse gene symbols were standardised and mapped to Entrez Gene identifiers using org.Mm.eg.db, and foreground genes were restricted to the annotated background. We tested gene sets of 5-500 genes, used Benjamini-Hochberg correction and set pvalueCutoff to 0.05 and qvalueCutoff to 0.20.

For visualisation (Fig. 8D), we display the 13 GO terms with the lowest adjusted P values in each condition. Within each mapping’s ranked gene-pair list, we rescaled pair positions linearly so that the first pair scored 1 and the last scored 0. If a mouse gene appeared in multiple pairs in the same SAMap output, we retained its highest score, considering all three type 5 mappings in the RBC-excluded condition. We averaged each gene’s score across the outputs for its condition, assigning zero wherever the gene was absent. Each bar shows the sum of these scores across the foreground mouse genes that contributed to the GO term. The ordered GO-term, gene and score data underlying Fig. 8D are provided in Supplementary Table T4.

### Electron microscopy and neuronal reconstruction

#### Tissue preparation and serial block-face electron microscopy

Small-spotted catshark hatchlings (3 months old) were euthanised with MS-222. Isolated, pressure-relieved eyecups were fixed in 4% glutaraldehyde in 0.1 M sodium cacodylate buffer (pH 7.3) for 3 h at room temperature. Retinal pieces from the temporal region were dissected and shipped to the University of Washington for serial block-face scanning electron microscopy (SBF-SEM). The tissue block was trimmed and mounted on a Zeiss SIGMA SBF-SEM microscope. Images were acquired at 6 × 6 × 60 nm voxel size, spanning 1,847 sections and a volume of 122.6 × 150.5 µm in the imaging plane and 110.8 µm along the sectioning axis (Fig. 7A).

#### Volume reconstruction and image analysis

EM micrographs were aligned and stitched by Scalable Minds, then loaded into webKnossos for manual skeletonisation of cell somata and processes. BC subtypes were assigned based on axon-terminal stratification, morphology and size, together with the presence or absence of a Landolt club and the tentative orthotype assignments described in Results (Fig. 7C). Synaptic contacts in the IPL were identified as ribbon synapses for BCs and conventional synapses for ribbon-less ACs. Long IPL processes without an identifiable soma in the volume but lacking synaptic vesicles were classified as RGC processes. Processes that could not be reliably assigned because of truncation or insufficient resolution were designated unknown.

Cell skeletons, synapse locations and partner annotations were exported from webKnossos as .nml files and analysed and visualised using custom Python scripts. Supplementary Movies M2--M4 show rotating three-dimensional views of these reconstructions.

#### Quantification of neuronal morphology and connectivity

Reconstructed skeleton and annotation coordinates were rotated by 1.8° about an axis parallel to Z to correct global tilt relative to the IPL reference boundaries. No local curvature correction was applied. The inner and outer boundaries of the inner plexiform layer (IPL) were defined by the mean Y-coordinate of four manually annotated landmarks at each boundary in webKnossos. Depth was normalised linearly to the full IPL thickness and displayed 0-100% from the inner to the outer boundary. The five IPL strata were then defined as equal-depth subdivisions. To calculate morphological stratification, consecutive skeleton nodes on the same Z section were represented by a single point at their mean (X,Y,Z) position. For each cell, we counted these points in equal-width depth bins and divided by its total number of IPL points. The resulting profiles summed to one per cell and were then averaged with equal weight across cells (Fig. 7E,F,M, Fig. 8L). For synaptic profiles, we counted annotations in each depth bin for each cell, averaging counts across cells to obtain the mean number of annotated contacts per cell per bin (Fig. 7F,M, Fig. 8M). We used 20 depth bins for the AC profiles and 30 for the BC and RGC profiles, joining the bin centres without any smoothing. For the IPAC, synaptic annotations beyond the outer IPL boundary were pooled by category into a single bin (Fig. 9G). Rod convergence was measured for the representative bipolar cells illustrated in Fig. 7C, rather than for all reconstructed cells.

##### A17-like connectivity analysis

Connectivity was quantified for 16 reconstructed A17-like ACs, comprising three complete and 13 truncated reconstructions. Output synapse counts onto RBCs, ON CBCs, Acs and RGCs were expressed as fractions of each cell’s total annotated output synapses. PCA was performed on the mean-centred fractions without additional scaling (Fig. S9G). Clustering was performed in the full four-dimensional feature space using Euclidean k-means, with solutions for two, three and four clusters evaluated using silhouette scores. The analysis was repeated excluding complete reconstructions to assess the influence of reconstruction completeness. The resulting groups are interpreted as connectivity groups rather than necessarily distinct cell types.

#### Immunohistochemistry and optic nerve backfills

##### Backfills

Eyes were enucleated with 1--2 mm of optic nerve attached, the cornea was removed, and the eyecup was placed in oxygenated shark Ringer’s solution at room temperature. Crystals of tetramethylrhodamine-conjugated dextran (3 kDa; Thermo Fisher, D3308) were formed on the tip of a borosilicate glass micropipette. The bath solution was removed, the optic nerve stump was blotted dry, and the pipette tip was inserted into the nerve and held in place until the crystal had dissolved. Eyes were then transferred to 500 mL of oxygenated Ringer’s solution in a sealed container and incubated in darkness at 12 °C for 14 h to allow retrograde transport of the dye. Tissue was fixed in 4% paraformaldehyde in shark Ringer’s solution for 6 h at 4 °C and washed three times for 15 min in PBS. Retinas were dissected from the eyecup, counterstained with DAPI (1:1000) in PBS containing 0.3% Triton X-100 for 1 h, flat-mounted ganglion cell side up and coverslipped with Aqua-Poly/Mount (Polysciences, 18606).

##### Immunohistochemistry – flatmounts

Retinas were fixed in 4% paraformaldehyde in shark Ringer’s solution for 30 min at 4 °C. For some experiments, tissues were blocked overnight at 4 °C in PBS containing 0.5% Triton X-100, 5% normal donkey serum (NDS) and 0.01% thimerosal to prevent microbial growth. Otherwise, tissues were permeabilised in PBS containing 0.5% Triton X-100 for 10 min at room temperature. Primary antibodies were applied in the same solution (with normal donkey serum (NDS) and 0.01% thimerosal if the tissues were blocked) for 4-5 days at 4 °C: rabbit anti-RBPMS (1:1,000; Thermo Fisher, PA5-31231), mouse anti-BRN3c (1:200; Santa Cruz Biotechnology, sc-81980), rabbit anti-GABA (1:200; Sigma, A2052, RRID: AB_477652), goat anti-ChAT (1:50; Chemicon, AB144P, RRID: AB_2079751), goat anti-Calretinin (1:500, R&D Systems, AF5065, RRID: AB_2068516) and mouse anti-TH (1:200, Sigma, MAB318, RRID: AB_2313764). Tissue was washed in PBS containing 0.5% Triton X-100 for 2 × 30 min and 2 × 15 min at room temperature, then incubated for 24 h at 4 °C in blocking solution or PBS containing 0.5% Triton X-100 containing DAPI (1:500) and secondary antibodies (all 1:500): donkey anti-mouse Alexa Fluor 568 (Invitrogen, A10037), donkey anti-rabbit Alexa Fluor 647 (Invitrogen, A-31573), donkey anti-rabbit CF568 (Sigma, SAB4600076), and donkey anti-goat DyLight650 (BETHYL, A50-207D5). Tissue was washed four times for 15 min and flat-mounted as described for backfilled retinas except that VECTASHIELD (Vector, H-1000) was used as the mounting medium in some experiments. Only RBPMS and DAPI channels are displayed in Fig. 2C.

##### Immunohistochemistry -- retinal cross-sections

Eyes were enucleated, and the resulting eyecups were fixed for 30 min in 4% paraformaldehyde prepared in shark Ringer’s solution. The eyecups were then cryoprotected by sequential immersion in 15% and 30% sucrose solutions. The following day, vertical retinal cryosections (30 µm thick) were cut using a cryostat (Leica CM1860 UV) and were dried on a hot plate for at least 40 min and stored at −20 °C until use. Sections were washed three times in phosphate-buffered saline (PBS) for 15 min per wash and blocked for 1 h in PBS containing 5% donkey serum and 0.5% Triton X-100. For some experiments, dissected eyecups were sectioned at 200 µm thickness by vibratome (Leica) after mounting the tissues in 2% agarose in PBS. Separate sets of sections were incubated overnight at 4 °C with either rabbit polyclonal anti-connexin 36 (Cx36) (1:500, Invitrogen, 51-6300) or rabbit polyclonal anti-protein kinase C alpha (PKCα) (1:500, Sigma-Aldrich, P4334), diluted in fresh blocking solution. TH, GABA and ChAT immunolabelling of retinal cross-sections was performed using the antibodies and dilutions specified above. After three 15 min washes in PBS, sections were incubated for 2 h at room temperature with Alexa Fluor 568-conjugated donkey anti-rabbit IgG (H+L) (1:500, Invitrogen, A10042, RRID: AB_2534017) diluted in fresh blocking solution or for 1 day at 4 °C in PBS containing DAPI and BODIPY (1:200, Invitrogen, C34556) with secondary antibodies. Sections were then washed three times for 15 min per wash and mounted in VECTASHIELD mounting media with or without nuclear DAPI stain.

##### Confocal imaging

Retinal sections were imaged with a confocal laser scanning microscope (Leica TCS SP8) at the Wolfson Centre for Biological Imaging (University of Sussex) using a 20× dry objective (HC PL APO CS2) and Leica LASX software. DAPI and Alexa Fluor 568 were excited at 405 and 561 nm and detected at 410--482 and 565--637 nm, respectively. Channels were acquired sequentially by line. Images were acquired at 1,024 × 1,024 pixels with a lateral pixel size of 0.568 × 0.568 µm, a scan speed of 400 Hz, line average of 2 and a pinhole setting of 1 Airy unit. Confocal image stacks were acquired on the same Leica SP8 confocal microscope using a 63×/1.40 NA oil-immersion objective (HC PL APO CS2). For backfilled retinas, DAPI and tetramethylrhodamine-dextran were excited at 405 and 561 nm and detected at 410--482 and 565--637 nm, respectively, at a voxel size of 0.48 × 0.48 × 0.30 µm with threefold line averaging. For immunolabelled retinas, DAPI, Alexa Fluor 568 (BRN3c), CF568, DyLight650, and Alexa Fluor 647 (RBPMS) were excited at 405, 561 and 633 nm and detected at 410--482, 565--637 and 649--719 nm, respectively, at a typical voxel size of 0.48 × 0.48 × 1.0 µm with twofold or fourfold line averaging. Contrast, brightness and pseudo-colour were adjusted for display in Fiji (NIH).

##### Image quantification

Optic nerve backfills and RBPMS labelling were performed in separate retinas to illustrate the distribution of RGC somata across retinal layers. For quantification of immunolabelling across retinal depth, images of retinal cross-sections were digitally straightened to align the retinal layers. Cx36-positive puncta were detected and their spatial distribution quantified as a function of retinal depth. For PKCα and TH labelling, fluorescence intensity was averaged along the tangential axis of each straightened section to obtain depth-dependent intensity profiles. For each marker, sections from one retina were analysed: five for PKCα (Fig. 8B), one for TH (Fig. 9F) and three for Cx36 (Fig. S8B).

### Statistics and reproducibility

Sample sizes were not statistically predetermined, and randomisation and blinding were not applied, given the exploratory nature of the study. Statistical tests, sample sizes, test statistics and exact P values are listed in Supplementary Table T1. Unless specified otherwise, standard Igor boxplots show the median, interquartile range and whiskers extending to the mean ± one SD; points represent the indicated analysis units. Significance is denoted by * P < 0.05, ** P < 0.01 and *** P < 0.001. Permutation tests for preferential same-polarity association and light-ecology grouping evaluated directional alternatives.

#### Use of artificial intelligence

ChatGPT (OpenAI) was used to assist with the development and debugging of analysis and visualisation code, and with editing the manuscript. The authors reviewed the resulting code and text and take full responsibility for the accuracy, integrity and scientific content of the work.

---

**Fig. S1.**
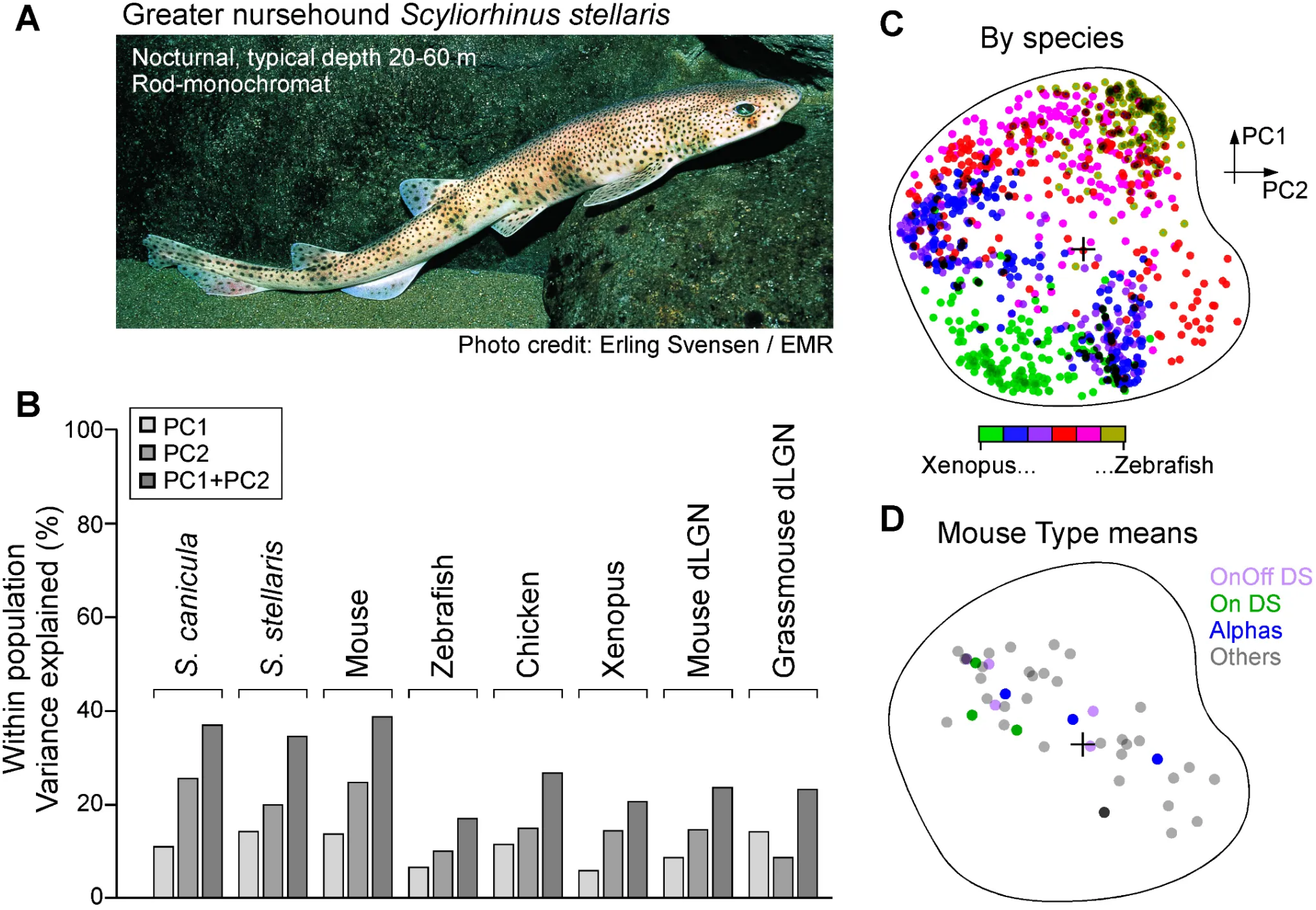
Related to Figure 1. **A**, Nursehound (*Scyliorhinus stellaris*; photograph: Erling Svensen / EMR). **B**, Within-population variance explained by PC1 and PC2 of the common retinal PCA, individually and combined (Methods). **C**, Joint PCA of all six retinal populations, coloured by species. **D**, Mean PCA positions of 47 mouse RGC types (3--4 cells/type); ON and ON--OFF direction-selective and alpha types highlighted.

**Fig. S2.**
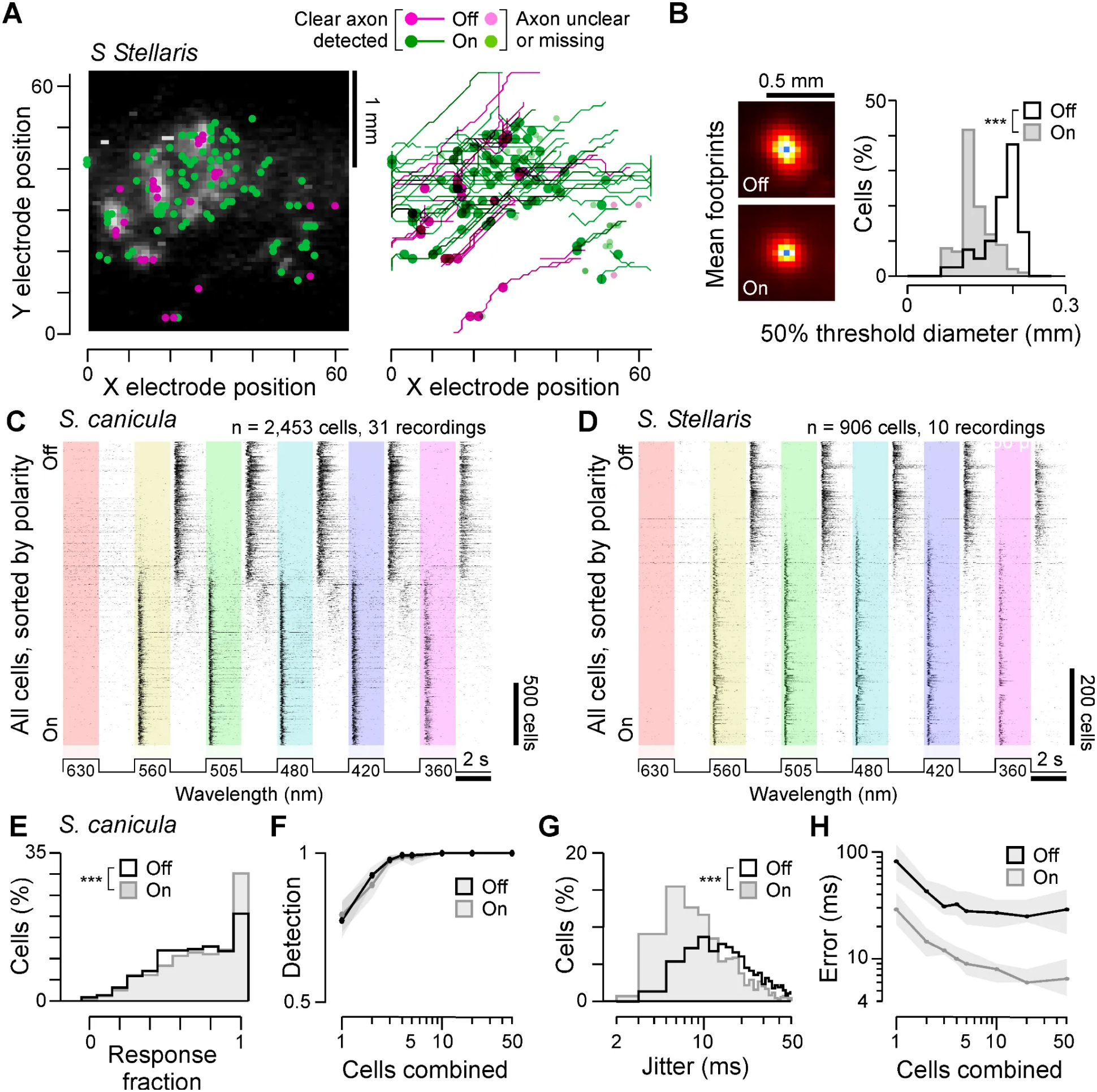
Related to Figure 2. **A,B**, *S. stellaris* electrical footprints and axonal trajectories (A) and peak-aligned mean footprints and 50%-threshold diameters (B; n = 164 units), as in Fig. 2E,G. **C,D**, Polarity-sorted responses to six wavelength steps in *S. canicula* (2,453 cells, 31 recordings) and *S. stellaris* (906 cells, ten recordings), respectively. **E**, Fraction of trials with ≥1 spike within 500 ms of preferred transition. **F**, Detection versus population size. **G**, First-spike jitter (median absolute deviation across trials). **H**, Temporal decoding error versus population size. E--H: *S. canicula*, 480-nm flashes (Methods). Shading, 95% confidence intervals (recording bootstrap); grey, ON; black, OFF. Statistics, Table T1.

**Fig. S3.**
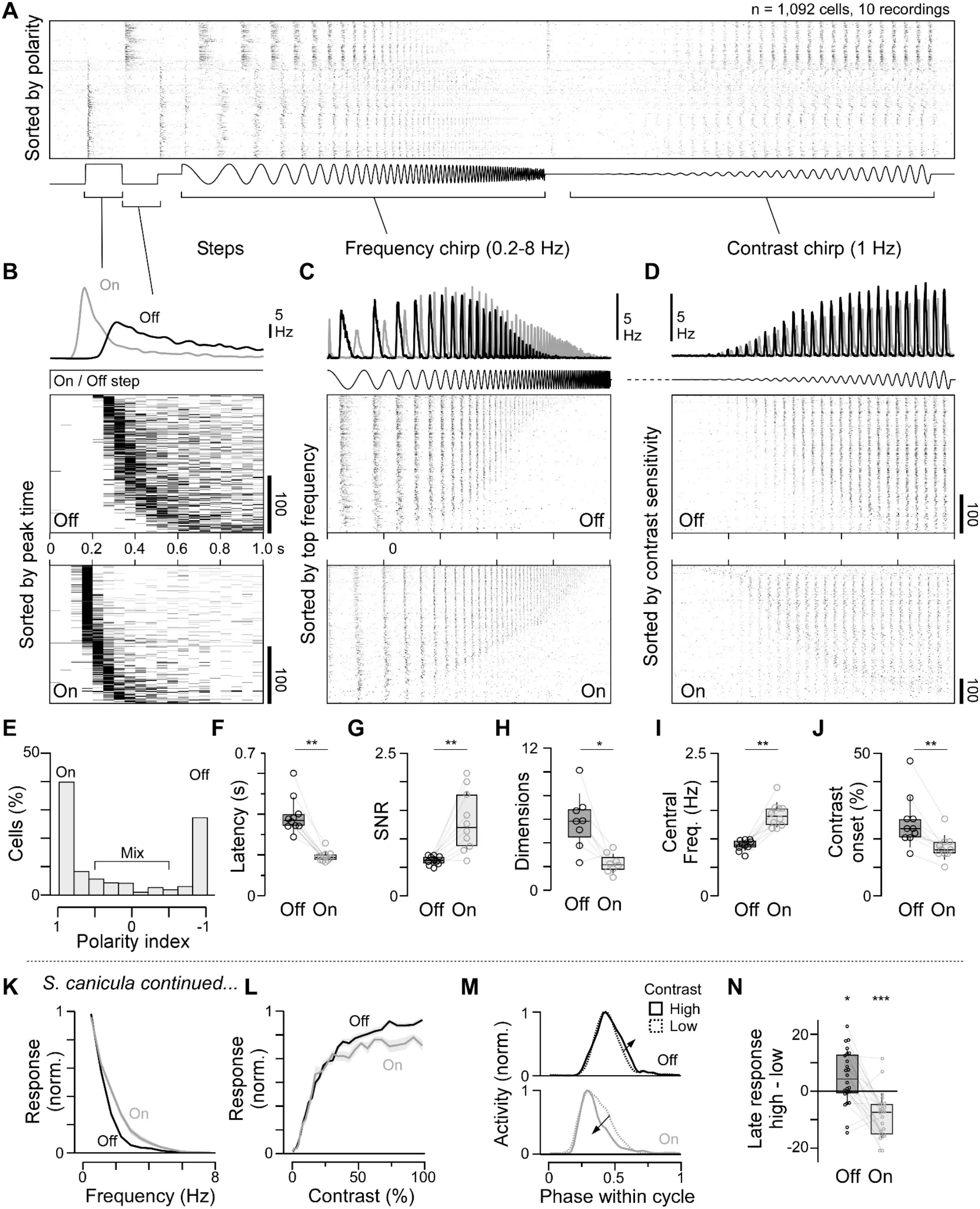
Related to Figure 3. **A--D**, *S. stellaris* responses as in Fig. 3A--D. **E**, Polarity indices (1,092 cells). **F--J**, As in Fig. 3F--J. **K,L**, *S. canicula* mean normalised frequency- and contrast-response curves, respectively. **M**, Phase-aligned ON/OFF responses at low (10--38%) and high (85--98%) contrast, normalised. **N**, Recording-level changes in late response fraction (high minus low contrast; percentage points). Statistics, Table T1.

**Fig. S4.**
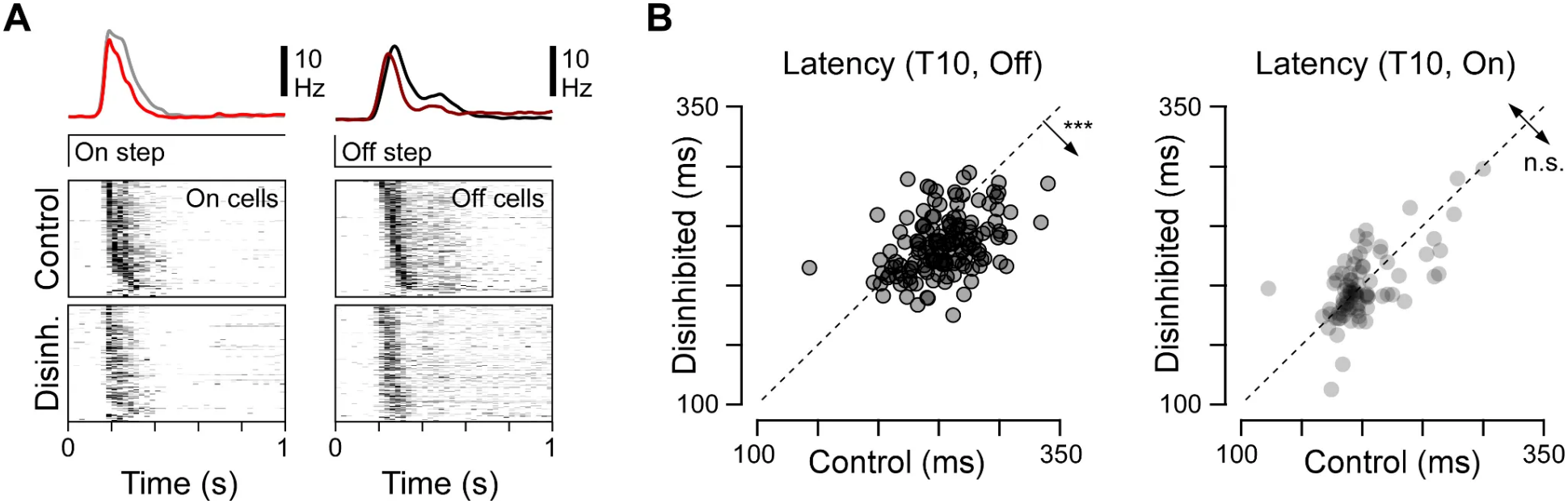
Related to Figure 4. **A**, ON/OFF step responses before and after inhibitory blockade (population means and heatmaps). **B**, Paired OFF/ON latencies (T10); dashed lines, equality. Statistics, Table T1.

**Fig. S5.**
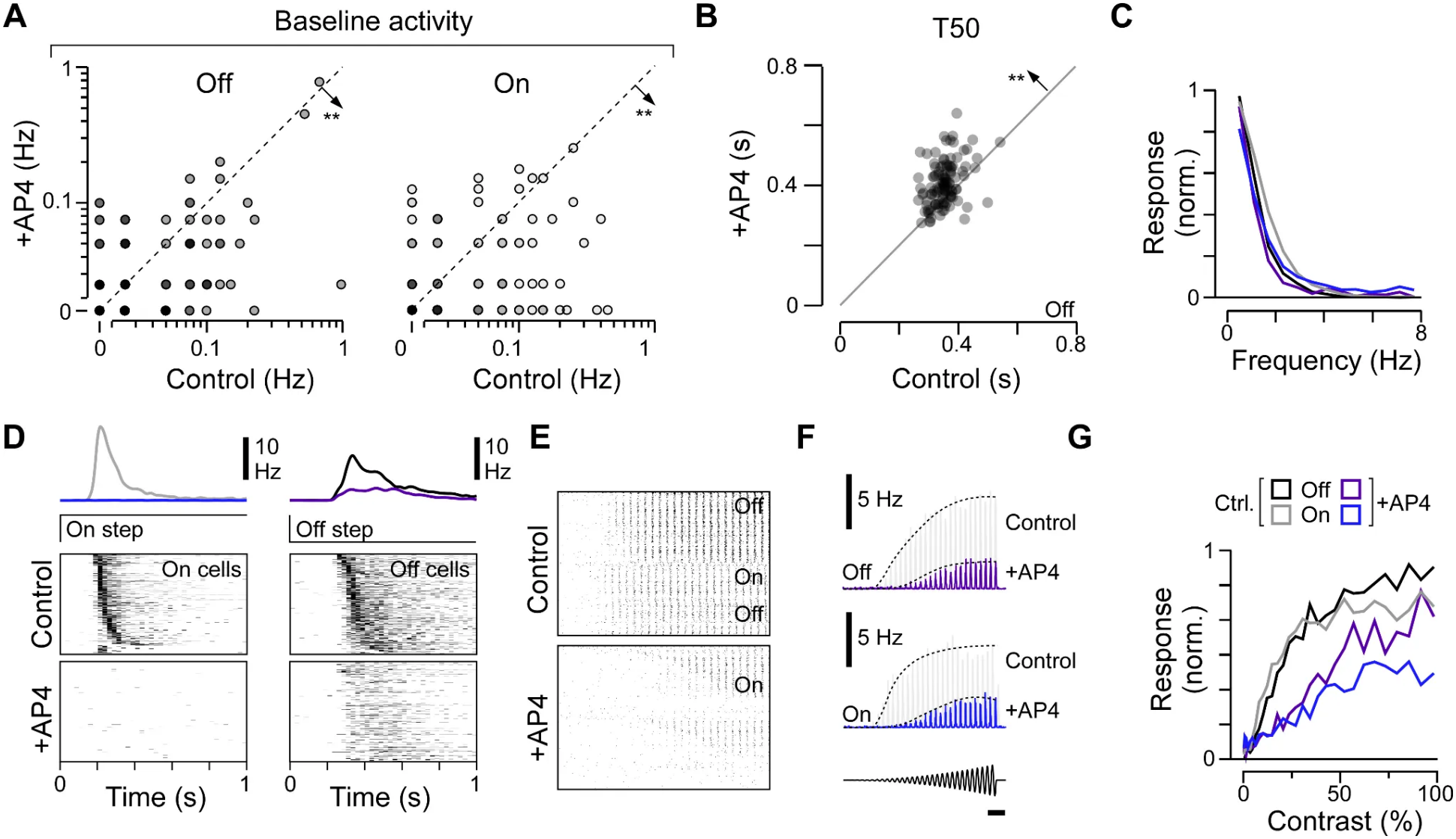
Related to Figure 5. A,B, Paired baseline firing rates (OFF/ON) and OFF response latencies (T50) before and after AP4, respectively. **C**, Normalised frequency responses. **D,E**, Step and contrast-chirp population responses before and after AP4, respectively. **F,G**, Mean contrast-chirp responses and normalised contrast-response curves in both conditions. Statistics, Table T1.

**Fig. S6.**
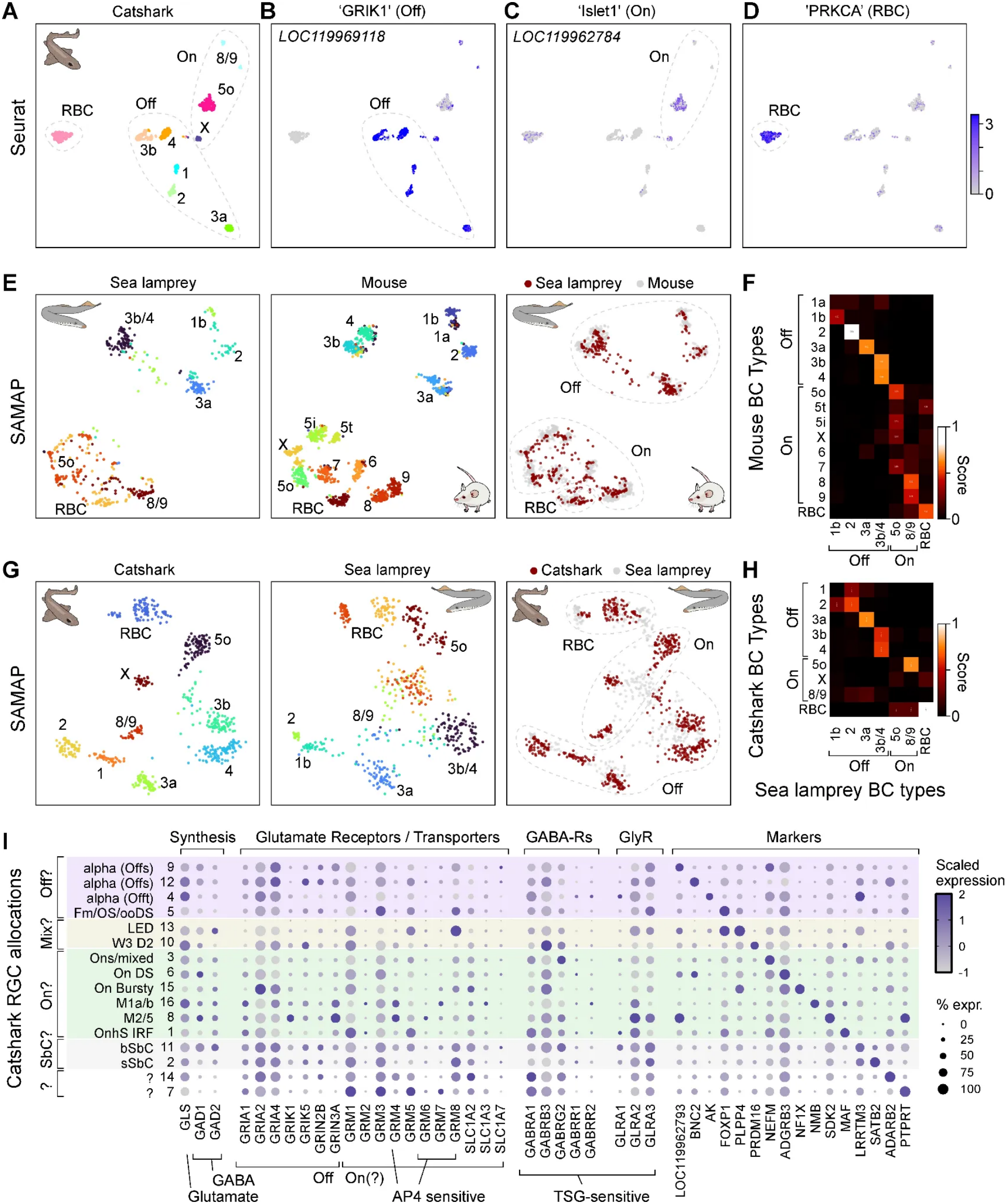
Related to Figure 6. **A--D**, Catshark BC embedding coloured by population (A) or expression of OFF (GRIK1-like; B), ON (ISL1-like; C) and RBC (PRKCA; D) markers. **E,F**, SAMap alignment (individual and joint embeddings) and correspondence scores for sea lamprey and mouse BCs. **G,H**, Corresponding catshark--lamprey comparisons. **I**, Neurotransmitter synthesis/signalling genes and cell-type markers across catshark RGC populations. Annotations are based on transcriptomic similarity.

**Fig. S7.**
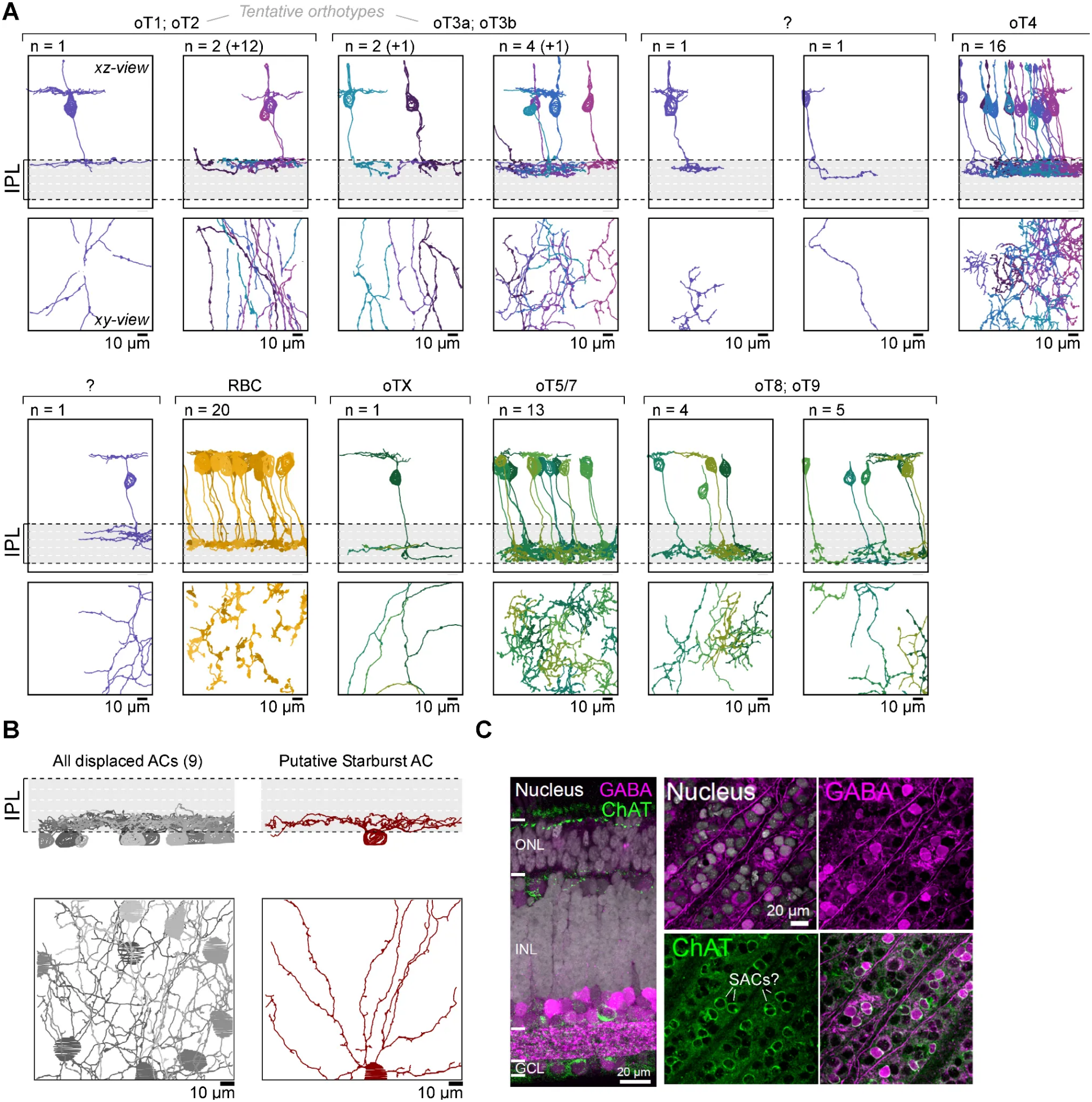
Related to Figure 7. **A**, Cross-sectional (top) and tangential (bottom) BC reconstructions, grouped as in Fig. 7C. Numbers, somata within volume; parentheses, additional partial terminal systems. **B**, All nine displaced ACs (left) and a putative starburst AC (right). **C**, Retinal cross-section and flatmounts labelled for GABA (magenta), choline acetyltransferase (ChAT, green) and nuclei (grey); co-labelled displaced ACs are putative starburst ACs (SACs).

**Fig. S8.**
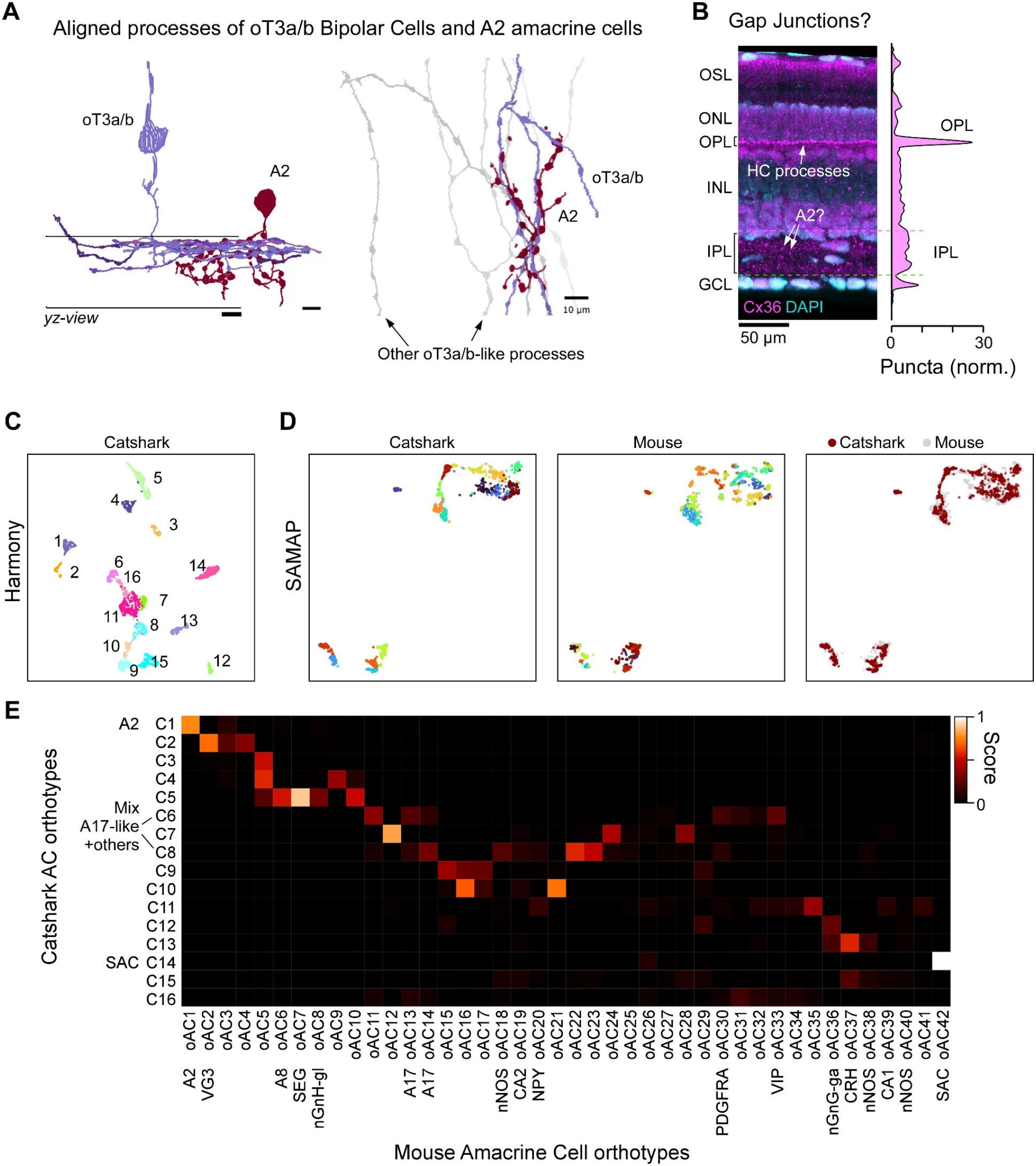
Related to Figure 8. **A**, Cross-sectional and tangential views of aligned A2-like and putative oT3a/b OFF BC processes (other similar BC processes, grey). **B**, Connexin 36 (Cx36, magenta) and DAPI (cyan) labelling and Cx36 puncta depth profile; prominent OPL band and IPL puncta. OSL, outer segment layer. **C**, Embedding of catshark ACs, coloured and numbered by cluster. **D**, SAMap alignment of catshark and mouse ACs, showing individual and joint embeddings. **E**, Pairwise correspondence scores between catshark AC clusters and mouse AC orthotypes. A2 (C1) and starburst AC (SAC; C14) correspondences are strong, whereas A17-associated mappings are weaker and distributed across mixed catshark clusters (C6--C8). Mouse orthotype nomenclature as in Ref. (*7*).

**Fig. S9.**
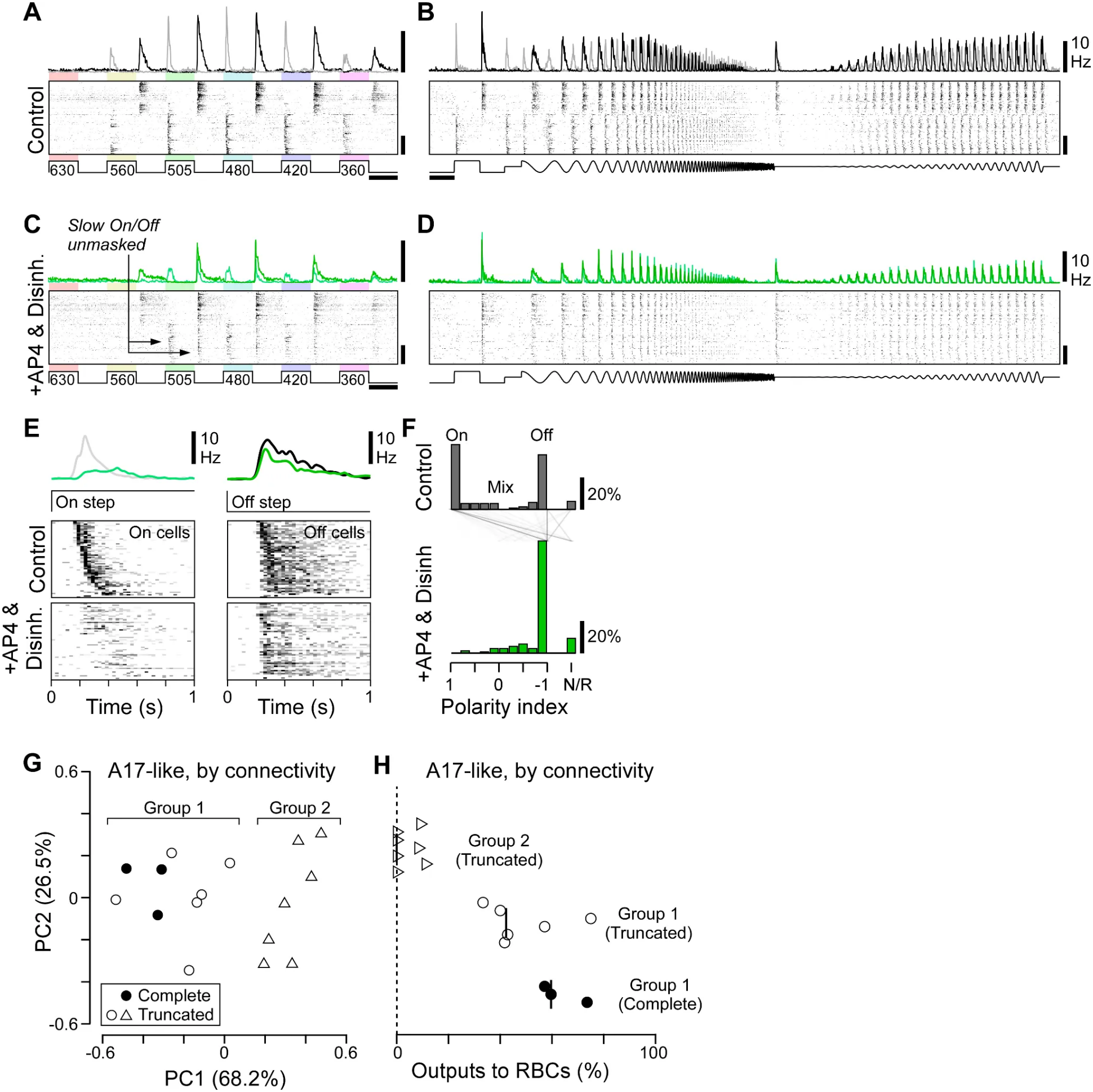
Related to Figure 9. **A--D**, *S. canicula* responses to wavelength steps (A,C) and chirps (B,D) before (A,B) and after combined AP4, TPMPA, strychnine and gabazine (C,D; 141 cells, two recordings). Arrows, unmasked slow ON/OFF components. **E**, Step responses by control polarity under both conditions. **F**, Polarity-index distributions; lines link matched cells; N/R, non-responsive. **G**, Connectivity PCA for A17-like reconstructions (filled circles, complete; open circles and triangles, truncated), with two tentative connectivity groups (PC1, 68.2%; PC2, 26.5%). **H**, Fraction of outputs to RBCs for the same reconstructions, separated by connectivity group and reconstruction completeness.

## Supplementary movie legends

**Supplementary Movie M1 | Visualisation of shark retinal output.** Spike activity of 260 simultaneously recorded units from the example *S. canicula* recording shown in Figure 1. Individual spikes are represented by transient markers at the peak locations of their electrical footprints and accompanied by audible clicks. The stimulus sequence and corresponding population firing rate are shown alongside. Playback is at twice real time.

**Supplementary Movie M2 | Bipolar cell organisation.** Rotating three-dimensional EM reconstruction of the catshark bipolar cell population (Fig. 7B, Fig. S7A). OFF BCs, purple; conventional ON BCs, green; rod bipolar cells, gold. The centrally positioned rod bipolar terminals separate the conventional ON and OFF territories. Scale bar, 10 µm.

**Supplementary Movie M3 | Retinal ganglion cell organisation.** Rotating three-dimensional EM reconstruction of all 26 traced RGCs (Fig. 7B,I--L). OFF-stratifying RGCs, purple; ON-stratifying RGCs, green; mixed-stratifying RGCs, red. Note the segregation of ON and OFF somata and dendritic arbours. Scale bar, 10 µm.

**Supplementary Movie M4 | Interplexiform amacrine cell circuitry.** Rotating three-dimensional EM reconstructions of the interplexiform AC (IPAC, dark green), its three presynaptic RBCs (gold) and a postsynaptic ON-stratifying RGC (teal; Fig. 9E--G). Scale bar, 10 µm.

---

**Supplementary Table S1.** Statistical comparisons. Summary of statistical analyses for all main and supplementary figures, organised by figure on separate worksheets, including sample sizes, statistical tests, test statistics and P values, as applicable.

| **Table T1 — Figure 1** |  |  |  |  |  |  |  |  |  |  |  |  |  |  |  |
| **Panel** | **Comparison** | **n cells A** | **n cells B** | **n species** | **Resamp.** | **P value** | **Sig.** | **Test used** | **Statistic** | **Null mean** | **Effect** | **Lower interval** | **Upper interval** | **Notes** |  |
|---|---|---|---|---|---|---|---|---|---|---|---|---|---|---|---|
| 1H | All six species | 1044 |  | 6 |  | 6.41E-112 | *** | Kruskal-Wallis (df=5) | 528.2353 |  | 0.5041 |  |  | Rank epsilon squared; cell-level |  |
| 1H | Canicula | 174 |  | 1 |  |  |  | Median spikes | 1.3000 |  |  | 0.8000 | 2.5750 | Interval = IQR |  |
| 1H | Stellaris | 174 |  | 1 |  |  |  | Median spikes | 1.4000 |  |  | 0.8250 | 2.3000 | Interval = IQR |  |
| 1H | Xenopus | 174 |  | 1 |  |  |  | Median spikes | 8.5250 |  |  | 2.9125 | 18.6500 | Interval = IQR |  |
| 1H | Zebrafish | 174 |  | 1 |  |  |  | Median spikes | 14.0250 |  |  | 7.7250 | 24.2000 | Interval = IQR |  |
| 1H | Mouse | 174 |  | 1 |  |  |  | Median spikes | 18.0485 |  |  | 5.1042 | 43.4605 | Interval = IQR |  |
| 1H | Chicken | 174 |  | 1 |  |  |  | Median spikes | 55.2000 |  |  | 27.6000 | 102 | Interval = IQR |  |
| 1H | Canicula vs Stellaris | 174 | 174 | 2 |  | 1 | ns | Dunn (2-sided), Holm | -0.1842 | 0 | -0.1000 |  |  | Median spike difference; raw p=0.853863309768 |  |
| 1H | Canicula vs Xenopus | 174 | 174 | 2 |  | 3.66E-19 | *** | Dunn (2-sided), Holm | -9.1735 | 0 | -7.2250 |  |  | Median spike difference; raw p=4.57997554948e-20 |  |
| 1H | Canicula vs Zebrafish | 174 | 174 | 2 |  | 2.09E-30 | *** | Dunn (2-sided), Holm | -11.6661 | 0 | -12.7250 |  |  | Median spike difference; raw p=1.89916838158e-31 |  |
| 1H | Canicula vs Mouse | 174 | 174 | 2 |  | 2.37E-31 | *** | Dunn (2-sided), Holm | -11.8640 | 0 | -16.7485 |  |  | Median spike difference; raw p=1.82090427108e-32 |  |
| 1H | Canicula vs Chicken | 174 | 174 | 2 |  | 1.28E-75 | *** | Dunn (2-sided), Holm | -18.5475 | 0 | -53.9000 |  |  | Median spike difference; raw p=8.54269906532e-77 |  |
| 1H | Stellaris vs Xenopus | 174 | 174 | 2 |  | 1.74E-18 | *** | Dunn (2-sided), Holm | -8.9893 | 0 | -7.1250 |  |  | Median spike difference; raw p=2.48839903769e-19 |  |
| 1H | Stellaris vs Zebrafish | 174 | 174 | 2 |  | 1.63E-29 | *** | Dunn (2-sided), Holm | -11.4819 | 0 | -12.6250 |  |  | Median spike difference; raw p=1.62636850395e-30 |  |
| 1H | Stellaris vs Mouse | 174 | 174 | 2 |  | 1.94E-30 | *** | Dunn (2-sided), Holm | -11.6798 | 0 | -16.6485 |  |  | Median spike difference; raw p=1.61681532794e-31 |  |
| 1H | Stellaris vs Chicken | 174 | 174 | 2 |  | 3.62E-74 | *** | Dunn (2-sided), Holm | -18.3633 | 0 | -53.8000 |  |  | Median spike difference; raw p=2.58353079675e-75 |  |
| 1H | Xenopus vs Zebrafish | 174 | 174 | 2 |  | 3.80E-02 | * | Dunn (2-sided), Holm | -2.4926 | 0 | -5.5000 |  |  | Median spike difference; raw p=0.0126801371673 |  |
| 1H | Xenopus vs Mouse | 174 | 174 | 2 |  | 2.85E-02 | * | Dunn (2-sided), Holm | -2.6905 | 0 | -9.5235 |  |  | Median spike difference; raw p=0.00713428947853 |  |
| 1H | Xenopus vs Chicken | 174 | 174 | 2 |  | 6.28E-20 | *** | Dunn (2-sided), Holm | -9.3740 | 0 | -46.6750 |  |  | Median spike difference; raw p=6.98171535327e-21 |  |
| 1H | Zebrafish vs Mouse | 174 | 174 | 2 |  | 1 | ns | Dunn (2-sided), Holm | -0.1979 | 0 | -4.0235 |  |  | Median spike difference; raw p=0.843137938438 |  |
| 1H | Zebrafish vs Chicken | 174 | 174 | 2 |  | 3.56E-11 | *** | Dunn (2-sided), Holm | -6.8814 | 0 | -41.1750 |  |  | Median spike difference; raw p=5.92681593034e-12 |  |
| 1H | Mouse vs Chicken | 174 | 174 | 2 |  | 1.17E-10 | *** | Dunn (2-sided), Holm | -6.6835 | 0 | -37.1515 |  |  | Median spike difference; raw p=2.33275844865e-11 |  |
| 1I | Canicula vs Stellaris | 174 | 174 | 2 | 1000 |  |  | Bootstrap percentile interval | Similarity 1/(1+E2) |  | 0.8622 | 0.7441 | 0.8858 | Direct estimate; cell-level 95% CI; no P value |  |
| 1I | Canicula vs Mouse retina | 174 | 174 | 2 | 1000 |  |  | Bootstrap percentile interval | Similarity 1/(1+E2) |  | 0.5570 | 0.4936 | 0.5857 | Direct estimate; cell-level 95% CI; no P value |  |
| 1I | Canicula vs Xenopus | 174 | 174 | 2 | 1000 |  |  | Bootstrap percentile interval | Similarity 1/(1+E2) |  | 0.4454 | 0.3850 | 0.4889 | Direct estimate; cell-level 95% CI; no P value |  |
| 1I | Canicula vs Chicken | 174 | 174 | 2 | 1000 |  |  | Bootstrap percentile interval | Similarity 1/(1+E2) |  | 0.3155 | 0.2867 | 0.3319 | Direct estimate; cell-level 95% CI; no P value |  |
| 1I | Canicula vs Zebrafish | 174 | 174 | 2 | 1000 |  |  | Bootstrap percentile interval | Similarity 1/(1+E2) |  | 0.1964 | 0.1839 | 0.2059 | Direct estimate; cell-level 95% CI; no P value |  |
| 1I | Stellaris vs Mouse retina | 174 | 174 | 2 | 1000 |  |  | Bootstrap percentile interval | Similarity 1/(1+E2) |  | 0.5548 | 0.4927 | 0.5845 | Direct estimate; cell-level 95% CI; no P value |  |
| 1I | Stellaris vs Xenopus | 174 | 174 | 2 | 1000 |  |  | Bootstrap percentile interval | Similarity 1/(1+E2) |  | 0.3905 | 0.3357 | 0.4380 | Direct estimate; cell-level 95% CI; no P value |  |
| 1I | Stellaris vs Chicken | 174 | 174 | 2 | 1000 |  |  | Bootstrap percentile interval | Similarity 1/(1+E2) |  | 0.3333 | 0.3030 | 0.3513 | Direct estimate; cell-level 95% CI; no P value |  |
| 1I | Stellaris vs Zebrafish | 174 | 174 | 2 | 1000 |  |  | Bootstrap percentile interval | Similarity 1/(1+E2) |  | 0.2024 | 0.1893 | 0.2122 | Direct estimate; cell-level 95% CI; no P value |  |
| 1I | Mouse retina vs Xenopus | 174 | 174 | 2 | 1000 |  |  | Bootstrap percentile interval | Similarity 1/(1+E2) |  | 0.2853 | 0.2582 | 0.3074 | Direct estimate; cell-level 95% CI; no P value |  |
| 1I | Mouse retina vs Chicken | 174 | 174 | 2 | 1000 |  |  | Bootstrap percentile interval | Similarity 1/(1+E2) |  | 0.4677 | 0.4093 | 0.5065 | Direct estimate; cell-level 95% CI; no P value |  |
| 1I | Mouse retina vs Zebrafish | 174 | 174 | 2 | 1000 |  |  | Bootstrap percentile interval | Similarity 1/(1+E2) |  | 0.3106 | 0.2788 | 0.3372 | Direct estimate; cell-level 95% CI; no P value |  |
| 1I | Xenopus vs Chicken | 174 | 174 | 2 | 1000 |  |  | Bootstrap percentile interval | Similarity 1/(1+E2) |  | 0.1850 | 0.1714 | 0.1954 | Direct estimate; cell-level 95% CI; no P value |  |
| 1I | Xenopus vs Zebrafish | 174 | 174 | 2 | 1000 |  |  | Bootstrap percentile interval | Similarity 1/(1+E2) |  | 0.1344 | 0.1267 | 0.1408 | Direct estimate; cell-level 95% CI; no P value |  |
| 1I | Chicken vs Zebrafish | 174 | 174 | 2 | 1000 |  |  | Bootstrap percentile interval | Similarity 1/(1+E2) |  | 0.4088 | 0.3641 | 0.4401 | Direct estimate; cell-level 95% CI; no P value |  |
| 1I | Canicula: Mouse retina minus Chicken | 174 |  | 3 | 1000 |  |  | Paired bootstrap contrast | Similarity difference |  | 0.2415 | 0.1786 | 0.2770 | Shared population draws; descriptive cell-level 95% CI |  |
| 1I | Canicula: Mouse retina minus Zebrafish | 174 |  | 3 | 1000 |  |  | Paired bootstrap contrast | Similarity difference |  | 0.3606 | 0.3018 | 0.3898 | Shared population draws; descriptive cell-level 95% CI |  |
| 1I | Canicula: Xenopus minus Chicken | 174 |  | 3 | 1000 |  |  | Paired bootstrap contrast | Similarity difference |  | 0.1299 | 0.0697 | 0.1906 | Shared population draws; descriptive cell-level 95% CI |  |
| 1I | Canicula: Xenopus minus Zebrafish | 174 |  | 3 | 1000 |  |  | Paired bootstrap contrast | Similarity difference |  | 0.2490 | 0.1916 | 0.2961 | Shared population draws; descriptive cell-level 95% CI |  |
| 1I | Canicula: Mouse retina minus Xenopus | 174 |  | 3 | 1000 |  |  | Paired bootstrap contrast | Similarity difference |  | 0.1116 | 0.0415 | 0.1644 | Shared population draws; descriptive cell-level 95% CI |  |
| 1I | Canicula: Stellaris minus Mouse retina | 174 |  | 3 | 1000 |  |  | Paired bootstrap contrast | Similarity difference |  | 0.3052 | 0.1892 | 0.3604 | Shared population draws; descriptive cell-level 95% CI |  |
| 1I | Stellaris: Mouse retina minus Chicken | 174 |  | 3 | 1000 |  |  | Paired bootstrap contrast | Similarity difference |  | 0.2215 | 0.1637 | 0.2645 | Shared population draws; descriptive cell-level 95% CI |  |
| 1I | Stellaris: Mouse retina minus Zebrafish | 174 |  | 3 | 1000 |  |  | Paired bootstrap contrast | Similarity difference |  | 0.3525 | 0.2925 | 0.3849 | Shared population draws; descriptive cell-level 95% CI |  |
| 1I | Stellaris: Xenopus minus Chicken | 174 |  | 3 | 1000 |  |  | Paired bootstrap contrast | Similarity difference |  | 0.0572 | 0.0046 | 0.1194 | Shared population draws; descriptive cell-level 95% CI |  |
| 1I | Stellaris: Xenopus minus Zebrafish | 174 |  | 3 | 1000 |  |  | Paired bootstrap contrast | Similarity difference |  | 0.1881 | 0.1388 | 0.2389 | Shared population draws; descriptive cell-level 95% CI |  |
| 1I | Stellaris: Mouse retina minus Xenopus | 174 |  | 3 | 1000 |  |  | Paired bootstrap contrast | Similarity difference |  | 0.1644 | 0.0911 | 0.2073 | Shared population draws; descriptive cell-level 95% CI |  |
| 1I | Stellaris: Canicula minus Mouse retina | 174 |  | 3 | 1000 |  |  | Paired bootstrap contrast | Similarity difference |  | 0.3074 | 0.2029 | 0.3554 | Shared population draws; descriptive cell-level 95% CI |  |
| 1O / text | Low vs high light ecology |  |  | 6 | 15 | 6.67E-02 | n.s. | Exact species-label permutation (one-sided) | Within minus between similarity | -1.21E-17 | 0.2324 |  |  | Exploratory; 15 allocations; phylogenetic non-independence not controlled |  |
| 1O | Canicula vs Stellaris | 174 | 174 | 2 | 1000 |  |  | Bootstrap percentile interval | Squared energy distance (20D) |  | 0.1598 | 0.1289 | 0.3439 | Direct E2; cell-level 95% CI; PCoA uses sqrt(E2) |  |
| 1O | Canicula vs Mouse retina | 174 | 174 | 2 | 1000 |  |  | Bootstrap percentile interval | Squared energy distance (20D) |  | 0.7953 | 0.7074 | 1.0259 | Direct E2; cell-level 95% CI; PCoA uses sqrt(E2) |  |
| 1O | Canicula vs Xenopus | 174 | 174 | 2 | 1000 |  |  | Bootstrap percentile interval | Squared energy distance (20D) |  | 1.2452 | 1.0453 | 1.5977 | Direct E2; cell-level 95% CI; PCoA uses sqrt(E2) |  |
| 1O | Canicula vs Chicken | 174 | 174 | 2 | 1000 |  |  | Bootstrap percentile interval | Squared energy distance (20D) |  | 2.1697 | 2.0129 | 2.4878 | Direct E2; cell-level 95% CI; PCoA uses sqrt(E2) |  |
| 1O | Canicula vs Zebrafish | 174 | 174 | 2 | 1000 |  |  | Bootstrap percentile interval | Squared energy distance (20D) |  | 4.0905 | 3.8569 | 4.4372 | Direct E2; cell-level 95% CI; PCoA uses sqrt(E2) |  |
| 1O | Canicula vs Mus dLGN | 174 | 416 | 2 | 1000 |  |  | Bootstrap percentile interval | Squared energy distance (20D) |  | 1.9534 | 1.7395 | 2.2995 | Direct E2; cell-level 95% CI; PCoA uses sqrt(E2) |  |
| 1O | Canicula vs Rhabdomys dLGN | 174 | 611 | 2 | 1000 |  |  | Bootstrap percentile interval | Squared energy distance (20D) |  | 2.3956 | 2.2357 | 2.6659 | Direct E2; cell-level 95% CI; PCoA uses sqrt(E2) |  |
| 1O | Stellaris vs Mouse retina | 174 | 174 | 2 | 1000 |  |  | Bootstrap percentile interval | Squared energy distance (20D) |  | 0.8023 | 0.7109 | 1.0296 | Direct E2; cell-level 95% CI; PCoA uses sqrt(E2) |  |
| 1O | Stellaris vs Xenopus | 174 | 174 | 2 | 1000 |  |  | Bootstrap percentile interval | Squared energy distance (20D) |  | 1.5610 | 1.2831 | 1.9789 | Direct E2; cell-level 95% CI; PCoA uses sqrt(E2) |  |
| 1O | Stellaris vs Chicken | 174 | 174 | 2 | 1000 |  |  | Bootstrap percentile interval | Squared energy distance (20D) |  | 2.0001 | 1.8466 | 2.3005 | Direct E2; cell-level 95% CI; PCoA uses sqrt(E2) |  |
| 1O | Stellaris vs Zebrafish | 174 | 174 | 2 | 1000 |  |  | Bootstrap percentile interval | Squared energy distance (20D) |  | 3.9417 | 3.7118 | 4.2823 | Direct E2; cell-level 95% CI; PCoA uses sqrt(E2) |  |
| 1O | Stellaris vs Mus dLGN | 174 | 416 | 2 | 1000 |  |  | Bootstrap percentile interval | Squared energy distance (20D) |  | 1.8766 | 1.6585 | 2.2042 | Direct E2; cell-level 95% CI; PCoA uses sqrt(E2) |  |
| 1O | Stellaris vs Rhabdomys dLGN | 174 | 611 | 2 | 1000 |  |  | Bootstrap percentile interval | Squared energy distance (20D) |  | 2.3822 | 2.2406 | 2.6235 | Direct E2; cell-level 95% CI; PCoA uses sqrt(E2) |  |
| 1O | Mouse retina vs Xenopus | 174 | 174 | 2 | 1000 |  |  | Bootstrap percentile interval | Squared energy distance (20D) |  | 2.5050 | 2.2534 | 2.8725 | Direct E2; cell-level 95% CI; PCoA uses sqrt(E2) |  |
| 1O | Mouse retina vs Chicken | 174 | 174 | 2 | 1000 |  |  | Bootstrap percentile interval | Squared energy distance (20D) |  | 1.1380 | 0.9743 | 1.4433 | Direct E2; cell-level 95% CI; PCoA uses sqrt(E2) |  |
| 1O | Mouse retina vs Zebrafish | 174 | 174 | 2 | 1000 |  |  | Bootstrap percentile interval | Squared energy distance (20D) |  | 2.2192 | 1.9658 | 2.5873 | Direct E2; cell-level 95% CI; PCoA uses sqrt(E2) |  |
| 1O | Mouse retina vs Mus dLGN | 174 | 416 | 1 | 1000 |  |  | Bootstrap percentile interval | Squared energy distance (20D) |  | 1.3426 | 1.0830 | 1.7311 | Direct E2; cell-level 95% CI; PCoA uses sqrt(E2) |  |
| 1O | Mouse retina vs Rhabdomys dLGN | 174 | 611 | 2 | 1000 |  |  | Bootstrap percentile interval | Squared energy distance (20D) |  | 1.2431 | 1.0716 | 1.4928 | Direct E2; cell-level 95% CI; PCoA uses sqrt(E2) |  |
| 1O | Xenopus vs Chicken | 174 | 174 | 2 | 1000 |  |  | Bootstrap percentile interval | Squared energy distance (20D) |  | 4.4061 | 4.1170 | 4.8335 | Direct E2; cell-level 95% CI; PCoA uses sqrt(E2) |  |
| 1O | Xenopus vs Zebrafish | 174 | 174 | 2 | 1000 |  |  | Bootstrap percentile interval | Squared energy distance (20D) |  | 6.4398 | 6.1007 | 6.8924 | Direct E2; cell-level 95% CI; PCoA uses sqrt(E2) |  |
| 1O | Xenopus vs Mus dLGN | 174 | 416 | 2 | 1000 |  |  | Bootstrap percentile interval | Squared energy distance (20D) |  | 3.2585 | 2.9810 | 3.6000 | Direct E2; cell-level 95% CI; PCoA uses sqrt(E2) |  |
| 1O | Xenopus vs Rhabdomys dLGN | 174 | 611 | 2 | 1000 |  |  | Bootstrap percentile interval | Squared energy distance (20D) |  | 4.1758 | 3.9057 | 4.5055 | Direct E2; cell-level 95% CI; PCoA uses sqrt(E2) |  |
| 1O | Chicken vs Zebrafish | 174 | 174 | 2 | 1000 |  |  | Bootstrap percentile interval | Squared energy distance (20D) |  | 1.4464 | 1.2722 | 1.7465 | Direct E2; cell-level 95% CI; PCoA uses sqrt(E2) |  |
| 1O | Chicken vs Mus dLGN | 174 | 416 | 2 | 1000 |  |  | Bootstrap percentile interval | Squared energy distance (20D) |  | 1.7489 | 1.5109 | 2.0735 | Direct E2; cell-level 95% CI; PCoA uses sqrt(E2) |  |
| 1O | Chicken vs Rhabdomys dLGN | 174 | 611 | 2 | 1000 |  |  | Bootstrap percentile interval | Squared energy distance (20D) |  | 0.8684 | 0.7516 | 1.0749 | Direct E2; cell-level 95% CI; PCoA uses sqrt(E2) |  |
| 1O | Zebrafish vs Mus dLGN | 174 | 416 | 2 | 1000 |  |  | Bootstrap percentile interval | Squared energy distance (20D) |  | 2.7741 | 2.5397 | 3.0759 | Direct E2; cell-level 95% CI; PCoA uses sqrt(E2) |  |
| 1O | Zebrafish vs Rhabdomys dLGN | 174 | 611 | 2 | 1000 |  |  | Bootstrap percentile interval | Squared energy distance (20D) |  | 0.9340 | 0.8300 | 1.1088 | Direct E2; cell-level 95% CI; PCoA uses sqrt(E2) |  |
| 1O | Mus dLGN vs Rhabdomys dLGN | 416 | 611 | 2 | 1000 |  |  | Bootstrap percentile interval | Squared energy distance (20D) |  | 1.3538 | 1.2161 | 1.5355 | Direct E2; cell-level 95% CI; PCoA uses sqrt(E2) |  |
| 1O | Canicula: Mus dLGN minus Rhabdomys dLGN | 416 | 611 | 3 | 1000 |  |  | Paired bootstrap contrast | Squared energy distance difference |  | -0.4422 | -0.6947 | -0.1530 | Positive = Rhabdomys closer; shared retinal draws; reference n=174 |  |
| 1O | Stellaris: Mus dLGN minus Rhabdomys dLGN | 416 | 611 | 3 | 1000 |  |  | Paired bootstrap contrast | Squared energy distance difference |  | -0.5056 | -0.7782 | -0.2370 | Positive = Rhabdomys closer; shared retinal draws; reference n=174 |  |
| 1O | Mouse retina: Mus dLGN minus Rhabdomys dLGN | 416 | 611 | 2 | 1000 |  |  | Paired bootstrap contrast | Squared energy distance difference |  | 0.0995 | -0.1648 | 0.4064 | Positive = Rhabdomys closer; shared retinal draws; reference n=174 |  |
| 1O | Xenopus: Mus dLGN minus Rhabdomys dLGN | 416 | 611 | 3 | 1000 |  |  | Paired bootstrap contrast | Squared energy distance difference |  | -0.9173 | -1.1849 | -0.6463 | Positive = Rhabdomys closer; shared retinal draws; reference n=174 |  |
| 1O | Chicken: Mus dLGN minus Rhabdomys dLGN | 416 | 611 | 3 | 1000 |  |  | Paired bootstrap contrast | Squared energy distance difference |  | 0.8804 | 0.6384 | 1.1196 | Positive = Rhabdomys closer; shared retinal draws; reference n=174 |  |
| 1O | Zebrafish: Mus dLGN minus Rhabdomys dLGN | 416 | 611 | 3 | 1000 |  |  | Paired bootstrap contrast | Squared energy distance difference |  | 1.8400 | 1.6105 | 2.0936 | Positive = Rhabdomys closer; shared retinal draws; reference n=174 |  |
| 1O | PCoA axes 1 and 2 |  |  | 8 | 0 |  |  | Descriptive PCoA | Combined coordinate variance (%) |  | 75.0979 |  |  | Eight populations; axis 1=61.854%; axis 2=13.244%; no inference |  |
| 1O / text | Retinal-only PCoA | 1044 |  | 6 |  |  |  | Descriptive PCoA | Coordinate variance (%) |  |  |  |  | Axis 1: 72.2%; axis 2: 14.2%; excluding both dLGN populations. |  |
| **Table T1 — Figure S1** |  |  |  |  |  |  |  |  |  |  |  |  |  |  |  |
| **Panel** | **Measurement** | **n / group A** | **n / group B** | **Biological / recording units** | **Test / summary** | **Statistic / estimate** | **P value** | **Notes** |  |  |  |  |  |  |  |
| S1B / 1K | Common PCA; representation of individual species | 1044 | 174 | 6 | Descriptive PCA | PC1 24.4%; PC2 20.1% |  | n=174 per retinal population. First two common PCs capture ~17–39% of individual population variance, highest in catsharks and mouse; no P value. |  |  |  |  |  |  |  |
| S1D | Mouse functional RGC types | 47 |  |  | Descriptive PCA projection | 3–4 cells per type |  | 47 types, 174 mouse RGCs in total. |  |  |  |  |  |  |  |
| **Table T1 — Figure 2** |  |  |  |  |  |  |  |  |  |  |  |  |  |  |  |
| **Panel** | **Retina ID** | **n ON** | **n OFF** | **Pairs** | **P value** | **Sig.** | **Test used** | **Statistic** | **Null** | **Effect** | **n retinas / recordings** | **Notes** |  |  |  |
| 2F_cells | 31_01 | 199 | 105 |  | 1.00E-04 | *** | Nearest-neighbour permutation (1-sided) | 0.8618 | 0.5458 | 0.3160 | 1 |  |  |  |  |
| 2F_cells | 10_07 | 94 | 67 |  | 3.00E-04 | *** | Nearest-neighbour permutation (1-sided) | 0.6832 | 0.5101 | 0.1731 | 1 |  |  |  |  |
| 2F_cells | 12_19 | 86 | 63 |  | 1.00E-04 | *** | Nearest-neighbour permutation (1-sided) | 0.7718 | 0.5086 | 0.2633 | 1 |  |  |  |  |
| 2F_cells | POOLED | 379 | 235 |  | 1.00E-04 | *** | Nearest-neighbour permutation (1-sided) | 0.7932 | 0.5274 | 0.2657 | 3 |  |  |  |  |
| 2F_axons | 31_01 | 93 | 57 | 731 | 5.70E-03 | ** | Axon-pair permutation (1-sided) | 0.5882 | 0.5256 | 0.0626 | 1 |  |  |  |  |
| 2F_axons | 10_07 | 27 | 19 | 131 | 1.13E-01 | ns | Axon-pair permutation (1-sided) | 0.5573 | 0.5040 | 0.0533 | 1 |  |  |  |  |
| 2F_axons | 12_19 | 34 | 28 | 225 | 1.00E-04 | *** | Axon-pair permutation (1-sided) | 0.7244 | 0.4967 | 0.2277 | 1 |  |  |  |  |
| 2F_axons | POOLED | 154 | 104 | 1087 | 1.00E-04 | *** | Axon-pair permutation (1-sided) | 0.6127 | 0.5170 | 0.0957 | 3 |  |  |  |  |
| 2H | 31_01 | 93 | 57 |  | 1.62E-01 | ns | Mann-Whitney U permutation (2-sided) | 2289 | 2650.5000 | -0.1364 | 1 |  |  |  |  |
| 2H | 10_07 | 28 | 20 |  | 2.65E-01 | ns | Mann-Whitney U permutation (2-sided) | 226 | 280 | -0.1929 | 1 |  |  |  |  |
| 2H | 12_19 | 34 | 28 |  | 1.00E-04 | *** | Mann-Whitney U permutation (2-sided) | 136 | 476 | -0.7143 | 1 |  |  |  |  |
| 2H | POOLED | 155 | 105 |  | 1.00E-04 | *** | Mann-Whitney U permutation (2-sided) | 5690 | 8079.3004 | -0.3008 | 3 | 155 ON and 105 OFF axons included; six of 111 timing-supported OFF axons excluded. |  |  |  |
| 2I | 31_01 | 97 | 52 |  | 5.00E-04 | *** | Mann-Whitney U permutation (2-sided) | 1600 | 2522 | -0.3656 | 1 |  |  |  |  |
| 2I | 10_07 | 27 | 11 |  | 1.77E-01 | ns | Mann-Whitney U permutation (2-sided) | 192 | 148.5000 | 0.2929 | 1 |  |  |  |  |
| 2I | 12_19 | 23 | 23 |  | 1.00E-04 | *** | Mann-Whitney U permutation (2-sided) | 91 | 264.5000 | -0.6560 | 1 |  |  |  |  |
| 2I | POOLED | 147 | 86 |  | 1.00E-04 | *** | Mann-Whitney U permutation (2-sided) | 3926 | 5871.6706 | -0.3789 | 3 |  |  |  |  |
| 2J_ALL | 31_01 | 78 | 40 |  | 2.81E-02 | * | Spearman rho permutation (2-sided) | 0.2579 | 0.0622 |  | 1 |  |  |  |  |
| 2J_ON | 31_01 | 78 | 0 |  | 1.91E-02 | * | Spearman rho permutation (2-sided) | 0.2618 | 0 |  | 1 |  |  |  |  |
| 2J_OFF | 31_01 | 0 | 40 |  | 5.52E-01 | ns | Spearman rho permutation (2-sided) | 0.0964 | 0 |  | 1 |  |  |  |  |
| 2J_ALL | 10_07 | 20 | 5 |  | 2.20E-03 | ** | Spearman rho permutation (2-sided) | 0.5569 | -0.0115 |  | 1 |  |  |  |  |
| 2J_ON | 10_07 | 20 | 0 |  | 6.90E-03 | ** | Spearman rho permutation (2-sided) | 0.5910 | 0 |  | 1 |  |  |  |  |
| 2J_OFF | 10_07 | 0 | 5 |  | 2.32E-01 | ns | Spearman rho permutation (2-sided) | 0.7000 | 0 |  | 1 |  |  |  |  |
| 2J_ALL | 12_19 | 22 | 22 |  | 6.99E-01 | ns | Spearman rho permutation (2-sided) | 0.3535 | 0.3916 |  | 1 |  |  |  |  |
| 2J_ON | 12_19 | 22 | 0 |  | 5.00E-01 | ns | Spearman rho permutation (2-sided) | 0.1519 | 0 |  | 1 |  |  |  |  |
| 2J_OFF | 12_19 | 0 | 22 |  | 4.14E-01 | ns | Spearman rho permutation (2-sided) | -0.1813 | 0 |  | 1 |  |  |  |  |
| 2J_ALL | POOLED | 120 | 67 |  | 1.09E-02 | * | Spearman rho permutation (2-sided) | 0.4201 | 0.2820 |  | 3 |  |  |  |  |
| 2J_ON | POOLED | 120 | 0 |  | 3.70E-03 | ** | Spearman rho permutation (2-sided) | 0.2697 | 0.0173 |  | 3 |  |  |  |  |
| 2J_OFF | POOLED | 0 | 67 |  | 9.18E-01 | ns | Spearman rho permutation (2-sided) | 0.4612 | 0.4689 |  | 3 |  |  |  |  |
| 2G | 31_01 | 199 | 105 |  | 1.00E-04 | *** | Mann-Whitney U permutation (2-sided) | 5711 | 10447.5000 | -0.4534 | 1 |  |  |  |  |
| 2G | 10_07 | 94 | 67 |  | 1.00E-04 | *** | Mann-Whitney U permutation (2-sided) | 2018.5000 | 3149 | -0.3590 | 1 |  |  |  |  |
| 2G | 12_19 | 86 | 63 |  | 1.00E-04 | *** | Mann-Whitney U permutation (2-sided) | 1291.5000 | 2709 | -0.5233 | 1 |  |  |  |  |
| 2G | POOLED | 379 | 235 |  | 1.00E-04 | *** | Mann-Whitney U permutation (2-sided) | 26265 | 45688.6064 | -0.4102 | 3 |  |  |  |  |
| 2N | Pooled | 1257 | 1254 |  | 3.00E-04 | *** | Mann-Whitney U / recording-stratified permutation (two-sided) | 683843.5000 | 733786.4133 | -0.1323 | 30 | 30 recording chunks contributed to this recording-stratified cell-level comparison. |  |  |  |
| 2O | Pooled | 1257 | 1254 |  | 1.00E-04 | *** | Mann-Whitney U / recording-stratified permutation (two-sided) | 886196.5000 | 785444.9886 | 0.1244 | 30 | 30 recording chunks contributed to this recording-stratified cell-level comparison. |  |  |  |
| 2C | Backfill retina |  |  |  |  |  | Descriptive |  |  |  | 1 |  |  |  |  |
| 2C | RBPMS retina |  |  |  |  |  | Descriptive |  |  |  | 1 |  |  |  |  |
| 2K / S2C | S. canicula full-field heatmap |  |  |  |  |  | Descriptive | 2453 |  |  | 31 | 2,966 initial units; one tonically firing cell and 512 least responsive cells excluded. |  |  |  |
| 2D–J | EI dataset |  |  |  |  |  | Descriptive | 681 |  |  | 3 | 333, 183 and 165 units per retina; all polarities. |  |  |  |
| 2N | Baseline firing, full classified population |  |  |  |  |  | Descriptive | 2965 |  |  | 31 | More than half silent in 20 s; mean ~0.125 Hz (one spike per 8 s). Not the polarity-filtered 2N test sample. |  |  |  |
| 2O | Evoked spike-count sparseness |  |  |  |  |  | Descriptive |  |  |  |  | More than two-thirds of cells average fewer than 3 spikes per preferred transition. |  |  |  |
| 2L / text | Temporal vs spectral variance |  |  |  |  |  | Descriptive ratio | 15 |  |  |  | Approximately 15-fold larger temporal than spectral contribution; descriptive comparison. |  |  |  |
| **Table T1 — Figure S2** |  |  |  |  |  |  |  |  |  |  |  |  |  |  |  |
| **Panel** | **Retina ID** | **n ON** | **n OFF** | **Pairs** | **P value** | **Sig.** | **Test used** | **Statistic** | **Null** | **Effect** | **n retinas / recordings** | **Notes** |  |  |  |
| S2B | ST_04_09 | 101 | 40 |  | 1.00E-04 | *** | Mann-Whitney U; two-sided label permutation | 581 | 2020 | -0.7124 | 1 |  |  |  |  |
| S2E | Pooled | 1257 | 1254 |  | 1.00E-04 | *** | Mann-Whitney U / recording-stratified permutation (two-sided) | 877728 | 784001.6514 | 0.1137 | 30 | 30 recording chunks contributed to this recording-stratified cell-level comparison. |  |  |  |
| S2G | Pooled | 814 | 723 |  | 1.00E-04 | *** | Mann-Whitney U / recording-stratified permutation (two-sided) | 183670.5000 | 259338.2797 | -0.3758 | 30 | 30 recording chunks; median first-spike jitter ~8 ms ON, ~13 ms OFF. |  |  |  |
| S2D | S. stellaris full-field heatmap |  |  |  |  |  | Descriptive | 906 |  |  | 10 | 1,092 initial units; 906 cells retained after filtering. |  |  |  |
| S2F | Population detection |  |  |  |  |  | Descriptive decoding |  |  |  |  | Detection approached >99.9% with approximately 5 cells. |  |  |  |
| S2A,B | Electrical footprint dataset |  |  |  |  |  | Descriptive | 164 |  |  | 1 | All recorded units, S. stellaris. |  |  |  |
| **Table T1 — Figure 3** |  |  |  |  |  |  |  |  |  |  |  |  |  |  |  |
| **Panel** | **Species** | **Metric** | **nOn** | **nOff** | **Pairs** | **P value** | **Sig.** | **Test used** | **Statistic** | **Null mean** | **Effect** | **ON median** | **OFF median** | **Resamp.** | **Notes** |
| 3F | S. canicula | T20 (s) | 537 | 637 | 22 | 1.00E-05 | *** | MC paired sign-flip (2-sided) | -0.2071 | 0 | -0.2071 | 0.1910 | 0.3924 | 99999 |  |
| 3G | S. canicula | Temporal SNR | 537 | 637 | 22 | 3.00E-05 | *** | MC paired sign-flip (2-sided) | 0.4318 | 0 | 0.4318 | 0.9623 | 0.6941 | 99999 |  |
| 3H | S. canicula | Effective dimension | 229 | 283 | 14 | 1.22E-04 | *** | Exact paired sign-flip (2-sided) | -3.8357 | 0 | -3.8357 | 3.1962 | 6.2999 | 16384 |  |
| 3I | S. canicula | Central frequency (Hz) | 1143 | 1060 | 25 | 1.00E-05 | *** | MC paired sign-flip (2-sided) | 0.3460 | 0 | 0.3460 | 1.3212 | 0.9752 | 99999 |  |
| 3J | S. canicula | Contrast onset (%) | 1081 | 1039 | 25 | 6.92E-01 | ns | MC paired sign-flip (2-sided) | -0.5863 | 0 | -0.5863 | 17.4895 | 17.4895 | 99999 |  |
| 3M | S. canicula | RF diameter | 416 | 669 | 6 | 3.12E-02 | * | Two-sided paired Wilcoxon signed-rank | W=0 | 0 | 86.1 µm | 1021 | 1085 | N/A | Six recording-level pairs, four peripheral and two central. All six OFF - ON differences positive |
| 3K,L | S. canicula | RF diameter, central retina | 164 | 138 |  |  |  | Descriptive |  |  |  |  |  |  | 302 cells from two recordings. |
| 3K,L | S. canicula | RF diameter, peripheral retina | 252 | 531 |  |  |  | Descriptive |  |  |  |  |  |  | 783 cells from four recordings. |
| **Table T1 — Figure S3** |  |  |  |  |  |  |  |  |  |  |  |  |  |  |  |
| **Panel** | **Species** | **Metric** | **nOn** | **nOff** | **Pairs** | **P value** | **Sig.** | **Test used** | **Statistic** | **Null mean** | **Effect** | **ON median** | **OFF median** | **Resamp.** | **Notes** |
| S3F | S. stellaris | T20 (s) | 242 | 219 | 10 | 1.95E-03 | ** | Exact paired sign-flip (2-sided) | -0.2003 | 0 | -0.2003 | 0.1868 | 0.3685 | 1024 |  |
| S3G | S. stellaris | Temporal SNR | 242 | 219 | 10 | 3.91E-03 | ** | Exact paired sign-flip (2-sided) | 0.6819 | 0 | 0.6819 | 1.1977 | 0.6196 | 1024 |  |
| S3H | S. stellaris | Effective dimension | 84 | 109 | 8 | 1.56E-02 | * | Exact paired sign-flip (2-sided) | -3.5735 | 0 | -3.5735 | 2.6131 | 6.2889 | 256 |  |
| S3I | S. stellaris | Central frequency (Hz) | 519 | 354 | 10 | 1.95E-03 | ** | Exact paired sign-flip (2-sided) | 0.5343 | 0 | 0.5343 | 1.3961 | 0.8927 | 1024 |  |
| S3J | S. stellaris | Contrast onset (%) | 468 | 342 | 10 | 1.95E-03 | ** | Exact paired sign-flip (2-sided) | -9.1107 | 0 | -9.1107 | 16.1427 | 23.5578 | 1024 |  |
| S3N | S. canicula | OFF late response change vs 0 |  |  | 24 | 2.69E-02 | * | Wilcoxon signed-rank, two-sided |  | 0 | 4.3000 |  | 4.3000 |  | 10–38% vs 85–98% contrast; 24 recordings. Median within-cell change. |
| S3N | S. canicula | ON late response change vs 0 |  |  | 24 | 9.08E-05 | *** | Wilcoxon signed-rank, two-sided |  | 0 | -7.4000 | -7.4000 |  |  | 10–38% vs 85–98% contrast; 24 recordings. Median within-cell change. |
| in text | S. canicula | Kinetics of On versus Off contrast responses |  |  | 25 | 5.30E-04 | *** | Wilcoxon, paired |  |  |  |  |  |  |  |
| Results / Fig. 3D | S. canicula | Baseline-referenced contrast detection (%) |  |  | 25 | <0.001 | *** | Paired Wilcoxon signed-rank |  |  |  | 14.8000 | 26.9000 |  | 25 paired recordings; ON threshold lower in 24/25 recordings. Two-sided paired Wilcoxon signed-rank test; P < 0.001. |
| S3E | S. stellaris | Polarity distribution |  |  |  |  |  | Descriptive |  |  |  |  |  |  | 1,092 cells, ten recordings; includes non-responsive cells. |
| **Table T1 — Figure 4** |  |  |  |  |  |  |  |  |  |  |  |  |  |  |  |
| **Panel** | **Measurement** | **n ON** | **n OFF** | **Pairs** | **P value** | **Sig.** | **Test used** | **Replicate** | **Effect** | **Units** | **Non-zero n** | **n recordings** | **Notes** |  |  |
| 4E | OFF baseline TSG vs control | 0 | 193 | 193 | 1.19E-36 | *** | Paired Wilcoxon, two-sided | Matched cell | -0.4500 | Hz | 189 | 3 | Median paired difference, control minus drug (sign as displayed in the figure). |  |  |
| 4E | ON baseline TSG vs control | 115 | 0 | 115 | 1.45E-04 | *** | Paired Wilcoxon, two-sided | Matched cell | -0.0250 | Hz | 85 | 3 | Median paired difference, control minus drug (sign as displayed in the figure). |  |  |
| 4F | OFF evoked TSG vs control | 0 | 193 | 193 | 1.79E-03 | ** | Paired Wilcoxon, two-sided | Matched cell | 0.1000 | Hz | 188 | 3 | Median paired difference, control minus drug (sign as displayed in the figure). |  |  |
| 4F | ON evoked TSG vs control | 115 | 0 | 115 | 8.11E-06 | *** | Paired Wilcoxon, two-sided | Matched cell | -0.2500 | Hz | 110 | 3 | Median paired difference, control minus drug (sign as displayed in the figure). |  |  |
| 4L | DSI: control vs disinhibition | Not reported | Not reported | 38 | 7.74E-08 | *** | Paired Wilcoxon signed-rank, two-sided | Matched cell | Not reported | DSI | Not reported | 3 | 59 direction-selective cells in control; 21 failed the response-peak criterion under disinhibition. PD/ND re-estimated per condition. Polarity-specific counts, W, effect and non-zero pairs not reported. |  |  |
| 4M | PD vs ND: control | Not reported | Not reported | 58 | 1.29E-10 | *** | Paired Wilcoxon signed-rank, two-sided; Bonferroni-corrected | Matched cell | Not reported | spikes | Not reported | 3 |  |  |  |
| 4M | PD vs ND: disinhibition | Not reported | Not reported | 58 | 1 | NS | Paired Wilcoxon signed-rank, two-sided; Bonferroni-corrected | Matched cell | Not reported | spikes | Not reported | 3 | Control-defined PD/ND; adjusted P. Same cohort as other M tests. |  |  |
| 4M | PD: control vs disinhibition | Not reported | Not reported | 58 | 4.56E-06 | *** | Paired Wilcoxon signed-rank, two-sided; Bonferroni-corrected | Matched cell | Not reported | spikes | Not reported | 3 | Control-defined PD; adjusted P. Same cohort as other M tests. |  |  |
| 4M | ND: control vs disinhibition | Not reported | Not reported | 58 | 1.12E-03 | ** | Paired Wilcoxon signed-rank, two-sided; Bonferroni-corrected | Matched cell | Not reported | spikes | Not reported | 3 | Control-defined ND; adjusted P. Same cohort as other M tests. |  |  |
| 4I,J | Direction-selective cells | 77 | 73 | N/A |  |  | Per-cell surrogate test (1,000 surrogates) | Cell |  |  |  | 26 with ON,22 with OFF |  |  |  |
| 4I,J | All tested cells | 1215 | 1096 | N/A |  |  | Descriptive | Cell |  |  |  | 28 with ON,29 with OFF | 1,215 ON cells from 28 recordings; 1,096 OFF cells from 29 recordings. |  |  |
| 4I,J | Pairwise preferred-angle separations | 49 | 46 | 159 |  |  | Descriptive | Within-recording cell pair |  |  |  | 13 with ON,15 with OFF | 96 ON pairs; 63 OFF pairs. Descriptive comparison; no inferential test reported. |  |  |
| 4I,J | DS inclusion criteria: additional cells | 16 | 12 |  |  |  | Descriptive | Cell |  |  |  | 10 with ON,11 with OFF | 150 direction-selective cells total; 122 identified automatically (61 ON, 61 OFF); 28 additional cells (16 ON, 12 OFF). |  |  |
| 4A–F | TSG dataset selection |  |  | 377 |  |  | Descriptive | Matched cell |  |  |  |  | 454 initial cells; one technically unsuccessful recording (77 cells) excluded; 377 retained. |  |  |
| **Table T1 — Figure S4** |  |  |  |  |  |  |  |  |  |  |  |  |  |  |  |
| **Panel** | **Measurement** | **n ON** | **n OFF** | **Pairs** | **P value** | **Sig.** | **Test used** | **Replicate** | **Effect** | **Units** | **Non-zero n** | **n recordings** |  |  |  |
| S4B | OFF T10 latency TSG vs control | 0 | 154 | 154 | 8.56E-14 | *** | Paired Wilcoxon, two-sided | Matched cell | -20.4618 | ms | 154 | 3 |  |  |  |
| S4B | ON T10 latency TSG vs control | 85 | 0 | 85 | 2.62E-01 | n.s. | Paired Wilcoxon, two-sided | Matched cell | -2.4646 | ms | 85 | 3 |  |  |  |
| **Table T1 — Figure 5** |  |  |  |  |  |  |  |  |  |  |  |  |  |  |  |
| **Panel** | **Measurement** | **n ON** | **n OFF** | **Pairs** | **P value** | **Sig.** | **Test used** | **Replicate** | **Effect** | **Units** | **Non-zero n** | **n recordings** | **Notes** |  |  |
| 5F | OFF evoked | 0 | 166 | 166 | 5.90E-39 | *** | Paired Wilcoxon signed-rank (two-sided; cells) | Matched cell | -0.6500 | Hz | 162 | 6 |  |  |  |
| 5F | ON evoked | 171 | 0 | 171 | 6.68E-52 | *** | Paired Wilcoxon signed-rank (two-sided; cells) | Matched cell | -0.8000 | Hz | 171 | 6 |  |  |  |
| 5G | OFF recruitment | 0 | 124 | 124 | 1.98E-13 | *** | Paired Wilcoxon signed-rank (two-sided; cells) | Matched cell | 22.8794 | percentage points | 122 | 6 | Cells with measurable recruitment in both conditions. |  |  |
| 5G | ON recruitment | 89 | 0 | 89 | 6.49E-09 | *** | Paired Wilcoxon signed-rank (two-sided; cells) | Matched cell | 24.2809 | percentage points | 87 | 6 | Cells with measurable recruitment in both conditions. |  |  |
| 5A–F | AP4 dataset selection |  |  | 388 |  |  | Descriptive | Matched cell |  |  |  |  | 390 initial cells; two continuously firing cells excluded. |  |  |
| **Table T1 — Figure S5** |  |  |  |  |  |  |  |  |  |  |  |  |  |  |  |
| **Panel** | **Measurement** | **n ON** | **n OFF** | **Pairs** | **P value** | **Sig.** | **Test used** | **Replicate** | **Effect** | **Units** | **Non-zero n** | **n recordings** | **Notes** |  |  |
| S5A | OFF baseline | 0 | 166 | 166 | 1.39E-03 | ** | Paired Wilcoxon signed-rank (two-sided; cells) | Matched cell | 0 | Hz | 108 | 6 |  |  |  |
| S5A | ON baseline | 171 | 0 | 171 | 2.27E-03 | ** | Paired Wilcoxon signed-rank (two-sided; cells) | Matched cell | 0 | Hz | 112 | 6 |  |  |  |
| S5B | OFF T50 | 0 | 112 | 112 | 4.09E-05 | *** | Paired Wilcoxon signed-rank (two-sided; cells) | Matched cell | 47.4576 | ms | 112 | 6 |  |  |  |
| **Table T1 — Figure 6** |  |  |  |  |  |  |  |  |  |  |  |  |  |  |  |
| **Panel** | **Measurement** | **n / group A** | **n / group B** | **Biological / recording units** | **Test / summary** | **Statistic / estimate** | **P value** | **Notes** |  |  |  |  |  |  |  |
| 6F | Relative BC population abundances | 766 | — | 3 | Descriptive | 10 clusters; mean + 1 SD | — | Three specimens weighted equally; descriptive abundances (mean + 1 SD); no group test. |  |  |  |  |  |  |  |
| 6G | BC transcriptomic clustering tree | 10 | — | 3 specimens (pooled cluster profiles) | Multiscale bootstrap (pvclust) | AU support; * >90%, ** >99%, *** >99.9%, **** >99.99%; NS >70–90%; ≤70% unlabelled | — |  |  |  |  |  |  |  |  |
| 6J | Relative RGC population abundances | 625 | — | 3 | Descriptive | 16 clusters; mean + 1 SD | — | Three specimens weighted equally; descriptive abundances (mean + 1 SD); no group test. |  |  |  |  |  |  |  |
| **Table T1 — Figure 7** |  |  |  |  |  |  |  |  |  |  |  |  |  |  |  |
| **Panel** | **Measurement** | **n / group A** | **n / group B** | **Biological / recording units** | **Test / summary** | **Statistic / estimate** | **P value** | **Notes** |  |  |  |  |  |  |  |
| 7C | Rod convergence of illustrated BCs |  |  | 1 | Descriptive counts |  |  | Rod convergence counted for representative illustrated BCs, not all reconstructed BCs (Methods); one EM volume. |  |  |  |  |  |  |  |
| 7E,F | BC arbor and ribbon depth profiles | 71 |  | 1 | Descriptive depth profiles |  |  | 71 BCs with somata in volume; 20 RBCs (28%); additional partial terminal systems as indicated in Fig. 7E; shaded bands mean ± 1 SEM. |  |  |  |  |  |  |  |
| 7M | RGC arbor and ribbon input depth profiles | 26 | 12 | 1 | Descriptive depth profiles | 9 OFF, 4 mixed, 13 ON; ribbons from 5 OFF, 2 mixed, 5 ON |  | Shaded bands mean ± 1 SEM; one volume. See Fig. 7M. |  |  |  |  |  |  |  |
| **Table T1 — Figure 8** |  |  |  |  |  |  |  |  |  |  |  |  |  |  |  |
| **Panel** | **Measurement** | **n / group A** | **n / group B** | **Biological / recording units** | **Test / summary** | **Statistic / estimate** | **P value** | **Notes** |  |  |  |  |  |  |  |
| 8B | PKCα/DAPI depth profiles | 5 |  | 1 | Descriptive intensity profiles |  |  | Five sections from one retina; tangentially averaged fluorescence, normalised PKCα/DAPI depth profiles. |  |  |  |  |  |  |  |
| 8E | RBC postsynaptic classes | 16 |  | 1 | Descriptive connectivity |  |  | 16 complete RBCs; mean per-RBC percentages; upper bound of two-sided 95% Student's t CI. |  |  |  |  |  |  |  |
| 8K–M | A2-like AC connectivity and depth profiles | 3 |  | 1 | Descriptive connectivity |  |  | 31/38 BC inputs from RBCs (82%); 55/69 chemical outputs to OFF BCs (80%); 23% of AC inputs at RBC dyads. Depth profiles mean ± 1 SEM. |  |  |  |  |  |  |  |
| 8N | A2-like AC BC outputs and inputs | 51 | 38 | 1 | Descriptive contacts |  |  | 51 subtype-assigned OFF BC contacts (16 partners); 38 BC input contacts (10 partners). Four additional OFF BC output contacts in K could not be assigned to subtype; excluded from N. Points = individual BCs. |  |  |  |  |  |  |  |
| **Table T1 — Figure S8** |  |  |  |  |  |  |  |  |  |  |  |  |  |  |  |
| **Panel** | **Measurement** | **n / group A** | **n / group B** | **Biological / recording units** | **Test / summary** | **Statistic / estimate** | **P value** | **Notes** |  |  |  |  |  |  |  |
| S8B | Cx36 puncta depth profiles | 3 |  | 1 retina | Descriptive puncta density |  |  | Three sections from one catshark retina; Cx36-positive puncta quantified by retinal depth. |  |  |  |  |  |  |  |
| S8C–E | AC transcriptomic alignment | 16 | 42 |  | Descriptive SAMap | 16 catshark clusters; 42 mouse orthotypes |  | Strong A2 (C1) and SAC (C14) correspondences; weaker, mixed A17-like mapping involving C6–C8. Maximum 100 nuclei per cluster for SAMap. |  |  |  |  |  |  |  |
| **Table T1 — Figure 9** |  |  |  |  |  |  |  |  |  |  |  |  |  |  |  |
| **Panel** | **Measurement** | **n / group A** | **n / group B** | **Biological / recording units** | **Test / summary** | **Statistic / estimate** | **P value** | **Notes** |  |  |  |  |  |  |  |
| 9C | A17-like AC input/output and partner counts | 16 |  | 1 | Descriptive connectivity | 3 soma-containing + 13 truncated |  | All 16 annotated reconstructions included. See Fig. S9G,H. |  |  |  |  |  |  |  |
| 9F | TH/DAPI depth profiles | 1 |  | 1 | Descriptive intensity profiles |  |  | One section from one retina; tangentially averaged fluorescence; normalised TH/DAPI IPL profiles. |  |  |  |  |  |  |  |
| 9G | IPAC depth profiles | 1 |  | 1 | Descriptive connectivity |  |  | One reconstructed IPAC, one volume; input/output depth profiles by partner class. Descriptive single-cell connectivity; no group test. |  |  |  |  |  |  |  |
| **Table T1 — Figure S9** |  |  |  |  |  |  |  |  |  |  |  |  |  |  |  |
| **Panel** | **Measurement** | **n / group A** | **n / group B** | **Biological / recording units** | **Test / summary** | **Statistic / estimate** | **P value** | **Notes** |  |  |  |  |  |  |  |
| S9A–F | Combined AP4 + TSG dataset | 141 |  | 2 | Descriptive matched cells |  |  | 142 initial units; one persistently firing cell excluded; n=2 recordings. |  |  |  |  |  |  |  |
| S9G | Output-only PCA, A17-like reconstructions | 9 | 7 | 1 | Descriptive PCA | PC1 68.1514%; PC2 26.4650%; total 94.6163% |  | 16 reconstructions: 3 soma-containing and 13 truncated. Four output fractions (RBC, ON BC, AC, RGC); mean-centred, unscaled. |  |  |  |  |  |  |  |
| S9G | Output-only k-means (k=2–4) | 9 | 7 | 1 | Exploratory clustering | k=2: 0.4481; k=3: 0.4750; k=4: 0.3911 |  | Mean silhouette; k=2 agreement 16/16 with proposed groups. The silhouette is higher at k=3, so k=2 is not uniquely supported. |  |  |  |  |  |  |  |
| S9G | Combined normalised features, k-means (k=2–4) | 9 | 7 | 1 | Exploratory robustness | k=2: 0.3060; k=3: 0.3258; k=4: 0.3027 |  | 13 features, blockwise fractions. PCA: PC1 46.5216%; PC2 23.3556%; k=2 agreement 16/16. |  |  |  |  |  |  |  |
| S9G | Truncated-only output PCA and k-means | 6 | 7 | 1 | Exploratory robustness | PC1 61.7230%; PC2 31.2586%; total 92.9816% |  | Excludes 3 complete reconstructions. Silhouette k=2: 0.3746; k=3: 0.4355; k=4: 0.4021. k=2 agreement 13/13. |  |  |  |  |  |  |  |
| S9G | Output-only Ward clustering | 9 | 7 | 1 | Exploratory robustness | 15/16 agreement |  | Truncated only: 13/13 agreement. Same reconstruction volume; exploratory, not independent validation. |  |  |  |  |  |  |  |
| S9H | Fraction of outputs directed to RBCs | 9 | 7 | 1 | Descriptive group contrast | 33.33–75.00% vs 0–11.11% |  | Group 1: 3 complete and 6 truncated; group 2: 7 truncated. No independent P value because outputs define groups. |  |  |  |  |  |  |  |

**Supplementary Table S2.**
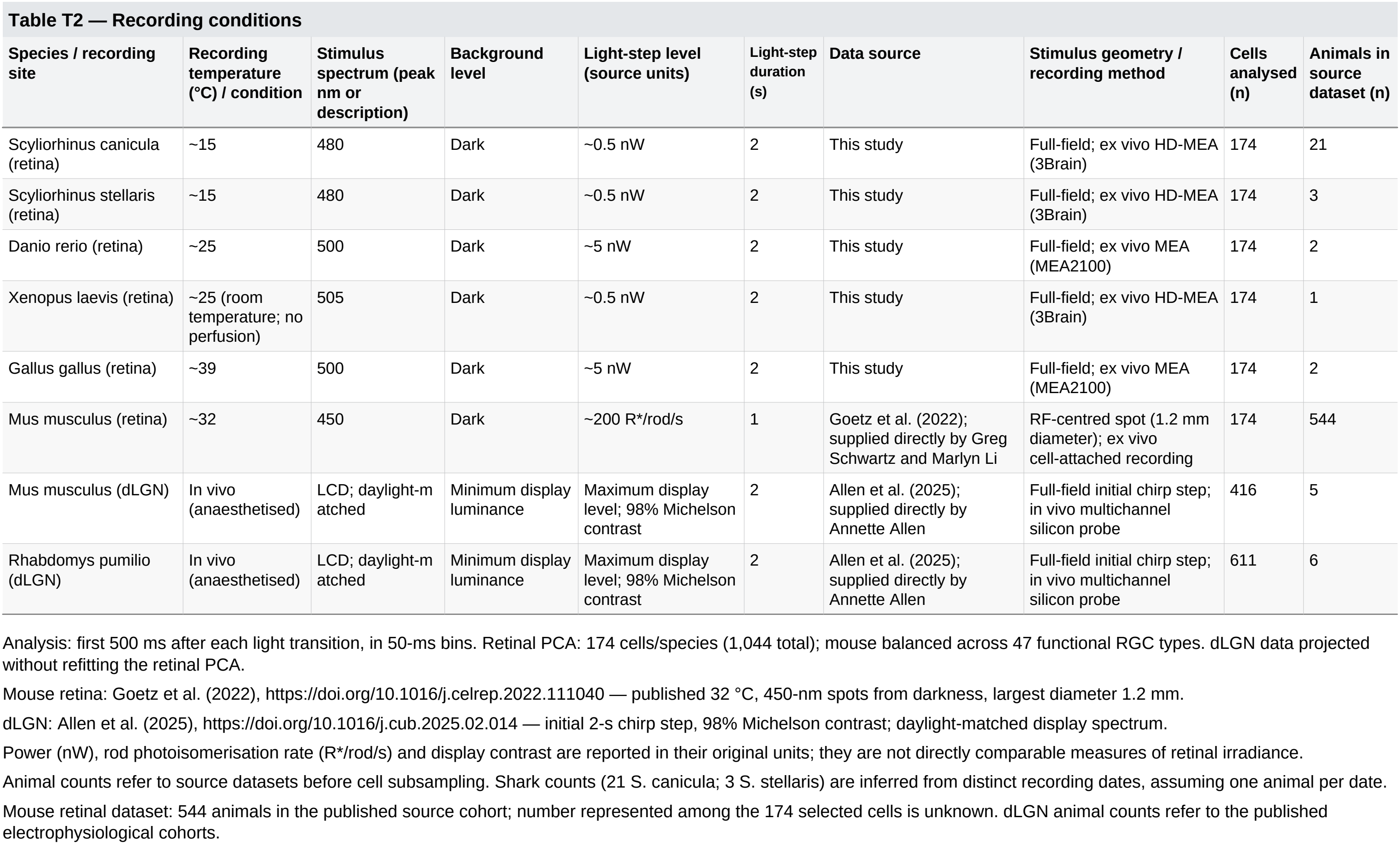
Recording and stimulus conditions for cross-species comparisons. Summary of animal numbers, recording temperatures, stimulus intensities and durations for the retinal and dLGN datasets analysed in Figure 1.

**Supplementary Table S3.**
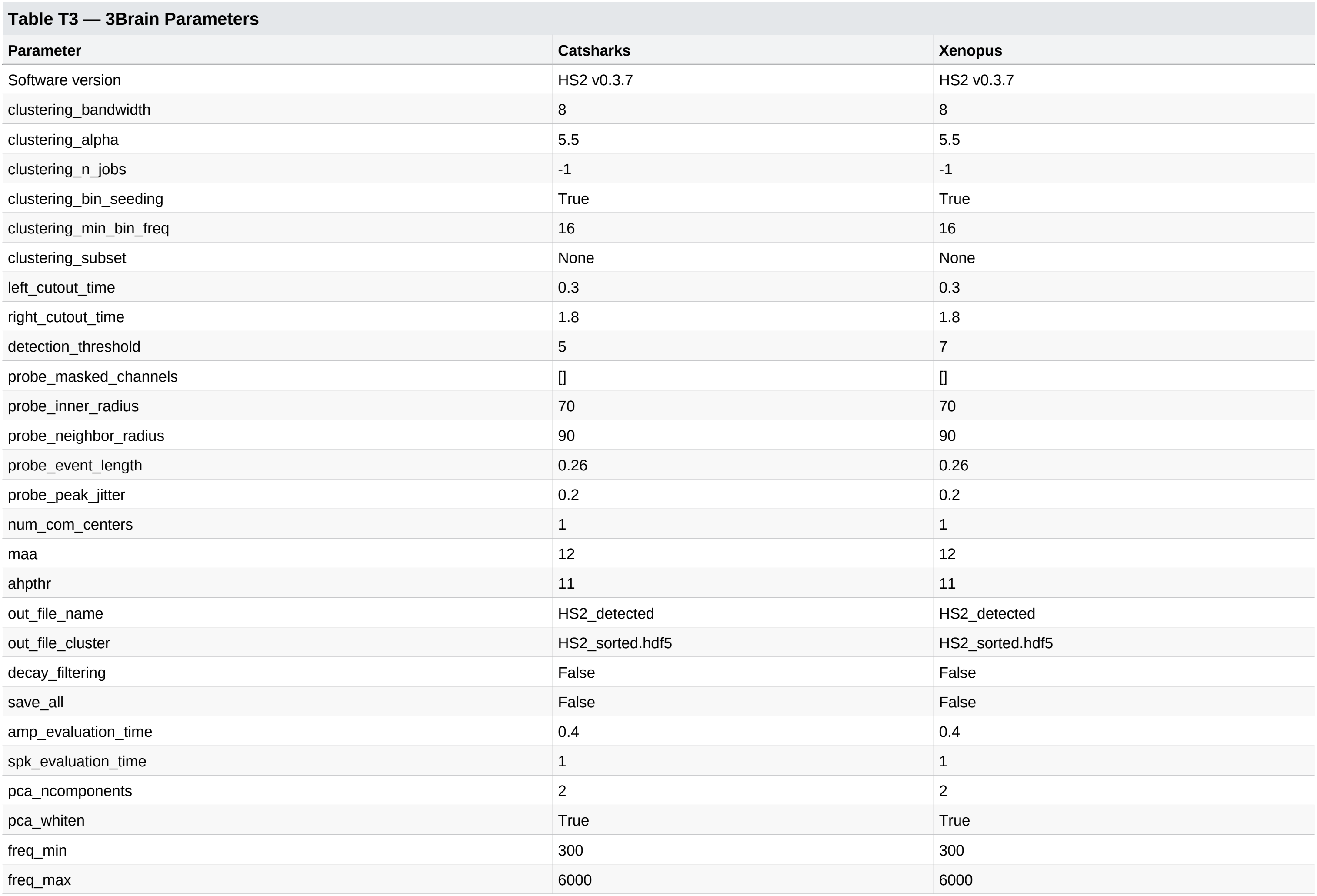
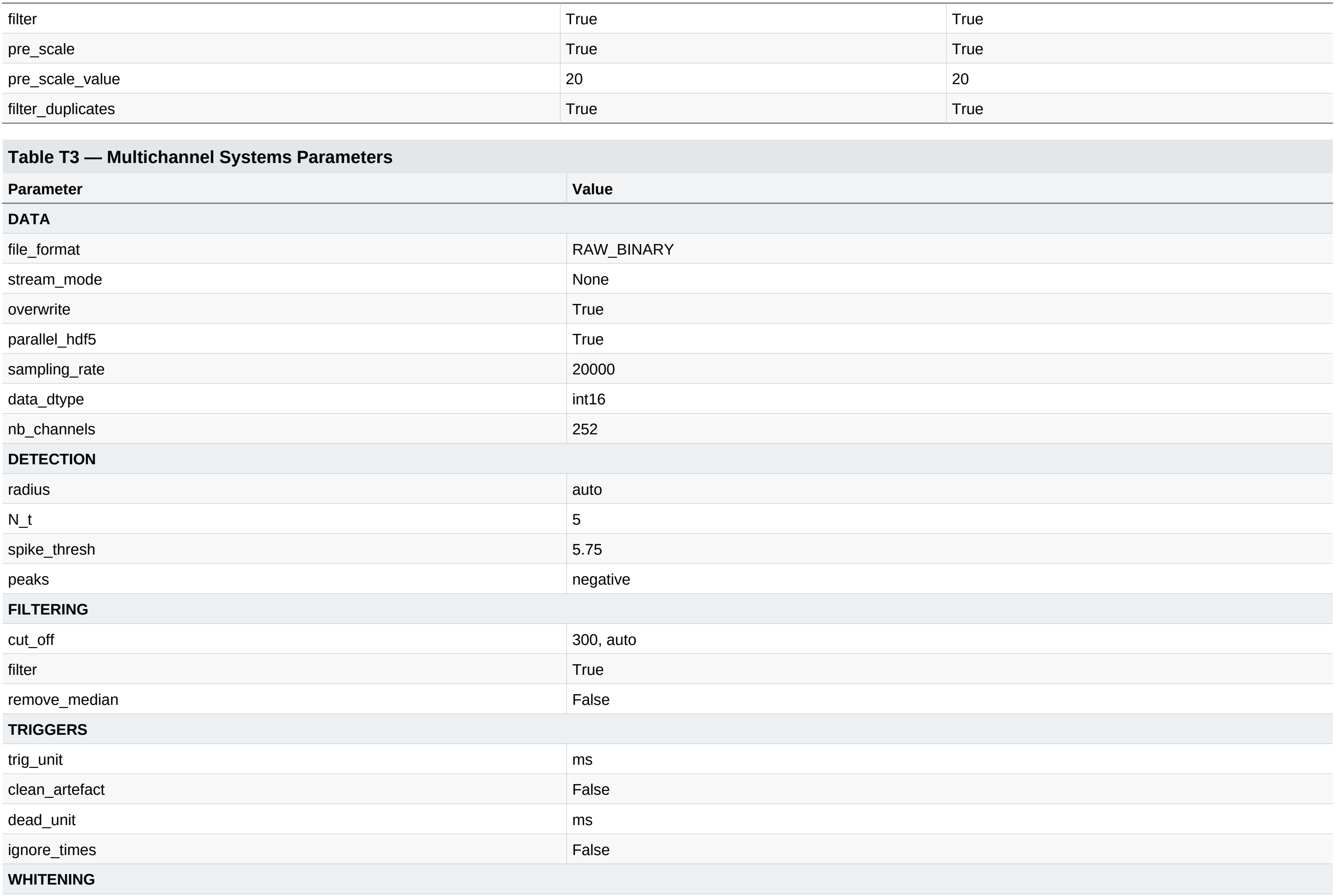
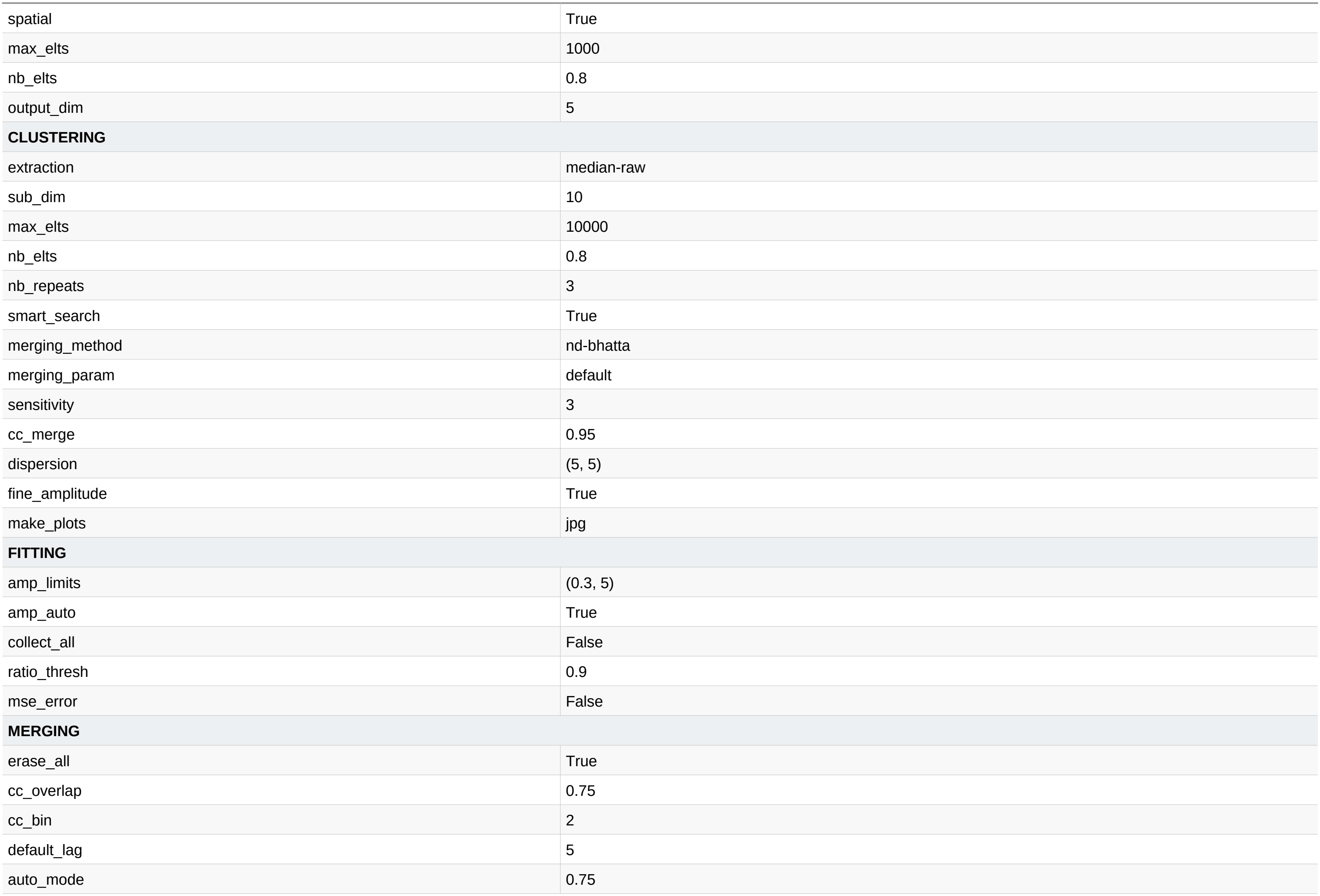
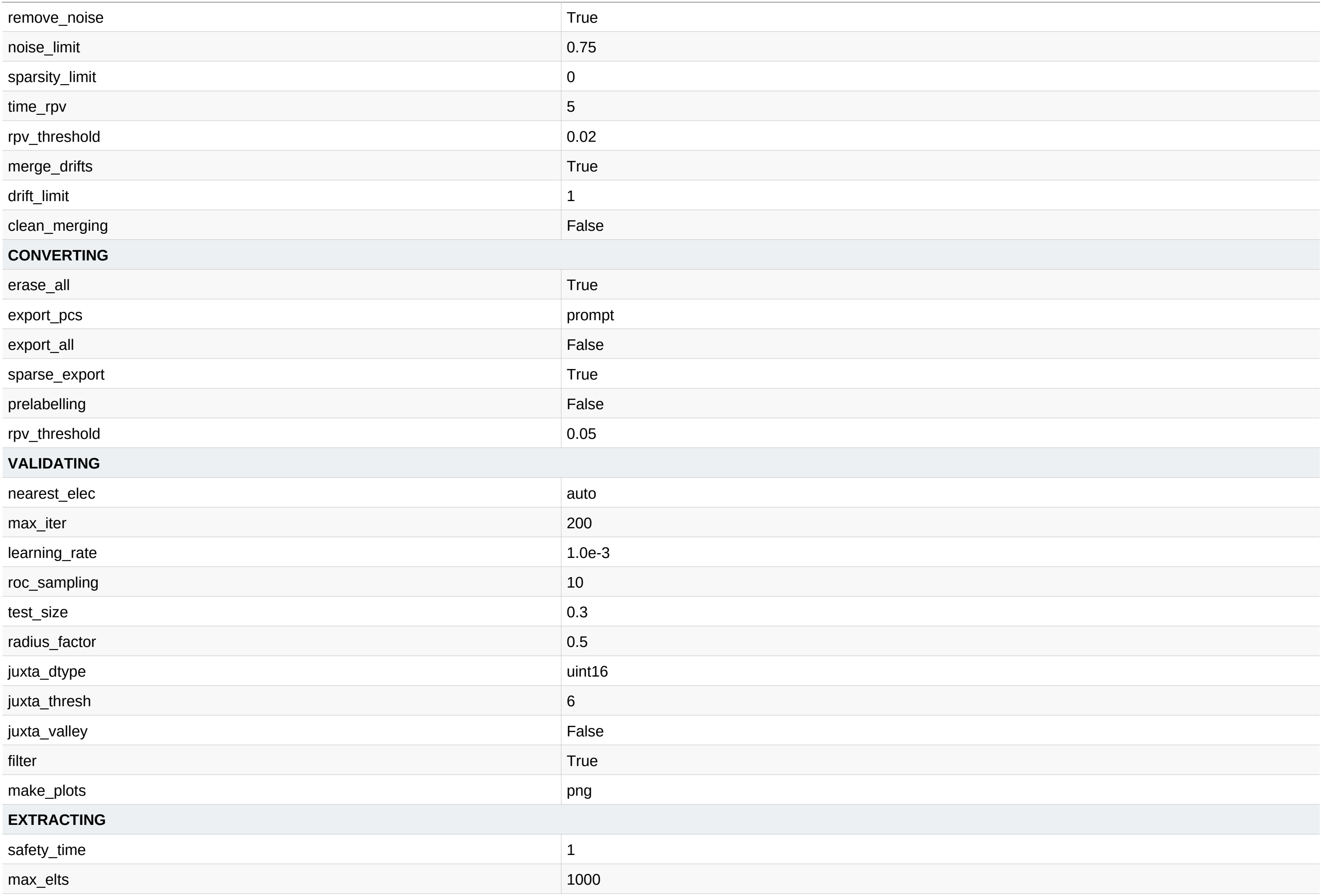
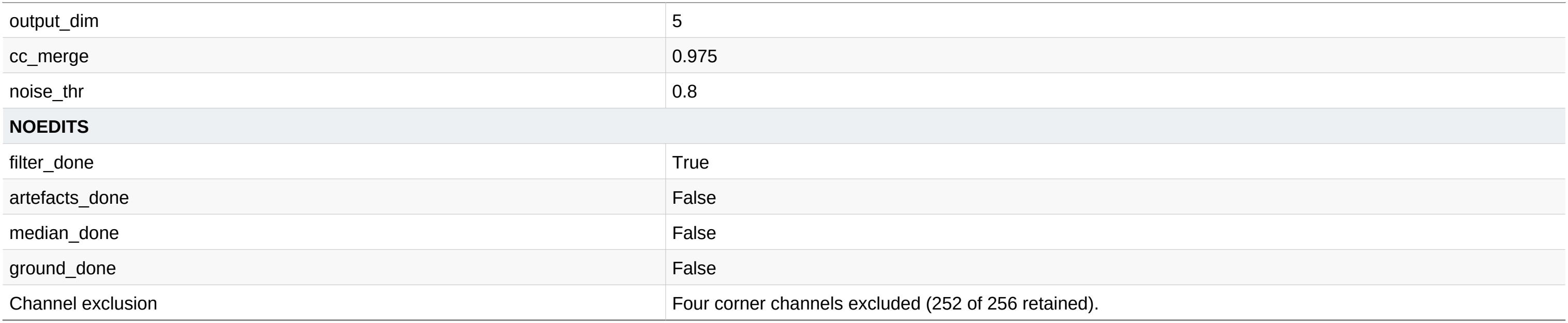
Spike-sorting parameters.

| **Parameter** | **Catsharks** | **Xenopus** |
|---|---|---|
| Software version | HS2 v0.3.7 | HS2 v0.3.7 |
| clustering_bandwidth | 8 | 8 |
| clustering_alpha | 5.5 | 5.5 |
| clustering_n_jobs | -1 | -1 |
| clustering_bin_seeding | True | True |
| clustering_min_bin_freq | 16 | 16 |
| clustering_subset | None | None |
| left_cutout_time | 0.3 | 0.3 |
| right_cutout_time | 1.8 | 1.8 |
| detection_threshold | 5 | 7 |
| probe_masked_channels | [] | [] |
| probe_inner_radius | 70 | 70 |
| probe_neighbor_radius | 90 | 90 |
| probe_event_length | 0.26 | 0.26 |
| probe_peak_jitter | 0.2 | 0.2 |
| num_com_centers | 1 | 1 |
| maa | 12 | 12 |
| ahpthr | 11 | 11 |
| out_file_name | HS2_detected | HS2_detected |
| out_file_cluster | HS2_sorted.hdf5 | HS2_sorted.hdf5 |
| decay_filtering | False | False |
| save_all | False | False |
| amp_evaluation_time | 0.4 | 0.4 |
| spk_evaluation_time | 1 | 1 |
| pca_ncomponents | 2 | 2 |
| pca_whiten | True | True |
| freq_min | 300 | 300 |
| freq_max | 6000 | 6000 |
| filter | True | True |
| pre_scale | True | True |
| pre_scale_value | 20 | 20 |
| filter_duplicates | True | True |
| **Table T3 — Multichannel Systems Parameters** |  |  |
| **Parameter** | **Value** |  |
| **DATA** |  |  |
| file_format | RAW_BINARY |  |
| stream_mode | None |  |
| overwrite | True |  |
| parallel_hdf5 | True |  |
| sampling_rate | 20000 |  |
| data_dtype | int16 |  |
| nb_channels | 252 |  |
| **DETECTION** |  |  |
| radius | auto |  |
| N_t | 5 |  |
| spike_thresh | 5.75 |  |
| peaks | negative |  |
| **FILTERING** |  |  |
| cut_off | 300, auto |  |
| filter | True |  |
| remove_median | False |  |
| **TRIGGERS** |  |  |
| trig_unit | ms |  |
| clean_artefact | False |  |
| dead_unit | ms |  |
| ignore_times | False |  |
| **WHITENING** |  |  |
| spatial | True |  |
| max_elts | 1000 |  |
| nb_elts | 0.8 |  |
| output_dim | 5 |  |
| **CLUSTERING** |  |  |
| extraction | median-raw |  |
| sub_dim | 10 |  |
| max_elts | 10000 |  |
| nb_elts | 0.8 |  |
| nb_repeats | 3 |  |
| smart_search | True |  |
| merging_method | nd-bhatta |  |
| merging_param | default |  |
| sensitivity | 3 |  |
| cc_merge | 0.95 |  |
| dispersion | (5, 5) |  |
| fine_amplitude | True |  |
| make_plots | jpg |  |
| **FITTING** |  |  |
| amp_limits | (0.3, 5) |  |
| amp_auto | True |  |
| collect_all | False |  |
| ratio_thresh | 0.9 |  |
| mse_error | False |  |
| **MERGING** |  |  |
| erase_all | True |  |
| cc_overlap | 0.75 |  |
| cc_bin | 2 |  |
| default_lag | 5 |  |
| auto_mode | 0.75 |  |
| remove_noise | True |  |
| noise_limit | 0.75 |  |
| sparsity_limit | 0 |  |
| time_rpv | 5 |  |
| rpv_threshold | 0.02 |  |
| merge_drifts | True |  |
| drift_limit | 1 |  |
| clean_merging | False |  |
| **CONVERTING** |  |  |
| erase_all | True |  |
| export_pcs | prompt |  |
| export_all | False |  |
| sparse_export | True |  |
| prelabelling | False |  |
| rpv_threshold | 0.05 |  |
| **VALIDATING** |  |  |
| nearest_elec | auto |  |
| max_iter | 200 |  |
| learning_rate | 1.0e-3 |  |
| roc_sampling | 10 |  |
| test_size | 0.3 |  |
| radius_factor | 0.5 |  |
| juxta_dtype | uint16 |  |
| juxta_thresh | 6 |  |
| juxta_valley | False |  |
| filter | True |  |
| make_plots | png |  |
| **EXTRACTING** |  |  |
| safety_time | 1 |  |
| max_elts | 1000 |  |
| output_dim | 5 |  |
| cc_merge | 0.975 |  |
| noise_thr | 0.8 |  |
| **NOEDITS** |  |  |
| filter_done | True |  |
| artefacts_done | False |  |
| median_done | False |  |
| ground_done | False |  |
| Channel exclusion | Four corner channels excluded (252 of 256 retained). |  |

**Supplementary Table S4.**
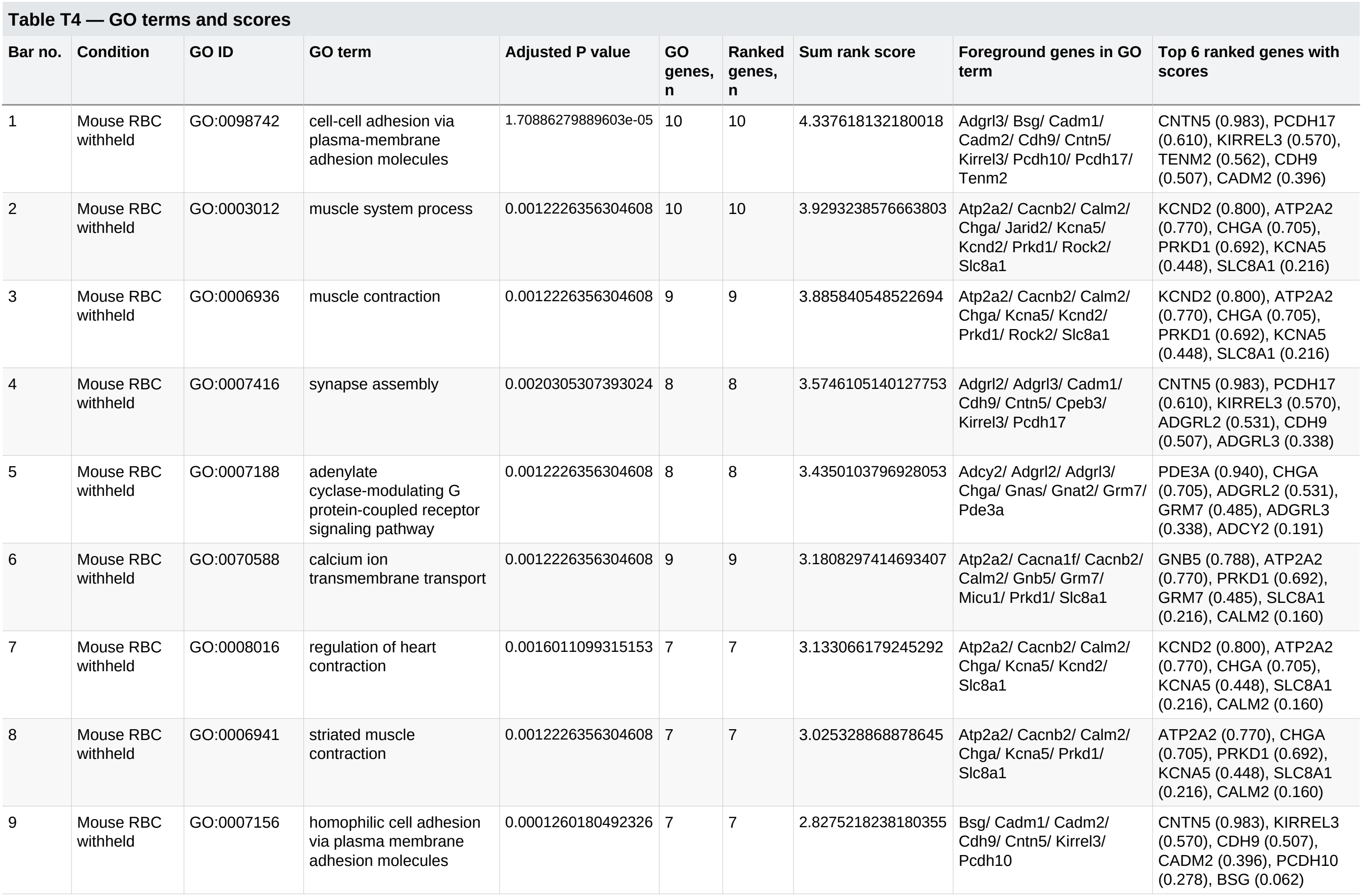
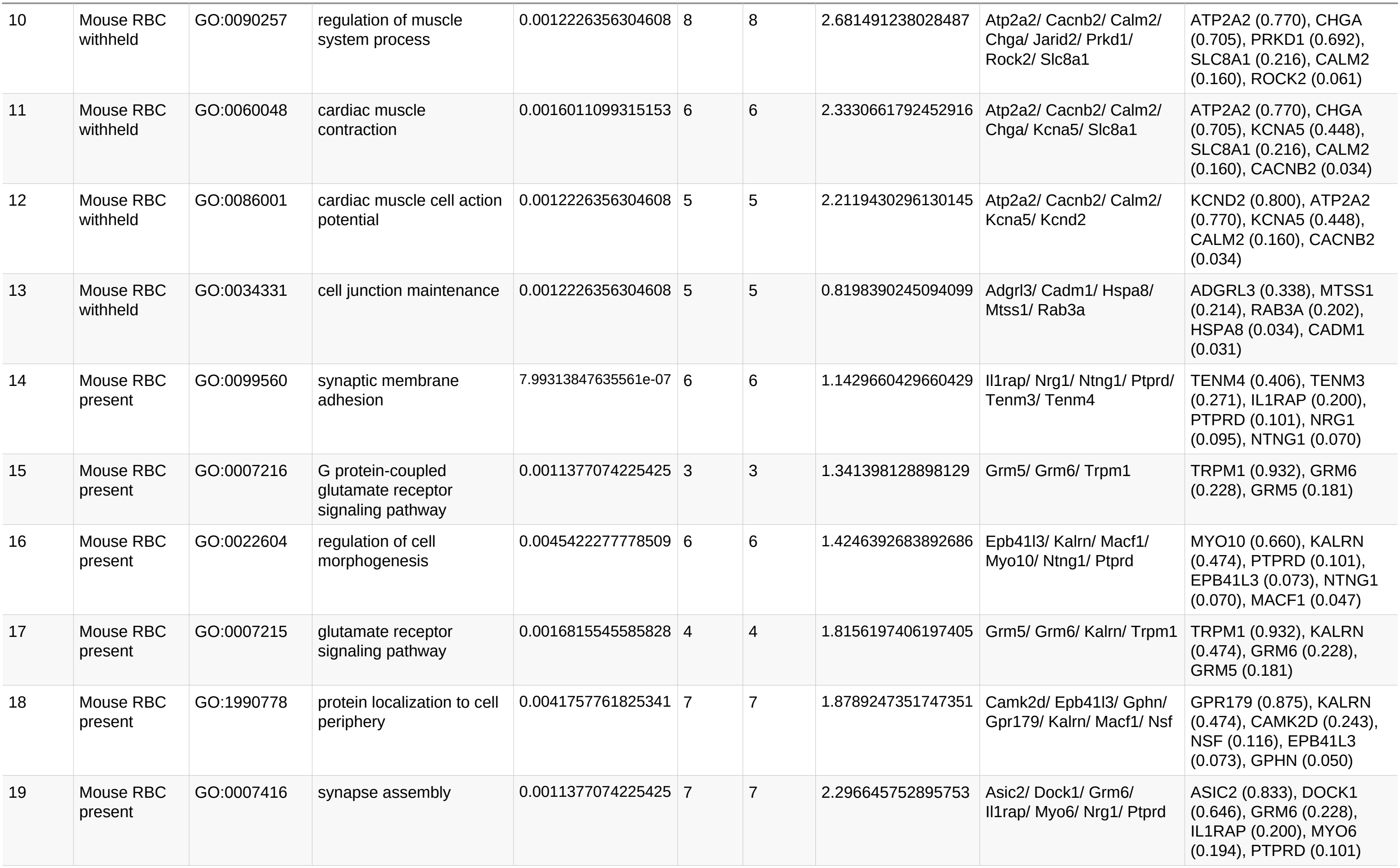
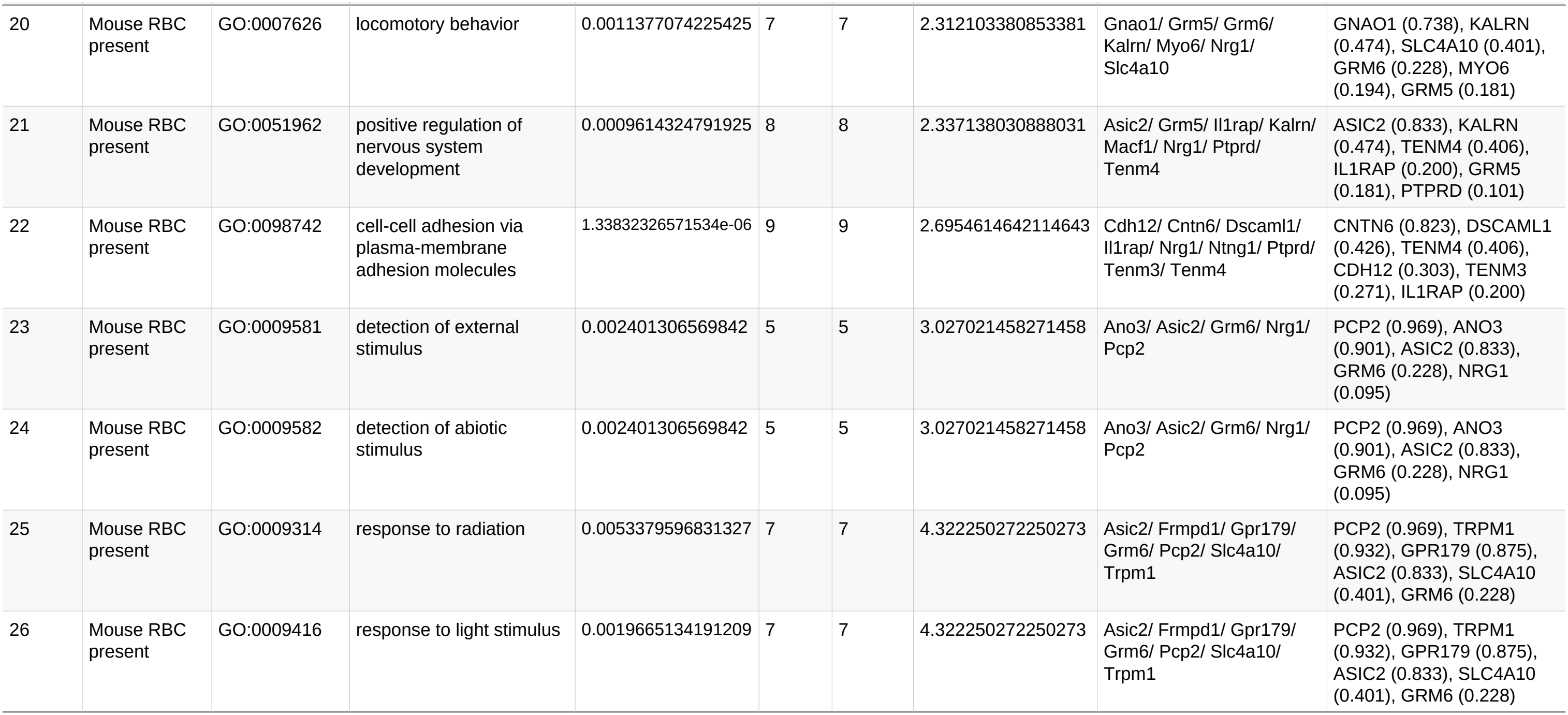
RBC cross-species mapping analysis. Gene lists and GO-term scores for the RBC cross-species mapping analyses, including the GO terms, contributing mouse genes and scores underlying Fig. 8D. Bar position is given from top to bottom.

| **Bar no.** | **Condition** | **GO ID** | **GO term** | **Adjusted P value** | **GO genes, n** | **Ranked genes, n** | **Sum rank score** | **Foreground genes in GO term** | **Top 6 ranked genes with scores** |
|---|---|---|---|---|---|---|---|---|---|
| 1 | Mouse RBC withheld | GO:0098742 | cell-cell adhesion via plasma-membrane adhesion molecules | 1.70886279889603e-05 | 10 | 10 | 4.337618132180018 | Adgrl3/ Bsg/ Cadm1/ Cadm2/ Cdh9/ Cntn5/ Kirrel3/ Pcdh10/ Pcdh17/ Tenm2 | CNTN5 (0.983), PCDH17 (0.610), KIRREL3 (0.570), TENM2 (0.562), CDH9 (0.507), CADM2 (0.396) |
| 2 | Mouse RBC withheld | GO:0003012 | muscle system process | 0.0012226356304608 | 10 | 10 | 3.9293238576663803 | Atp2a2/ Cacnb2/ Calm2/ Chga/ Jarid2/ Kcna5/ Kcnd2/ Prkd1/ Rock2/ Slc8a1 | KCND2 (0.800), ATP2A2 (0.770), CHGA (0.705), PRKD1 (0.692), KCNA5 (0.448), SLC8A1 (0.216) |
| 3 | Mouse RBC withheld | GO:0006936 | muscle contraction | 0.0012226356304608 | 9 | 9 | 3.885840548522694 | Atp2a2/ Cacnb2/ Calm2/ Chga/ Kcna5/ Kcnd2/ Prkd1/ Rock2/ Slc8a1 | KCND2 (0.800), ATP2A2 (0.770), CHGA (0.705), PRKD1 (0.692), KCNA5 (0.448), SLC8A1 (0.216) |
| 4 | Mouse RBC withheld | GO:0007416 | synapse assembly | 0.0020305307393024 | 8 | 8 | 3.5746105140127753 | Adgrl2/ Adgrl3/ Cadm1/ Cdh9/ Cntn5/ Cpeb3/ Kirrel3/ Pcdh17 | CNTN5 (0.983), PCDH17 (0.610), KIRREL3 (0.570), ADGRL2 (0.531), CDH9 (0.507), ADGRL3 (0.338) |
| 5 | Mouse RBC withheld | GO:0007188 | adenylate cyclase-modulating G protein-coupled receptor signaling pathway | 0.0012226356304608 | 8 | 8 | 3.4350103796928053 | Adcy2/ Adgrl2/ Adgrl3/ Chga/ Gnas/ Gnat2/ Grm7/ Pde3a | PDE3A (0.940), CHGA (0.705), ADGRL2 (0.531), GRM7 (0.485), ADGRL3 (0.338), ADCY2 (0.191) |
| 6 | Mouse RBC withheld | GO:0070588 | calcium ion transmembrane transport | 0.0012226356304608 | 9 | 9 | 3.1808297414693407 | Atp2a2/ Cacna1f/ Cacnb2/ Calm2/ Gnb5/ Grm7/ Micu1/ Prkd1/ Slc8a1 | GNB5 (0.788), ATP2A2 (0.770), PRKD1 (0.692), GRM7 (0.485), SLC8A1 (0.216), CALM2 (0.160) |
| 7 | Mouse RBC withheld | GO:0008016 | regulation of heart contraction | 0.0016011099315153 | 7 | 7 | 3.133066179245292 | Atp2a2/ Cacnb2/ Calm2/ Chga/ Kcna5/ Kcnd2/ Slc8a1 | KCND2 (0.800), ATP2A2 (0.770), CHGA (0.705), KCNA5 (0.448), SLC8A1 (0.216), CALM2 (0.160) |
| 8 | Mouse RBC withheld | GO:0006941 | striated muscle contraction | 0.0012226356304608 | 7 | 7 | 3.025328868878645 | Atp2a2/ Cacnb2/ Calm2/ Chga/ Kcna5/ Prkd1/ Slc8a1 | ATP2A2 (0.770), CHGA (0.705), PRKD1 (0.692), KCNA5 (0.448), SLC8A1 (0.216), CALM2 (0.160) |
| 9 | Mouse RBC withheld | GO:0007156 | homophilic cell adhesion via plasma membrane adhesion molecules | 0.0001260180492326 | 7 | 7 | 2.8275218238180355 | Bsg/ Cadm1/ Cadm2/ Cdh9/ Cntn5/ Kirrel3/ Pcdh10 | CNTN5 (0.983), KIRREL3 (0.570), CDH9 (0.507), CADM2 (0.396), PCDH10 (0.278), BSG (0.062) |
| 10 | Mouse RBC withheld | GO:0090257 | regulation of muscle system process | 0.0012226356304608 | 8 | 8 | 2.681491238028487 | Atp2a2/ Cacnb2/ Calm2/ Chga/ Jarid2/ Prkd1/ Rock2/ Slc8a1 | ATP2A2 (0.770), CHGA (0.705), PRKD1 (0.692), SLC8A1 (0.216), CALM2 (0.160), ROCK2 (0.061) |
| 11 | Mouse RBC withheld | GO:0060048 | cardiac muscle contraction | 0.0016011099315153 | 6 | 6 | 2.3330661792452916 | Atp2a2/ Cacnb2/ Calm2/ Chga/ Kcna5/ Slc8a1 | ATP2A2 (0.770), CHGA (0.705), KCNA5 (0.448), SLC8A1 (0.216), CALM2 (0.160), CACNB2 (0.034) |
| 12 | Mouse RBC withheld | GO:0086001 | cardiac muscle cell action potential | 0.0012226356304608 | 5 | 5 | 2.2119430296130145 | Atp2a2/ Cacnb2/ Calm2/ Kcna5/ Kcnd2 | KCND2 (0.800), ATP2A2 (0.770), KCNA5 (0.448), CALM2 (0.160), CACNB2 (0.034) |
| 13 | Mouse RBC withheld | GO:0034331 | cell junction maintenance | 0.0012226356304608 | 5 | 5 | 0.8198390245094099 | Adgrl3/ Cadm1/ Hspa8/ Mtss1/ Rab3a | ADGRL3 (0.338), MTSS1 (0.214), RAB3A (0.202), HSPA8 (0.034), CADM1 (0.031) |
| 14 | Mouse RBC present | GO:0099560 | synaptic membrane adhesion | 7.99313847635561e-07 | 6 | 6 | 1.1429660429660429 | Il1rap/ Nrg1/ Ntng1/ Ptprd/ Tenm3/ Tenm4 | TENM4 (0.406), TENM3 (0.271), IL1RAP (0.200), PTPRD (0.101), NRG1 (0.095), NTNG1 (0.070) |
| 15 | Mouse RBC present | GO:0007216 | G protein-coupled glutamate receptor signaling pathway | 0.0011377074225425 | 3 | 3 | 1.341398128898129 | Grm5/ Grm6/ Trpm1 | TRPM1 (0.932), GRM6 (0.228), GRM5 (0.181) |
| 16 | Mouse RBC present | GO:0022604 | regulation of cell morphogenesis | 0.0045422277778509 | 6 | 6 | 1.4246392683892686 | Epb41l3/ Kalrn/ Macf1/ Myo10/ Ntng1/ Ptprd | MYO10 (0.660), KALRN (0.474), PTPRD (0.101), EPB41L3 (0.073), NTNG1 (0.070), MACF1 (0.047) |
| 17 | Mouse RBC present | GO:0007215 | glutamate receptor signaling pathway | 0.0016815545585828 | 4 | 4 | 1.8156197406197405 | Grm5/ Grm6/ Kalrn/ Trpm1 | TRPM1 (0.932), KALRN (0.474), GRM6 (0.228), GRM5 (0.181) |
| 18 | Mouse RBC present | GO:1990778 | protein localization to cell periphery | 0.0041757761825341 | 7 | 7 | 1.8789247351747351 | Camk2d/ Epb41l3/ Gphn/ Gpr179/ Kalrn/ Macf1/ Nsf | GPR179 (0.875), KALRN (0.474), CAMK2D (0.243), NSF (0.116), EPB41L3 (0.073), GPHN (0.050) |
| 19 | Mouse RBC present | GO:0007416 | synapse assembly | 0.0011377074225425 | 7 | 7 | 2.296645752895753 | Asic2/ Dock1/ Grm6/ Il1rap/ Myo6/ Nrg1/ Ptprd | ASIC2 (0.833), DOCK1 (0.646), GRM6 (0.228), IL1RAP (0.200), MYO6 (0.194), PTPRD (0.101) |
| 20 | Mouse RBC present | GO:0007626 | locomotory behavior | 0.0011377074225425 | 7 | 7 | 2.312103380853381 | Gnao1/ Grm5/ Grm6/ Kalrn/ Myo6/ Nrg1/ Slc4a10 | GNAO1 (0.738), KALRN (0.474), SLC4A10 (0.401), GRM6 (0.228), MYO6 (0.194), GRM5 (0.181) |
| 21 | Mouse RBC present | GO:0051962 | positive regulation of nervous system development | 0.0009614324791925 | 8 | 8 | 2.337138030888031 | Asic2/ Grm5/ Il1rap/ Kalrn/ Macf1/ Nrg1/ Ptprd/ Tenm4 | ASIC2 (0.833), KALRN (0.474), TENM4 (0.406), IL1RAP (0.200), GRM5 (0.181), PTPRD (0.101) |
| 22 | Mouse RBC present | GO:0098742 | cell-cell adhesion via plasma-membrane adhesion molecules | 1.33832326571534e-06 | 9 | 9 | 2.6954614642114643 | Cdh12/ Cntn6/ Dscaml1/ Il1rap/ Nrg1/ Ntng1/ Ptprd/ Tenm3/ Tenm4 | CNTN6 (0.823), DSCAML1 (0.426), TENM4 (0.406), CDH12 (0.303), TENM3 (0.271), IL1RAP (0.200) |
| 23 | Mouse RBC present | GO:0009581 | detection of external stimulus | 0.002401306569842 | 5 | 5 | 3.027021458271458 | Ano3/ Asic2/ Grm6/ Nrg1/ Pcp2 | PCP2 (0.969), ANO3 (0.901), ASIC2 (0.833), GRM6 (0.228), NRG1 (0.095) |
| 24 | Mouse RBC present | GO:0009582 | detection of abiotic stimulus | 0.002401306569842 | 5 | 5 | 3.027021458271458 | Ano3/ Asic2/ Grm6/ Nrg1/ Pcp2 | PCP2 (0.969), ANO3 (0.901), ASIC2 (0.833), GRM6 (0.228), NRG1 (0.095) |
| 25 | Mouse RBC present | GO:0009314 | response to radiation | 0.0053379596831327 | 7 | 7 | 4.322250272250273 | Asic2/ Frmpd1/ Gpr179/ Grm6/ Pcp2/ Slc4a10/ Trpm1 | PCP2 (0.969), TRPM1 (0.932), GPR179 (0.875), ASIC2 (0.833), SLC4A10 (0.401), GRM6 (0.228) |
| 26 | Mouse RBC present | GO:0009416 | response to light stimulus | 0.0019665134191209 | 7 | 7 | 4.322250272250273 | Asic2/ Frmpd1/ Gpr179/ Grm6/ Pcp2/ Slc4a10/ Trpm1 | PCP2 (0.969), TRPM1 (0.932), GPR179 (0.875), ASIC2 (0.833), SLC4A10 (0.401), GRM6 (0.228) |

## References and Notes

1. R. J. V. Roberts, S. Pop, L. L. Prieto-Godino, Evolution of central neural circuits: state of the art and perspectives. Nat. Rev. Neurosci. 23, 725—743 (2022).

2. D. Arendt, The evolution of cell types in animals: emerging principles from molecular studies. Nat Rev Genet 9, 868–882 (2008).

3. T. E. Bakken, N. L. Jorstad, Q. Hu, B. B. Lake, W. Tian, B. E. Kalmbach, M. Crow, R. D. Hodge, F. M. Krienen, S. A. Sorensen, J. Eggermont, Z. Yao, B. D. Aevermann, A. I. Aldridge, A. Bartlett, D. Bertagnolli, T. Casper, R. G. Castanon, K. Crichton, T. L. Daigle, R. Dalley, N. Dee, N. Dembrow, D. Diep, S.-L. Ding, W. Dong, R. Fang, S. Fischer, M. Goldman, J. Goldy, L. T. Graybuck, B. R. Herb, X. Hou, J. Kancherla, M. Kroll, K. Lathia, B. van Lew, Y. E. Li, C. S. Liu, H. Liu, J. D. Lucero, A. Mahurkar, D. McMillen, J. A. Miller, M. Moussa, J. R. Nery, P. R. Nicovich, S.-Y. Niu, J. Orvis, J. K. Osteen, S. Owen, C. R. Palmer, T. Pham, N. Plongthongkum, O. Poirion, N. M. Reed, C. Rimorin, A. Rivkin, W. J. Romanow, A. E. Sedeño-Cortés, K. Siletti, S. Somasundaram, J. Sulc, M. Tieu, A. Torkelson, H. Tung, X. Wang, F. Xie, A. M. Yanny, R. Zhang, S. A. Ament, M. M. Behrens, H. C. Bravo, J. Chun, A. Dobin, J. Gillis, R. Hertzano, P. R. Hof, T. Höllt, G. D. Horwitz, C. D. Keene, P. V. Kharchenko, A. L. Ko, B. P. Lelieveldt, C. Luo, E. A. Mukamel, A. Pinto-Duarte, S. Preissl, A. Regev, B. Ren, R. H. Scheuermann, K. Smith, W. J. Spain, O. R. White, C. Koch, M. Hawrylycz, B. Tasic, E. Z. Macosko, S. A. McCarroll, J. T. Ting, H. Zeng, K. Zhang, G. Feng, J. R. Ecker, S. Linnarsson, E. S. Lein, Comparative cellular analysis of motor cortex in human, marmoset and mouse. Nature 598, 111–119 (2021).

4. J. Hahn, A. Monavarfeshani, M. Qiao, A. H. Kao, Y. Kölsch, A. Kumar, V. P. Kunze, A. M. Rasys, R. Richardson, J. B. Wekselblatt, H. Baier, R. J. Lucas, W. Li, M. Meister, J. T. Trachtenberg, W. Yan, Y.-R. Peng, J. R. Sanes, K. Shekhar, Evolution of neuronal cell classes and types in the vertebrate retina. Nature 624, 415–424 (2023).

5. R. D. Hodge, T. E. Bakken, J. A. Miller, K. A. Smith, E. R. Barkan, L. T. Graybuck, J. L. Close, B. Long, N. Johansen, O. Penn, Z. Yao, J. Eggermont, T. Höllt, B. P. Levi, S. I. Shehata, B. Aevermann, A. Beller, D. Bertagnolli, K. Brouner, T. Casper, C. Cobbs, R. Dalley, N. Dee, S.-L. Ding, R. G. Ellenbogen, O. Fong, E. Garren, J. Goldy, R. P. Gwinn, D. Hirschstein, C. D. Keene, M. Keshk, A. L. Ko, K. Lathia, A. Mahfouz, Z. Maltzer, M. McGraw, T. N. Nguyen, J. Nyhus, J. G. Ojemann, A. Oldre, S. Parry, S. Reynolds, C. Rimorin, N. V. Shapovalova, S. Somasundaram, A. Szafer, E. R. Thomsen, M. Tieu, G. Quon, R. H. Scheuermann, R. Yuste, S. M. Sunkin, B. Lelieveldt, D. Feng, L. Ng, A. Bernard, M. Hawrylycz, J. W. Phillips, B. Tasic, H. Zeng, A. R. Jones, C. Koch, E. S. Lein, Conserved cell types with divergent features in human versus mouse cortex. Nature 573, 61–68 (2019).

6. R. J. V. Roberts, C. Giez, S. Dhawan, S. Pang, N. Randel, Z. Lu, H. Gong, L. Dekens, J. D. Frisco, C. S. Xu, H. F. Hess, M. Zlatic, A. Cardona, L. L. Prieto-Godino, Cross-species comparative connectomics reveals the evolution of an olfactory circuit. bioRxiv [Preprint] (2025). 10.1101/2025.06.11.659158.

7. D. Tommasini, A. Monavarfeshani, V. Dinesh, J. Hahn, J. Tangeman, O. Marre, S. Blackshaw, T. Puthussery, J. R. Sanes, K. Shekhar, The extreme diversity of retinal amacrine cells has deep evolutionary roots. Sci. Adv. 12, eaeg3223 (2026).

8. M. A. Tosches, T. M. Yamawaki, R. K. Naumann, A. A. Jacobi, G. Tushev, G. Laurent, Evolution of pallium, hippocampus, and cortical cell types revealed by single-cell transcriptomics in reptiles. Science 360, 881–888 (2018).

9. T. Baden, The vertebrate retina: a window into the evolution of computation in the brain. Curr. Opin. Behav. Sci. 57, 101391 (2024).

10. T. Baden, T. Euler, P. Berens, Understanding the retinal basis of vision across species. Nat. Rev. Neurosci. 21, 5–20 (2020).

11. H. Ding, R. G. Smith, A. Poleg-Polsky, J. S. Diamond, K. L. Briggman, Species-specific wiring for direction selectivity in the mammalian retina. Nature 535, 105–110 (2016).

12. R. H. Masland, The fundamental plan of the retina. Nat. Neurosci. 4, 877–86 (2001).

13. T. Baden, P. Berens, K. Franke, M. Román Rosón, M. Bethge, T. Euler, The functional diversity of retinal ganglion cells in the mouse. Nature 529, 345–50 (2016).

14. T. Baden, T. Schubert, L. L. Chang, T. Wei, M. Zaichuk, B. Wissinger, T. Euler, A tale of two retinal domains: near-optimal sampling of achromatic contrasts in natural scenes through asymmetric photoreceptor distribution. Neuron 80, 1206—1217 (2013).

15. K. Franke, P. Berens, T. Schubert, M. Bethge, T. Euler, T. Baden, Inhibition decorrelates visual feature representations in the inner retina. Nature 542, 439–444 (2017).

16. J. Goetz, Z. F. Jessen, A. Jacobi, A. Mani, S. Cooler, D. Greer, S. Kadri, J. Segal, K. Shekhar, J. R. Sanes, G. W. Schwartz, Unified classification of mouse retinal ganglion cells using function, morphology, and gene expression. Cell Rep. 40, 111040 (2022).

17. W. Huang, Q. Xu, J. Su, L. Tang, Z.-Z. Hao, C. Xu, R. Liu, Y. Shen, X. Sang, N. Xu, X. Tie, Z. Miao, X. Liu, Y. Xu, F. Liu, Y. Liu, S. Liu, Linking transcriptomes with morphological and functional phenotypes in mammalian retinal ganglion cells. Cell Rep. 40, 111322 (2022).

18. S. Ströh, S. Ebert, J. Fadjukov, J. Lause, J. Oesterle, K. Franke, Z. Huang, R. Lu, A. Matsliah, D. Berson, V. Sherathiya, D. Gonschorek, T. Schubert, C. David, M. Sorek, A. Sterling, N. Serafetinidis, J. Singer, Y. Tsukamoto, H. Maeyama, N. Omi, G. Schwartz, P. Berens, H. S. Seung, T. Euler, Eyewire II Consortium, Eyewire II - A connectomic resource for resolving cell types and circuits of the mouse retina. bioRxiv: The Preprint Server for Biology 2026.05.28.727403 [Preprint] (2026). 10.64898/2026.05.28.727403.

19. G. Kafetzis, M. Bok, T. Baden, D.-E. Nilsson, Evolution of the vertebrate retina by repurposing of a composite ancestral median eye. Curr. Biol. 36, R153–R170 (2026).

20. D. Tommasini, T. Yoshimatsu, T. Puthussery, T. Baden, K. Shekhar, Comparative transcriptomic insights into the evolution of vertebrate photoreceptor types. Curr. Biol. 35, 2228–2239.e4 (2025).

21. T. Baden, J. M. Angueyra, J. M. Bosten, S. P. Collin, B. R. Conway, F. Cortesi, K. Dedek, T. Euler, I. N. Flamarique, A. Franklin, S. Haverkam-p, A. Kelber, S. C. F. Neuhauss, W. Li, R. J. Lucas, D. C. Osorio, K. Shekhar, D. Tommasini, T. Yoshimatsu, J. C. Corbo, A standardized nomenclature for the rods and cones of the vertebrate retina. PLOS Biol. 23, e3003157 (2025).

22. E. N. Pugh, T. D. Lamb, ‘‘Phototransduction in Vertebrate Rods and Cones: Molecular Mechanisms of Amplification, Recovery and Light Adaptation’’ in Handbook of Biological Physics (2000), pp. 183–255.

23. T. D. Lamb, S. P. Collin, E. N. Pugh, Jr, Evolution of the vertebrate eye: Opsins, photoreceptors, retina and eye cup. Nat. Rev. Neurosci. 8, 960–976 (2007).

24. T. D. Lamb, Evolution of phototransduction, vertebrate photoreceptors and retina. Prog Retin Eye Res 36, 52–119 (2013).

25. I. Shainer, M. Michel, G. D. Marquart, A. A. Bhandiwad, N. Zmora, Z. Ben-Moshe Livne, Y. Zohar, A. Hazak, Y. Mazon, D. Förster, L. Hollander-Cohen, R. D. Cone, H. A. Burgess, Y. Gothilf, Agouti-Related Protein 2 Is a New Player in the Teleost Stress Response System. Curr. Biol. CB 29, 2009–2019.e7 (2019).

26. A. E. Allen, J. Hahn, R. Richardson, A. Pantiru, J. Mouland, A. Babu, B. Baño-Otalora, A. Monavarfeshani, W. Yan, C. Williams, J. Wynne, J. Rodgers, N. Milosavljevic, P. Orlowska-Feuer, R. Storchi, J. R. Sanes, K. Shekhar, R. J. Lucas, Altered proportions of retinal cell types and distinct visual codes in rodents occupying divergent ecological niches. Curr. Biol. 35, 1446–1458.e5 (2025).

27. G. L. Walls, The Vertebrate Eye and Its Adaptive Radiation (Cranbrook Institute of Science, Bloom-field Hills, Michigan, USA, 1942).

28. X. Wang, L. Steel, C. Fornetto, D. Gonschorek, M. Seifert, T. Schubert, S. C. Neuhauss, T. Euler, T. Baden, On--Off coding is latent in vertebrate visual circuits. bioRxiv [Preprint] (2026). 10.64898/2026.05.01.722149.

29. Y. Hara, K. Yamaguchi, K. Onimaru, M. Kadota, M. Koyanagi, S. D. Keeley, K. Tatsumi, K. Tanaka, F. Motone, Y. Kageyama, R. Nozu, N. Adachi, O. Nishimura, R. Nakagawa, C. Tanegashima, I. Kiyatake, R. Matsumoto, K. Murakumo, K. Nishida, A. Terakita, S. Kuratani, K. Sato, S. Hyodo, S. Kuraku, Shark genomes provide insights into elasmobranch evolution and the origin of vertebrates. Nat. Ecol. Evol. 2, 1761–1771 (2018).

30. B. Venkatesh, A. P. Lee, V. Ravi, A. K. Maurya, M. M. Lian, J. B. Swann, Y. Ohta, M. F. Flajnik, Y. Sutoh, M. Kasahara, S. Hoon, V. Gangu, S. W. Roy, M. Irimia, V. Korzh, I. Kondrychyn, Z. W. Lim, B.-H. Tay, S. Tohari, K. W. Kong, S. Ho, B. Lorente-Galdos, J. Quilez, T. Marques-Bonet, B. J. Raney, P. W. Ingham, A. Tay, L. W. Hillier, P. Minx, T. Boehm, R. K. Wilson, S. Brenner, W. C. Warren, Elephant shark genome provides unique insights into gnathostome evolution. Nature 505, 174–179 (2014).

31. K. Papadopoulo, D. Villegas-Ríos, G. Mucientes, A. Hillinger, A. Alonso-Fernández, Drivers of behaviour and spatial ecology of the small spotted catshark (Scyliorhinus canicula). Aquat. Conserv. Mar. Freshw. Ecosyst. 33, 443–457 (2023).

32. D. W. Sims, E. J. Southall, V. J. Wearmouth, N. Hutchinson, G. C. Budd, D. Morritt, refuging behaviour in the nursehound scyliorhinus stellaris (chondrichthyes: elasmobranchii): preliminary evidence from acoustic telemetry. J. Mar. Biol. Assoc. U. K. 85, 1137–1140 (2005).

33. S. P. Collin, Scene through the eyes of an apex predator: a comparative analysis of the shark visual system. Clin. Exp. Optom. 101, 624–640 (2018).

34. T. J. Lisney, S. M. Theiss, S. P. Collin, N. S. Hart, Vision in elasmobranchs and their relatives: 21st century advances. J. Fish Biol. 80, 2024–2054 (2012).

35. Y. Robbers, E. A. S. Koster, D. I. Krijbolder, A. Ruijs, S. van Berloo, J. H. Meijer, Temporal behaviour profiles of Mus musculus in nature are affected by population activity. Physiol. Behav. 139, 351–360 (2015).

36. N. S. Hart, Vision in sharks and rays: Opsin diversity and colour vision. Semin. Cell Dev. Biol. 106, 12–19 (2020).

37. T. Baden, Ancestral photoreceptor diversity as the basis of visual behaviour. Nat. Ecol. Evol. 8, 374–386 (2024).

38. A. Bozzano, S. P. Collin, Retinal ganglion cell topography in elasmobranchs. Brain. Behav. Evol. 55, 191–208 (2000).

39. C.-J. Jeon, E. Strettoi, R. H. Masland, The Major Cell Populations of the Mouse Retina. J. Neurosci. 18, 8936–8946 (1998).

40. N. L. Schieber, S. P. Collin, N. S. Hart, Comparative retinal anatomy in four species of elasmobranch. J. Morphol. 273, 423–440 (2012).

41. S. Ferreiro-Galve, I. Rodríguez-Moldes, E. Candal, Calretinin immunoreactivity in the developing retina of sharks: Comparison with cell proliferation and GABAergic system markers. Exp. Eye Res. 91, 378–386 (2010).

42. M. Greschner, G. D. Field, P. H. Li, M. L. Schiff, J. L. Gauthier, D. Ahn, A. Sher, A. M. Litke, E. J. Chichilnisky, A polyaxonal amacrine cell population in the primate retina. J. Neurosci. Off. J. Soc. Neurosci. 34, 3597–3606 (2014).

43. C. T. Block, M. T. Ahlers, C. Puller, M. Manackin, D. R. Pradhan, M. Greschner, Saltatory axonal conduction in the avian retina. J. Physiol. 603, 6533–6547 (2025).

44. M. Seifert, P. A. Roberts, G. Kafetzis, D. Osorio, T. Baden, Birds multiplex spectral and temporal visual information via retinal On- and Off-channels. Nat. Commun. 14, 5308 (2023).

45. A. Bozzano, R. Murgia, S. Vallerga, J. Hirano, S. Archer, The photoreceptor system in the retinae of two dogfishes, Scyliorhinus canicula and Galeus melastomus: possible relationship with depth distribution and predatory lifestyle. J. Fish Biol. 59, 1258–1278 (2001).

46. N. Vidal-Vázquez, I. Hernández-Núñez, P. Carballo-Pacoret, S. Salisbury, P. R. Villamayor, F. Hervas-Sotomayor, X. Yuan, F. Lamanna, C. Schneider, J. Schmidt, S. Mazan, H. Kaessmann, F. Adrio, D. Robledo, A. Barreiro-Iglesias, E. Candal, A single-nucleus RNA sequencing atlas of the postnatal retina of the shark Scyliorhinus canicula. Sci. Data 12, 228 (2025).

47. S. A. Baccus, Timing and computation in inner retinal circuitry. Annu. Rev. Physiol. 69, 271–90 (2007).

48. T. Baden, F. Esposti, A. Nikolaev, L. Lagnado, Spikes in Retinal Bipolar Cells Phase-Lock to Visual Stimuli with Millisecond Precision. Curr. Biol. 21, 1859–1869 (2011).

49. T. Gollisch, M. Meister, Rapid neural coding in the retina with relative spike latencies. Science 319, 1108–1111 (2008).

50. T. Herzog, T. Yoshimatsu, J. Moya-Diaz, B. James, L. Lagnado, T. Baden, A heterogeneous population code at the first synapse of vision. Nat. Commun. 17, 2174 (2026).

51. G. D. Field, J. L. Gauthier, A. Sher, M. Greschner, T. A. Machado, L. H. Jepson, J. Shlens, D. E. Gunning, K. Mathieson, W. Dabrowski, L. Paninski, A. M. Litke, E. J. Chichilnisky, Functional connectivity in the retina at the resolution of photoreceptors. Nature 467, 673–7 (2010).

52. S. Roy, N. Y. Jun, E. L. Davis, J. Pearson, G. D. Field, Inter-mosaic coordination of retinal receptive fields. Nature 592, 409–413 (2021).

53. N. Y. Jun, G. Field, J. Pearson, ‘‘Efficient coding, channel capacity, and the emergence of retinal mosaics’’ in Advances in Neural Information Processing Systems (Curran Associates, Inc., 2022)vol. 35, pp. 32311–32324.

54. H. B. Barlow, ‘‘Possible principles underlying the transformation of sensory messages’’ in Sensory Communication (1961), pp. 217–234.

55. E. P. Simoncelli, B. A. Olshausen, Natural image statistics and neural representation. Annu Rev Neurosci 24, 1193–1216 (2001).

56. J. Gjorgjieva, H. Sompolinsky, M. Meister, Bene-fits of pathway splitting in sensory coding. J. Neurosci. Off. J. Soc. Neurosci. 34, 12127–12144 (2014).

57. K. Muguruma, W. K. Stell, N. Yamamoto, A morphological classification of retinal ganglion cells in the Japanese catshark Scyliorhinus torazame. Brain. Behav. Evol. 83, 199–215 (2014).

58. W. K. Stell, P. Witkovsky, Retinal structure in the smooth dogfish, Mustelus canis: general description and light microscopy of giant ganglion cells. J. Comp. Neurol. 148, 1–31 (1973).

59. J. B. Demb, J. H. Singer, Functional Circuitry of the Retina. Annu. Rev. Vis. Sci. 1, 263–289 (2015).

60. J. S. Diamond, Inhibitory Interneurons in the Retina: Types, Circuitry, and Function. Annu. Rev. Vis. Sci. 3, 1–24 (2017).

61. K. Franke, T. Baden, General features of inhibition in the inner retina. J. Physiol. 595, 5507–5515 (2017).

62. X. Wang, P. A. Roberts, T. Yoshimatsu, L. Lagnado, T. Baden, Amacrine cells differentially balance zebrafish color circuits in the central and peripheral retina. Cell Rep. 42, 112055 (2023).

63. T. Gollisch, M. Meister, Eye smarter than scientists believed: Neural computations in circuits of the retina. Neuron 65, 150–164 (2010).

64. H. B. Barlow, W. R. Levick, The mechanism of directionally selective units in rabbit’s retina. J. Physiol. 178, 477–504 (1965).

65. D. I. Vaney, B. Sivyer, W. R. Taylor, Direction selectivity in the retina: symmetry and asymmetry in structure and function. Nat. Rev. Neurosci. 13, 194–208 (2012).

66. K. L. Briggman, M. Helmstaedter, W. Denk, Wiring specificity in the direction-selectivity circuit of the retina. Nature 471, 183–8 (2011).

67. S. I. Fried, T. A. Münch, F. S. Werblin, Mechanisms and circuitry underlying directional selectivity in the retina. Nature 420, 411–414 (2002).

68. C. W. Oyster, H. B. Barlow, Direction-selective units in rabbit retina: distribution of preferred directions. Science 155, 841–842 (1967).

69. K. Yonehara, H. Ishikane, H. Sakuta, T. Shintani, K. Nakamura-Yonehara, N. L. Kamiji, S. Usui, M. Noda, Identification of Retinal Ganglion Cells and Their Projections Involved in Central Transmission of Information about Upward and Downward Image Motion. PLoS ONE 4, e4320 (2009).

70. T. Euler, S. Haverkamp, T. Schubert, T. Baden, Retinal Bipolar Cells: Elementary Building Blocks of Vision. Nat. Rev. Neurosci. 15, 507–519 (2014).

71. S. H. DeVries, Bipolar cells use kainate and AMPA receptors to filter visual information into separate channels. Neuron 28, 847–56 (2000).

72. S. H. DeVries, E. A. Schwartz, Kainate receptors mediate synaptic transmission between cones and ‘‘Off’’ bipolar cells in a mammalian retina. Nature 397, 157–160 (1999).

73. M. Masu, H. Iwakabe, Y. Tagawa, T. Miyoshi, M. Yamashita, Y. Fukuda, H. Sasaki, K. Hiroi, Y. Nakamura, R. Shigemoto, Specific deficit of the ON response in visual transmission by targeted disruption of the mGluR6 gene. Cell 80, 757–765 (1995).

74. Y. Nakajima, H. Iwakabe, C. Akazawa, H. Nawa, R. Shigemoto, N. Mizuno, S. Nakanishi, Molecular characterization of a novel retinal metabotropic glutamate receptor mGluR6 with a high agonist selectivity for L-2-amino-4-phosphonobutyrate. J Bio Chem 268, 11868–11873 (1993).

75. M. M. Slaughter, R. F. Miller, 2-amino-4-phosphonobutyric acid: a new pharmacological tool for retina research. Science 211, 182–185 (1981).

76. S. C. Massey, D. A. Redburn, M. L. J. Crawford, The effects of 2-amino-4-phosphonobutyric acid (APB) on the ERG and ganglion cell discharge of rabbit retina. Vis.Res. 23, 1607–1613 (1983).

77. E. Soucy, Y. Wang, S. Nirenberg, J. Nathans, M. Meister, A novel signaling pathway from rod photoreceptors to ganglion cells in mammalian retina. Neuron 21, 481–493 (1998).

78. S. A. Bloomfield, R. F. Dacheux, Rod vision: Pathways and processing in the mammalian retina. Prog. Retin. Eye Res. 20, 351–384 (2001).

79. B. Völgyi, M. R. Deans, D. L. Paul, S. A. Bloom-field, Convergence and Segregation of the Multiple Rod Pathways in Mammalian Retina. J. Neurosci. 24, 11182–11192 (2004).

80. A. J. Tarashansky, J. M. Musser, M. Khariton, P. Li, D. Arendt, S. R. Quake, B. Wang, Mapping singlecell atlases throughout Metazoa unravels cell type evolution. eLife 10, e66747 (2021).

81. K. Shekhar, S. W. Lapan, I. E. Whitney, N. M. Tran, E. Z. Macosko, M. Kowalczyk, X. Adiconis, J. Z. Levin, J. Nemesh, M. Goldman, S. A. McCarroll, C. L. Cepko, A. Regev, J. R. Sanes, Comprehensive Classification of Retinal Bipolar Neurons by Single-Cell Transcriptomics. Cell 166, 1308–1323.e30 (2016).

82. J. Wang, L. Zhang, M. Cavallini, A. Pahlevan, J. Sun, A. Morshedian, G. L. Fain, A. P. Sampath, Y.-R. Peng, Molecular characterization of the sea lamprey retina illuminates the evolutionary origin of retinal cell types. Nat. Commun. 15, 10761 (2024).

83. M. Garbelli, S. Niklaus, S. C. F. Neuhauss, Characterization of postsynaptic glutamate transporter functionality in the zebrafish retinal first synapse across different wavelengths. eLife 13, RP102346 (2025).

84. S. Niklaus, S. M. K. Glasauer, P. Kovermann, K. F. Farshori, L. Cadetti, S. Früh, N. N. Rieser, M. Gesemann, J. Zang, C. Fahlke, S. C. F. Neuhauss, Glutamate transporters are involved in direct inhibitory synaptic transmission in the vertebrate retina. Open Biol. 14, 240140 (2024).

85. J. P. Pin, R. Duvoisin, The metabotropic glutamate receptors: structure and functions. Neuropharmacology 34, 1–26 (1995).

86. Y. Tsukamoto, N. Omi, ON Bipolar Cells in Macaque Retina: Type-Specific Synaptic Connectivity with Special Reference to OFF Counterparts. Front. Neuroanat. 10, 104 (2016).

87. Y. Tsukamoto, N. Omi, OFF bipolar cells in macaque retina: Type-specific connectivity in the outer and inner synaptic layers. Front. Neuroanat. 9, 122 (2015).

88. C. Behrens, T. Schubert, S. Haverkamp, T. Euler, P. Berens, Connectivity map of bipolar cells and photoreceptors in the mouse retina. eLife 5, e20041 (2016).

89. N. Jin, L.-M. Tian, I. Fahrenfort, Z. Zhang, F. Postma, D. L. Paul, S. C. Massey, C. P. Ribelayga, Genetic elimination of rod/cone coupling reveals the contribution of the secondary rod pathway to the retinal output. Sci. Adv. 8, eabm4491 (2022).

90. R. Frederiksen, G. L. Fain, A. P. Sampath, A hyperpolarizing rod bipolar cell in the sea lamprey, Petromyzon marinus. J. Exp. Biol. 225, jeb243949 (2022).

91. R. E. Warrington, W. I. L. Davies, J. M. Hemmi, N. S. Hart, I. C. Potter, S. P. Collin, D. M. Hunt, Visual opsin expression and morphological characterization of retinal photoreceptors in the pouched lamprey (Geotria australis, Gray). J. Comp. Neurol. 529, 2265–2282 (2021).

92. A. Günther, S. Haverkamp, S. Irsen, P. V. Watkins, K. Dedek, H. Mouritsen, K. L. Briggman, Species-specific circuitry of double cone photoreceptors in two avian retinas. Commun. Biol. 7, 992 (2024).

93. Y. N. Li, T. Tsujimura, S. Kawamura, J. E. Dowling, Bipolar cell-photoreceptor connectivity in the zebrafish (Danio rerio) retina. J. Comp. Neurol. 520, 3786–3802 (2012).

94. S. M. Wu, F. Gao, B. R. Maple, Functional Architecture of Synapses in the Inner Retina: Segregation of Visual Signals by Stratification of Bipolar Cell Axon Terminals. J. Neurosci. 20, 4462–4470 (2000).

95. A. M. Hellevik, P. Mardoum, J. Hahn, Y. Kölsch, F. D. D’Orazi, S. C. Suzuki, L. Godinho, O. Lawrence, F. Rieke, K. Shekhar, J. R. Sanes, H. Baier, T. Baden, R. O. Wong, T. Yoshimatsu, Ancient origin of the rod bipolar cell pathway in the vertebrate retina. Nat. Ecol. Evol. 8, 1165–1179 (2024).

96. D. M. Sherry, S. Yazulla, Goldfish bipolar cells and axon terminal patterns: a Golgi study. J. Comp. Neurol. 329, 188–200 (1993).

97. B. Müller, E. Butz, L. Peichl, S. Haverkamp, The Rod Pathway of the Microbat Retina Has Bistratified Rod Bipolar Cells and Tristratified AII Amacrine Cells. J. Neurosci. 33, 1014–1023 (2013).

98. U. Grünert, P. R. Martin, Rod bipolar cells in the macaque monkey retina: immunoreactivity and connectivity. J. Neurosci. Off. J. Soc. Neurosci. 11, 2742–2758 (1991).

99. S. A. Budoff, A. Poleg-Polsky, A complete spatial map of mouse retinal ganglion cells reveals density and gene expression specializations. Proc. Natl. Acad. Sci. 122, e2515449122 (2025).

100. K. Nimkar, N. Y. Tsai, M. Zhao, Y. Yi, M. R. Lum, T. R. Garrett, Y. Wang, K. Toma, F. Caval-Holme, N. Reddy, A. T. Ehrlich, A. R. Kriegstein, M. T. H. Do, Y. Hu, B. Sivyer, K. Shekhar, X. Duan, Molecular and spatial analysis of ganglion cells on retinal flatmounts identifies perivascular neurons resilient to glaucoma. Neuron 113, 3390–3407.e8 (2025).

101. J. A. Bae, S. Mu, J. S. Kim, N. L. Turner, I. Tartavull, N. Kemnitz, C. S. Jordan, A. D. Norton, W. M. Silversmith, R. Prentki, M. Sorek, C. David, D. L. Jones, D. Bland, A. L. R. Sterling, J. Park, K. L. Briggman, H. S. Seung, Eyewirers, Digital Museum of Retinal Ganglion Cells with Dense Anatomy and Physiology. Cell 173, 1293–1306.e19 (2018).

102. U. Greferath, U. Grünert, H. Wässle, Rod bipolar cells in the mammalian retina show protein kinase C-like immunoreactivity. J. Comp. Neurol. 301, 433–442 (1990).

103. X. Duan, A. Krishnaswamy, I. De la Huerta, J. R. Sanes, Type II cadherins guide assembly of a direction-selective retinal circuit. Cell 158, 793–807 (2014).

104. O. N. Dumitrescu, F. G. Pucci, K. Y. Wong, D. M. Berson, Ectopic Retinal ON Bipolar Cell Synapses in the OFF Inner Plexiform Layer: Contacts with Dopaminergic Amacrine Cells and Melanopsin Ganglion Cells. J. Comp. Neurol. 517, 226–244 (2009).

105. Y. Tsukamoto, K. Morigiwa, M. Ueda, P. Sterling, Microcircuits for Night Vision in Mouse Retina. J. Neurosci. 21, 8616–8623 (2001).

106. W. N. Grimes, J. Zhang, C. W. Graydon, B. Kachar, J. S. Diamond, Retinal parallel processors: more than 100 independent microcircuits operate within a single interneuron. Neuron 65, 873–85 (2010).

107. Y. Tsukamoto, N. Omi, Classification of Mouse Retinal Bipolar Cells: Type-Specific Connectivity with Special Reference to Rod-Driven AII Amacrine Pathways. Front. Neuroanat. 11, 92 (2017).

108. M. R. Deans, B. Volgyi, D. A. Goodenough, S. A. Bloomfield, D. L. Paul, Connexin36 is essential for transmission of rod-mediated visual signals in the mammalian retina. Neuron 36, 703–712 (2002).

109. A. Feigenspan, B. Teubner, K. Willecke, R. Weiler, Expression of neuronal connexin36 in AII amacrine cells of the mammalian retina. J. Neurosci. Off. J. Soc. Neurosci. 21, 230–239 (2001).

110. A. E. Chávez, J. H. Singer, J. S. Diamond, Fast neurotransmitter release triggered by Ca influx through AMPA-type glutamate receptors. Nature 443, 705–8 (2006).

111. R. Nelson, H. Kolb, A17: a broad-field amacrine cell in the rod system of the cat retina. J. Neurophysiol. 54, 592–614 (1985).

112. E. Van Haesendonck, R. E. Marc, L. Missotten, New aspects of dopaminergic interplexiform cell organization in the goldfish retina. J. Comp. Neurol. 333, 503–518 (1993).

113. T. Nagatsu, M. Levitt, S. Udenfriend, TYRO-SINE HYDROXYLASE. THE INITIAL STEP IN NOREPINEPHRINE BIOSYNTHESIS. J. Biol. Chem. 239, 2910–2917 (1964).

114. M. Zhou, J. Bear, P. A. Roberts, F. K. Janiak, J. Semmelhack, T. Yoshimatsu, T. Baden, Zebrafish Retinal Ganglion Cells Asymmetrically Encode Spectral and Temporal Information across Visual Space. Curr. Biol. 30, 2927–2942.e7 (2020).

115. A. Sakurai, J. M. Newcomb, J. L. Lillvis, P. S. Katz, Different roles for homologous interneurons in species exhibiting similar rhythmic behaviors. Curr. Biol. CB 21, 1036–1043 (2011).

116. A. Sakurai, P. S. Katz, Artificial Synaptic Rewiring Demonstrates that Distinct Neural Circuit Configurations Underlie Homologous Behaviors. Curr. Biol. CB 27, 1721–1734.e3 (2017).

117. N. K. Kühn, T. Gollisch, Joint Encoding of Object Motion and Motion Direction in the Salamander Retina. J. Neurosci. Off. J. Soc. Neurosci. 36, 12203–12216 (2016).

118. D. Arendt, J. M. Musser, C. V. H. Baker, A. Bergman, C. Cepko, D. H. Erwin, M. Pavlicev, G. Schlosser, S. Widder, M. D. Laubichler, G. P. Wagner, The origin and evolution of cell types. Nat. Rev. Genet. 17, 744–757 (2016).

119. O. Hobert, Homeobox genes and the specification of neuronal identity. Nat. Rev. Neurosci. 22, 627–636 (2021).

120. I. A. Toker, L. Ripoll-Sánchez, L. T. Geiger, A. Sussfeld, K. S. Saini, I. Beets, P. E. Vértes, W. R. Schafer, E. Ben-David, O. Hobert, Divergence in neuronal signaling pathways despite conserved neuronal identity among Caenorhabditis species. Curr. Biol. CB 35, 2927–2945.e7 (2025).

121. M. Yamagata, J. R. Sanes, Dscam and Sidekick proteins direct lamina-specific synaptic connections in vertebrate retina. Nature 451, 465–469 (2008).

122. R. L. Matsuoka, O. Chivatakarn, T. C. Badea, I. S. Samuels, H. Cahill, K. Katayama, S. Kumer, F. Suto, A. Chédotal, N. S. Peachey, J. Nathans, Y. Yoshida, R. J. Giger, A. L. Kolodkin, Class5 transmembrane semaphorins control selective mammalian retinal lamination and function. Neuron 71, 460–473 (2011).

123. T. A. Ray, S. Roy, C. Kozlowski, J. Wang, J. Cafaro, S. W. Hulbert, C. V. Wright, G. D. Field, J. N. Kay, Formation of retinal direction-selective circuitry initiated by starburst amacrine cell homotypic contact. eLife 7, e34241 (2018).

124. A. Günther, V. Balaji, B. Leberecht, J. J. Forst, A. Y. Rotov, T. Woldt, D. Abdulazhanova, H. Mouritsen, K. Dedek, Morphology and connectivity of retinal horizontal cells in two avian species. Front. Cell. Neurosci. 19, 1558605 (2025).

125. A. Günther, K. Dedek, S. Haverkamp, S. Irsen, K. L. Briggman, H. Mouritsen, Double cones and the diverse connectivity of photoreceptors and bipolar cells in an avian retina. J. Neurosci. 41, 5015–5028 (2021).

126. M. Yamagata, W. Yan, J. R. Sanes, A cell atlas of the chick retina based on single-cell transcriptomics. eLife 10, e63907 (2021).

127. E. Hauzman, J. H. Tashiro, D. J. Gower, D. F. Ventura, P. Němec, K. F. Grego, N. R. Casewell, S. Haverkamp, Canonical PKCα-immunoreactive rod bipolar cells are present in nocturnal snakes but not in diurnal snakes. Sci. Rep. 16, 17176 (2026).

128. P. Buzás, S. Jeges, R. Gábriel, The number and distribution of bipolar to ganglion cell synapses in the inner plexiform layer of the anuran retina. Vis. Neurosci. 13, 1099–1107 (1996).

129. J. E. Dowling, Synaptic organization of the frog retina: an electron microscopic analysis comparing the retinas of frogs and primates. Proc. R. Soc. Lond. B Biol. Sci. 170, 205–228 (1968).

130. J. F. D. Hagen, N. S. Roberts, R. J. Johnston, The evolutionary history and spectral tuning of vertebrate visual opsins. Dev. Biol. 493, 40–66 (2023).

131. H. Mayeur, J. Leyhr, J. Mulley, N. Leurs, L. Michel, K. Sharma, R. Lagadec, J.-M. Aury, O. G. Osborne, P. Mulhair, J. Poulain, S. Mangenot, D. Mead, M. Smith, C. Corton, K. Oliver, J. Skelton, E. Betteridge, J. Dolucan, O. Dudchenko, A. D. Omer, D. Weisz, E. L. Aiden, S. A. Mc-Carthy, Y. Sims, J. Torrance, A. Tracey, K. Howe, T. Baril, A. Hayward, C. Martinand-Mari, S. Sanchez, T. Haitina, K. Martin, S. I. Korsching, S. Mazan, M. Debiais-Thibaud, The Sensory Shark: High-quality Morphological, Genomic and Transcriptomic Data for the Small-spotted Catshark Scyliorhinus Canicula Reveal the Molecular Bases of Sensory Organ Evolution in Jawed Vertebrates. Mol. Biol. Evol. 41, msae246 (2024).

132. R. Farajian, F. Pan, A. Akopian, B. Völgyi, S. A. Bloomfield, Masked excitatory crosstalk between the ON and OFF visual pathways in the mammalian retina. J. Physiol. 589, 4473—4489 (2011).

133. R. C. Rentería, N. Tian, J. Cang, S. Nakanishi, M. P. Stryker, D. R. Copenhagen, Intrinsic ON responses of the retinal OFF pathway are suppressed by the ON pathway. J. Neurosci. Off. J. Soc. Neurosci. 26, 11857–11869 (2006).

134. S. Roy, X. Yao, J. Rathinavelu, G. D. Field, GABAergic Inhibition Controls Receptive Field Size, Sensitivity, and Contrast Preference of Direction Selective Retinal Ganglion Cells Near the Threshold of Vision. J. Neurosci. Off. J. Soc. Neurosci. 44, e1979232023 (2024).

135. Y. Ding, Evolution of neural circuits in the origin of behavioral novelty. Curr. Opin. Behav. Sci. 63, 101520 (2025).

136. Y. Ding, J. L. Lillvis, J. Cande, G. J. Berman, B. J. Arthur, X. Long, M. Xu, B. J. Dickson, D. L. Stern, Neural Evolution of Context-Dependent Fly Song. Curr. Biol. CB 29, 1089–1099.e7 (2019).

137. P. S. Katz, Neural mechanisms underlying the evolvability of behaviour. Philos. Trans. R. Soc. Lond. B. Biol. Sci. 366, 2086–2099 (2011).

138. P. S. Katz, R. M. Harris-Warrick, The evolution of neuronal circuits underlying species-specific behavior. Curr. Opin. Neurobiol. 9, 628—633 (1999).

139. M. Li, D. S. Chen, I. P. Junker, F. I. Szorenyi, G. H. Chen, A. J. Berger, A. A. Comeault, D. R. Matute, Y. Ding, Ancestral neural circuits potentiate the origin of a female sexual behavior in Drosophila. Nat. Commun. 15, 9210 (2024).

140. P. J. Bonezzi, R. Frederiksen, A. N. Tran, K. Kim, G. L. Fain, A. P. Sampath, Photoreceptor degeneration induces homeostatic rewiring of rod bipolar cells. Curr. Biol. 35, 3263–3268.e2 (2025).

141. B. W. Jones, R. L. Pfeiffer, W. D. Ferrell, C. B. Watt, M. Marmor, R. E. Marc, Retinal remodeling in human retinitis pigmentosa. Exp. Eye Res. 150, 149–165 (2016).

142. D. M. Schneeweis, J. L. Schnapf, Photovoltage of rods and cones in the macaque retina. Science 268, 1053–1056 (1995).

143. T. Yoshimatsu, P. Bartel, C. Schröder, F. K. Janiak, F. St-Pierre, P. Berens, T. Baden, Ancestral circuits for vertebrate color vision emerge at the first retinal synapse. Sci. Adv. 7, eabj6815 (2021).

144. K. Doran, M. Seifert, C. A. M. Yovanovich, T. Baden, ‘‘Spike distance function as a learning objective for spike prediction’’ in Proceedings of the 41st International Conference on Machine Learning (JMLR.org, Vienna, Austria, 2024)vol. 235 of ICML’24, pp. 11474–11500.

145. G. Hilgen, M. Sorbaro, S. Pirmoradian, J.-O. Muthmann, I. E. Kepiro, S. Ullo, C. J. Ramirez, A. Puente Encinas, A. Maccione, L. Berdondini, V. Murino, D. Sona, F. Cella Zanacchi, E. Sernagor, M. H. Hennig, Unsupervised Spike Sorting for Large-Scale, High-Density Multielectrode Arrays. Cell Rep. 18, 2521–2532 (2017).

146. P. Yger, G. L. Spampinato, E. Esposito, B. Lefebvre, S. Deny, C. Gardella, M. Stimberg, F. Jetter, G. Zeck, S. Picaud, J. Duebel, O. Marre, A spike sorting toolbox for up to thousands of electrodes validated with ground truth recordings in vitro and in vivo. eLife 7, e34518 (2018).

147. V. I. Govardovskii, N. Fyhrquist, T. Reuter, D. G. Kuzmin, K. Donner, In search of the visual pigment template. Vis. Neurosci. 17, 509–528 (2000).

148. circstat/pycircstat, circstat (2025); https://github.com/circstat/pycircstat.

149. R. Edgar, M. Domrachev, A. E. Lash, Gene Expression Omnibus: NCBI gene expression and hybridization array data repository. Nucleic Acids Res. 30, 207–210 (2002).

150. T. Stuart, A. Butler, P. Hoffman, C. Hafemeister, E. Papalexi, W. M. Mauck, Y. Hao, M. Stoeckius, P. Smibert, R. Satija, Comprehensive Integration of Single-Cell Data. Cell 177, 1888–1902.e21 (2019).

151. M. Rosvall, C. T. Bergstrom, Maps of random walks on complex networks reveal community structure. Proc. Natl. Acad. Sci. 105, 1118–1123 (2008).

152. I. Korsunsky, N. Millard, J. Fan, K. Slowikowski, F. Zhang, K. Wei, Y. Baglaenko, M. Brenner, P. Loh, S. Raychaudhuri, Fast, sensitive and accurate integration of single-cell data with Harmony. Nat. Methods 16, 1289–1296 (2019).

153. igraph --Network analysis software, igraph -- the network analysis package. https://igraph.org/.

154. R. Suzuki, H. Shimodaira, Pvclust: an R package for assessing the uncertainty in hierarchical clustering. Bioinformatics 22, 1540–1542 (2006).

155. N. M. Tran, K. Shekhar, I. E. Whitney, A. Jacobi, I. Benhar, G. Hong, W. Yan, X. Adiconis, M. E. Arnold, J. M. Lee, J. Z. Levin, D. Lin, C. Wang, C. M. Lieber, A. Regev, Z. He, J. R. Sanes, Single-Cell Profiles of Retinal Ganglion Cells Differing in Resilience to Injury Reveal Neuroprotective Genes. Neuron 104, 1039–1055.e12 (2019).

156. W. Yan, M. A. Laboulaye, N. M. Tran, I. E. Whitney, I. Benhar, J. R. Sanes, Mouse Retinal Cell Atlas: Molecular Identification of over Sixty A-macrine Cell Types. J. Neurosci. 40, 5177–5195 (2020).

157. I. Virshup, S. Rybakov, F. J. Theis, P. Angerer, F. A. Wolf, anndata: Access and store annotated data matrices. J. Open Source Softw. 9, 4371 (2024).

158. M. Ashburner, C. A. Ball, J. A. Blake, D. Botstein, H. Butler, J. M. Cherry, A. P. Davis, K. Dolinski, S. S. Dwight, J. T. Eppig, M. A. Harris, D. P. Hill, L. Issel-Tarver, A. Kasarskis, S. Lewis, J. C. Matese, J. E. Richardson, M. Ringwald, G. M. Rubin, G. Sherlock, Gene Ontology: tool for the unification of biology. Nat. Genet. 25, 25–29 (2000).

159. T. G. O. Consortium, S. A. Aleksander, J. P. Balhoff, S. Carbon, J. M. Cherry, D. Ebert, M. Feuermann, P. Gaudet, N. L. Harris, D. P. Hill, P. Kalita, R. Lee, H. Mi, S. Moxon, C. J. Mungall, A. Muruganujan, T. Mushayahama, P. W. Sternberg, P. D. Thomas, K. Van Auken, E. D. Wong, V. Wood, J. Ramsey, D. A. Siegele, R. L. Chisholm, R. Dodson, P. Fey, M. C. Aspromonte, M. V. Nugnes, X. A. C. Naser, S. C. E. Tosatto, M. Giglio, S. Nadendla, G. Antonazzo, H. Attrill, N. H. Brown, G. dos Santos, S. Marygold, K. Röper, V. Strelets, C. J. Tabone, J. Thurmond, P. Zhou, R. Zaru, R. C. Lovering, C. Logie, D. Chen, A. Naba, K. Christie, L. Corbani, L. Ni, D. Sitnikov, C. Smith, J. Seager, L. Cooper, J. Elser, P. Jaiswal, P. Gupta, S. Naithani, P. Carme, K. Rutherford, J. L. De Pons, M. R. Dwinell, G. T. Hayman, M. L. Kaldunski, A. E. Kwitek, S. J. F. Laulederkind, M. A. Tutaj, M. Vedi, S.-J. Wang, P. D’Eustachio, L. Aimo, K. Axelsen, A. Bridge, N. Hyka-Nouspikel, A. Morgat, G. Goldbold, S. R. Engel, S. R. Miyasato, R. S. Nash, G. Sherlock, S. Weng, E. Bakker, T. Z. Berardini, L. Reiser, A. Auchincloss, G. ArgoudPuy, M.-C. Blatter, E. Boutet, L. Breuza, C. Casals-Casas, E. Coudert, A. Estreicher, M. L. Famiglietti, A. Gos, N. Gruaz-Gumowski, C. Hulo, F. Jungo, P. L. Mercier, D. Lieberherr, P. Masson, I. Pedruzzi, L. Pourcel, S. Poux, C. Rivoire, S. Sundaram, A. Bateman, A. Adesina, E. Bowler-Barnett, D. Carpentier, P. Denny, A. Ignatchenko, R. Ishtiaq, A. Lock, Y. Lussi, M. Magrane, M. J. Martin, S. Orchard, P. Raposo, E. Speretta, N. Tyagi, N. Urakova, K. Warner, C. W.-H. Yu, J. Chan, S. Diamantakis, M. Quinton-Tulloch, D. Raciti, M. Fisher, C. James-Zorn, V. Ponferrada, A. Zorn, D. Howe, S. Ramachandran, L. Ruzicka, M. Westerfield, The Gene Ontology knowledgebase in 2026. Nucleic Acids Res. 54, D1779–D1792 (2026).

160. T. Wu, E. Hu, S. Xu, M. Chen, P. Guo, Z. Dai, T. Feng, L. Zhou, W. Tang, L. Zhan, X. Fu, S. Liu, X. Bo, G. Yu, clusterProfiler 4.0: A universal enrichment tool for interpreting omics data. The Innovation 2 (2021).

