## Supplementary figures and images for "Shark vision reveals how conserved neurons build divergent circuits"

### Supplementary Movie M2

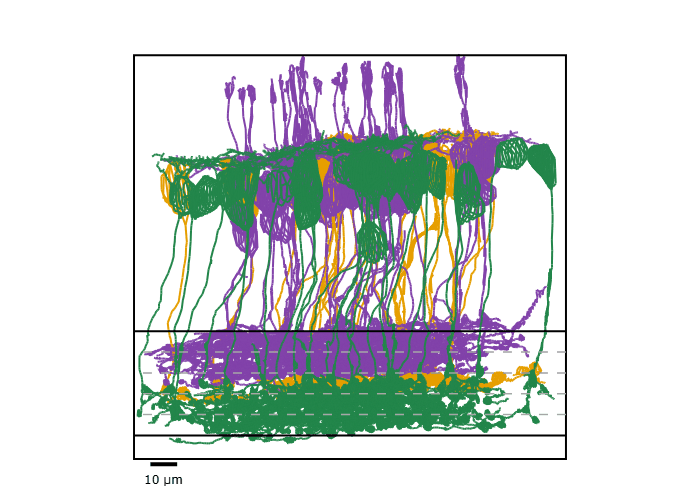

### Supplementary Movie M3

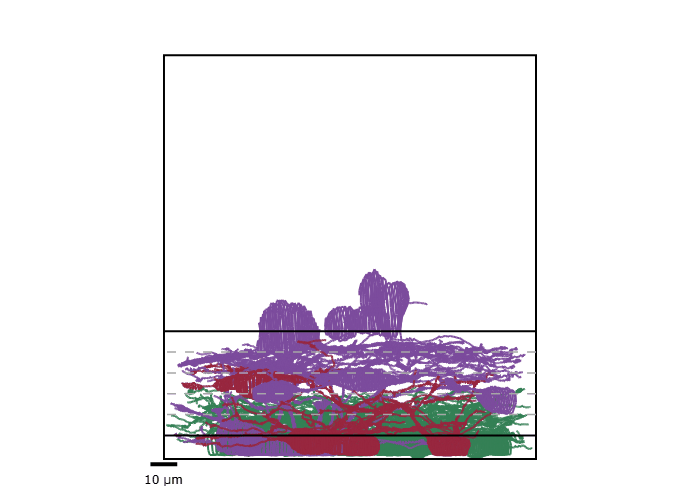

### Supplementary Movie M4

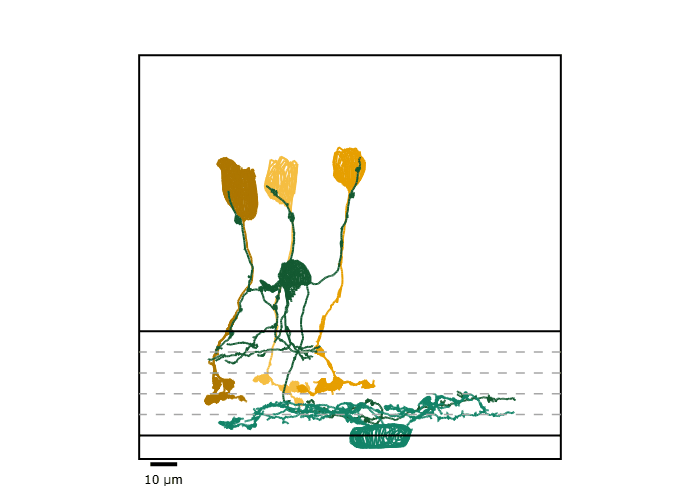
